# Synanthropic Flies as an Underexplored Reservoir of Lytic Bacteriophages Targeting Antibiotic-Resistant Bacteria

**DOI:** 10.64898/2026.12.09.772591

**Authors:** Willames M.B.S. Martins, Claudia Orbegozo Rubio, Aditya Kumar Lankapalli, Kate Cook, Teresa Iannetelli, Shonnette Premchand-Branker, Edward Portal, Giovanna Jordão, Caitlin Farley, Mei Li, Timothy Beard, Yuqing Zhou, Refath Farzana, Kenneth Iregbu, Omonyeme Oboh, Seniyat Larai Afegbua, Aminu Aliyu, Yahaya Mohammed, Jibril Abubakar, Ifeyinwa Nwafia, Nwachukwu Paul, Oyinlola Oduyebo, Kafilat A. Oginni, Abdulrasul Ibrahim, Zainab Tanko, Abdulrazak Muhammad Idris, Nigeria-AVIAR group, Chioma Achi, Timothy Walsh, Kirsty Sands

**Author notes:** The list of all members of the Nigeria-AVIAR group can be found in the Supplementary Information. Corresponding Authors: Willames M. B. S. Martins University of Oxford Biology Department - Oxford (United Kingdom) Kirsty Sands University of Oxford Paediatrics Department - Oxford (United Kingdom).

## Abstract

Hospital-associated flies are recognised carriers of antimicrobial-resistant bacteria, but their associated bacteriophages remain largely unexplored. Here, we reveal extensive bacteriophage diversity associated with 1,819 flies collected in Nigerian hospitals. We recovered 144 phages targeting Gram-negative pathogens, with 138 distinct genomes spanning 13 families, 34 genera and more than 100 putative novel species. Comparative genomics revealed substantial genetic diversity within established viral lineages, while genomic evidence supported a predominantly virulent lifestyle. Phage infectivity was largely structured by bacterial species, yet extended across genetically distinct multidrug-resistant lineages, including internationally disseminated high-risk clones of *Escherichia coli*, *Enterobacter* spp., *Klebsiella pneumoniae* and *Pseudomonas aeruginosa*. Productive infection was confirmed in 80.7% of phage–host combinations selected for quantitative infectivity assessment. Our findings identify hospital-associated flies as an overlooked reservoir of viable and functionally diverse bacteriophages, linking insect-associated viral ecology with the discovery of antibacterial agents targeting clinically important pathogens and expanding opportunities for addressing antimicrobial resistance.

## Background

Bacteriophages are the most abundant biological entities in the biosphere and play a central role in shaping bacterial population structure, diversity and evolution^1^. Through predation, horizontal gene transfer and selection for bacterial resistance, phages influence microbial community composition across environmental, clinical and agricultural settings^2^. Their high abundance and genomic diversity also make them important reservoirs of biological functions and valuable sources of candidates for bacterial control, particularly against clinically relevant and antimicrobial-resistant pathogens ^3^. Despite this importance, phage diversity remains incompletely characterised in many ecological niches, especially those associated with human-built environments and vectors that move between contaminated habitats.

Flies represent an important interface between environmental and clinical microbial communities. Their feeding and breeding behaviour brings them into frequent contact with faecal material, waste, food, animal environments and healthcare-associated surfaces, enabling them to acquire and disseminate a wide range of microorganisms^4^. Numerous studies have demonstrated that flies can harbour clinically important bacteria, including multidrug-resistant Enterobacterales and other opportunistic pathogens, highlighting their potential contribution to the dissemination of antimicrobial resistance across environmental and healthcare settings, particularly in warmer climates and low- and middle-income countries (LMICs), where favourable conditions for fly proliferation and environmental exposure may increase opportunities for bacterial transmission^5–8^. However, considerably less is known about the bacteriophages carried by flies and the extent to which these viruses reflect the bacterial diversity encountered by their hosts.

Understanding fly-associated bacteriophages may provide insight into both phage ecology and the natural regulation of bacterial populations transported by these insects. Comparative genomic analysis can reveal whether phages recovered from flies represent already recognised viral lineages, expand the genomic diversity of established taxa, or contain distinct accessory gene repertoires associated with particular bacterial hosts. Such analyses are increasingly important because phage taxonomy is being reshaped by genome- and proteome-based approaches, while host range and lineage specificity remain highly variable even among closely related phages.

In this study, we characterised a diverse collection of bacteriophages isolated from flies collected in hospital environments in Nigeria and assessed their activity against a broad panel of clinically relevant bacterial isolates. We combined whole-genome sequencing, taxonomic classification, phylogenomic analysis and comparative orthogroup profiling to examine the genomic diversity of the recovered phages. We further evaluated host range across bacterial species and lineages to determine whether phylogenetic relatedness was associated with differences in infectivity. These analyses aimed to define the diversity, evolutionary relationships and host-associated patterns of fly-derived bacteriophages and to assess the extent to which this collection expands the known genomic diversity of clinically relevant phage groups.

## Results

### Fly-associated phage diversity

A total of 144 bacteriophages were isolated from synanthropic flies collected in Nigeria, targeting 15 bacterial host species. Phage propagation titres ranged from 2.5 × 10⁴ to 2.7 × 10¹⁰ PFU/mL, with a median titre of 3.6 × 10⁸ PFU/mL. Despite considerable variation among isolates, most phages reached titres exceeding 10⁸ PFU/mL. The collection included phages infecting a broad range of clinically important Gram-negative pathogens, including *E. coli*, *Enterobacter* spp., *Klebsiella* spp., *P. aeruginosa*, *A. baumannii*, *P. mirabilis*, *C. freundii*, *S. marcescens* and *S. enterica*, highlighting synanthropic flies as a rich reservoir of phages against priority bacterial pathogens. *E. coli* (n = 56), *Enterobacter* spp. (n = 42) and *Klebsiella* spp. (n = 25) were the most frequent bacterial hosts used for phage isolation (Supplemental Figure 1). Several AVIP phages were isolated using high-risk multidrug-resistant lineages as hosts, including *E. coli* ST131 and ST405, *K. pneumoniae* ST11, ST15 and ST258, and *P. aeruginosa* ST235 and ST244.

Whole-genome sequences were successfully generated for 135 of the 144 initially isolated phages. Despite repeated sequencing attempts using both Oxford Nanopore and short-read sequencing technologies, nine phages failed to yield complete genome assemblies. Additionally, three isolates (AVIP167, AVIP174 and AVIP179) remained as mixed populations despite three rounds of plaque purification. Each mixed stock contained two genetically distinct bacteriophages, resulting in a final collection of 138 sequenced phage genomes. More than 94% of the sequenced phages could be assigned to an existing taxonomic framework, while 5.1% remained completely unclassified, highlighting the presence of potentially novel viral diversity within Nigerian fly-associated phage populations. Taxonomic analysis revealed extensive diversity within the fly-associated phage collection, comprising 13 families, 11 subfamilies and 34 genera. *Straboviridae*, *Mktvariviridae* and *Autotranscriptaviridae* were among the most represented families, while several additional families were represented by only a small number of isolates, illustrating the broad taxonomic breadth of the collection.

Genome sizes varied markedly across the collection and were associated with distinct genomic features, with GC content ranging from approximately 31% to 62%. Larger genomes generally exhibited lower GC contents, although considerable variation was observed among taxonomic groups (Figure 1). The number of predicted tRNAs also varied substantially and tended to increase with genome size, with the largest tRNA repertoires occurring predominantly among phages with genomes exceeding 100 kb (Figure 1). Functional annotation further revealed differences in predicted gene content among phage families. While genes associated with DNA/RNA metabolism, genome packaging, structural and tail functions, lysis, transcription and host takeover were represented to varying degrees across families, a substantial proportion of predicted ORFs remained functionally uncharacterised (Figure 1).

**Figure 1.**
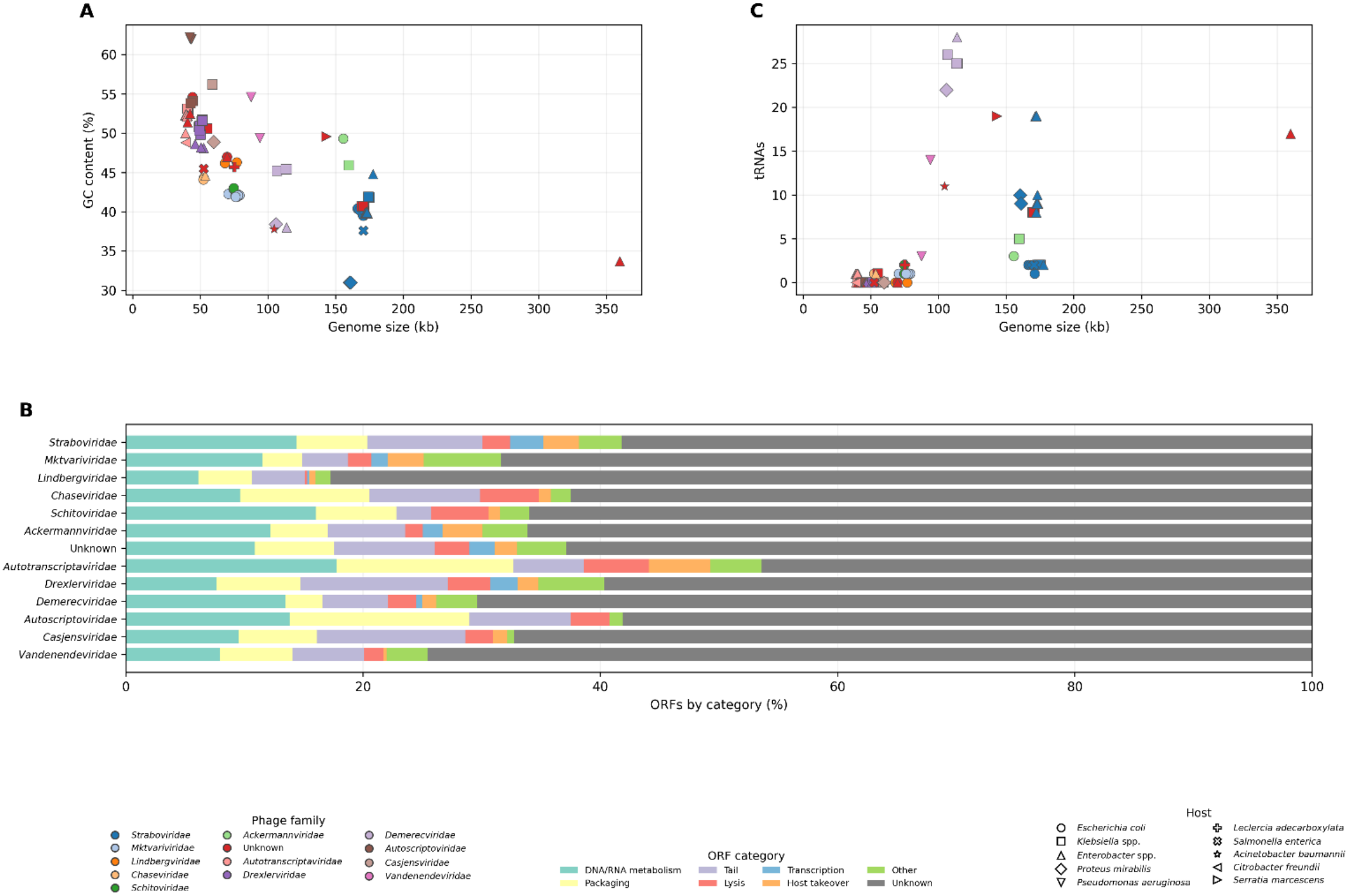
Genomic characteristics and predicted functional composition of the fly-associated bacteriophage collection. **(A)** Relationship between phage genome size and GC content. Each point represents an individual phage, with colours indicating phage family and symbols indicating the bacterial host species used for isolation. **(B)** Distribution of predicted open reading frames (ORFs) among functional categories for each phage family. Stacked bars represent the mean proportion of ORFs assigned to DNA/RNA metabolism, packaging, tail-associated functions, lysis, transcription, host takeover, other functions, or proteins of unknown function. Phages without a defined family-level taxonomic assignment are shown as Not Defined Yet. **(C)** Relationship between genome size and the number of predicted tRNA genes. As in panel A, colours indicate phage family and symbols indicate bacterial host species. Together, these analyses illustrate variation in genome architecture and predicted functional composition across the taxonomically and host-diverse phage collection.

Lifestyle predictions varied among methods. BACPHLIP and Graphage classified 135/138 genomes (97.8%) as virulent, consistently identifying only AVIP167A, AVIP174B and AVIP179A as temperate. PhageLeads showed similar overall predictions, classifying 133/138 genomes (96.4%) as virulent, but additionally identified AVIP64 and AVIP207 as temperate. In contrast, PhaTYP and DeePhage classified an additional 26 genomes as temperate. Notably, all 26 discordant genomes belonged to the genus *Kuravirus* (*Mktvariviridae*, *Gordonclarkvirinae*) (Supplemental Figure 2). Inspection of Pharokka annotations failed to identify canonical lysogeny-associated genes in the Kuraviruses genomes, whereas the three consistently predicted temperate phages encoded combinations of integrases, repressors, excisionases and/or antirepressors. Thus, the additional temperate assignments by PhaTYP and DeePhage likely reflect a lineage-associated prediction signal rather than unequivocal evidence of lysogeny.

### Environmental and geographical relationships of fly-associated phages

To investigate the ecological and geographical distribution of bacteriophages genetically related to the AVIP collection, intergenomic similarities between 138 AVIP phages and 236 NCBI reference genomes were analysed using VIRIDIC and visualised as a genomic similarity network (Figure 2). The analysis revealed substantial variation in genomic relatedness, with the highest similarity to NCBI reference genomes ranging from 0.089% to 97.11% (median, 90.88%). Overall, 121 AVIP phages (87.7%) exhibited ≥70% intergenomic similarity to at least one reference genome, including 76 (55.1%) and 10 (7.2%) with similarities ≥90% and ≥95%, respectively. Conversely, 17 AVIP phages (12.3%) showed no reference matches exceeding 70% similarity, suggesting that some lineages are poorly represented among the analysed reference genomes. Among the 76 AVIP phages with ≥90% similarity to NCBI genomes, 72 were related to phages recovered from sewage or wastewater, while additional relationships were identified with freshwater (n = 25), agricultural or animal-associated environments (n = 14), and other environmental sources (Figure 2). Notably, 28 AVIP phages exhibited ≥90% similarity to reference genomes originating from at least two distinct, classified environmental categories, demonstrating that closely related phages have been recovered from different ecological settings. Geographical comparisons further revealed high similarity matches across Asia (n = 64 AVIP phages), Europe (n = 33), North America (n = 29), Africa (n = 6), and Oceania (n = 4), with 45 AVIP phages sharing ≥90% similarity with reference genomes originating from at least two geographical regions (Supplemental Figure 3).

**Figure 2.**
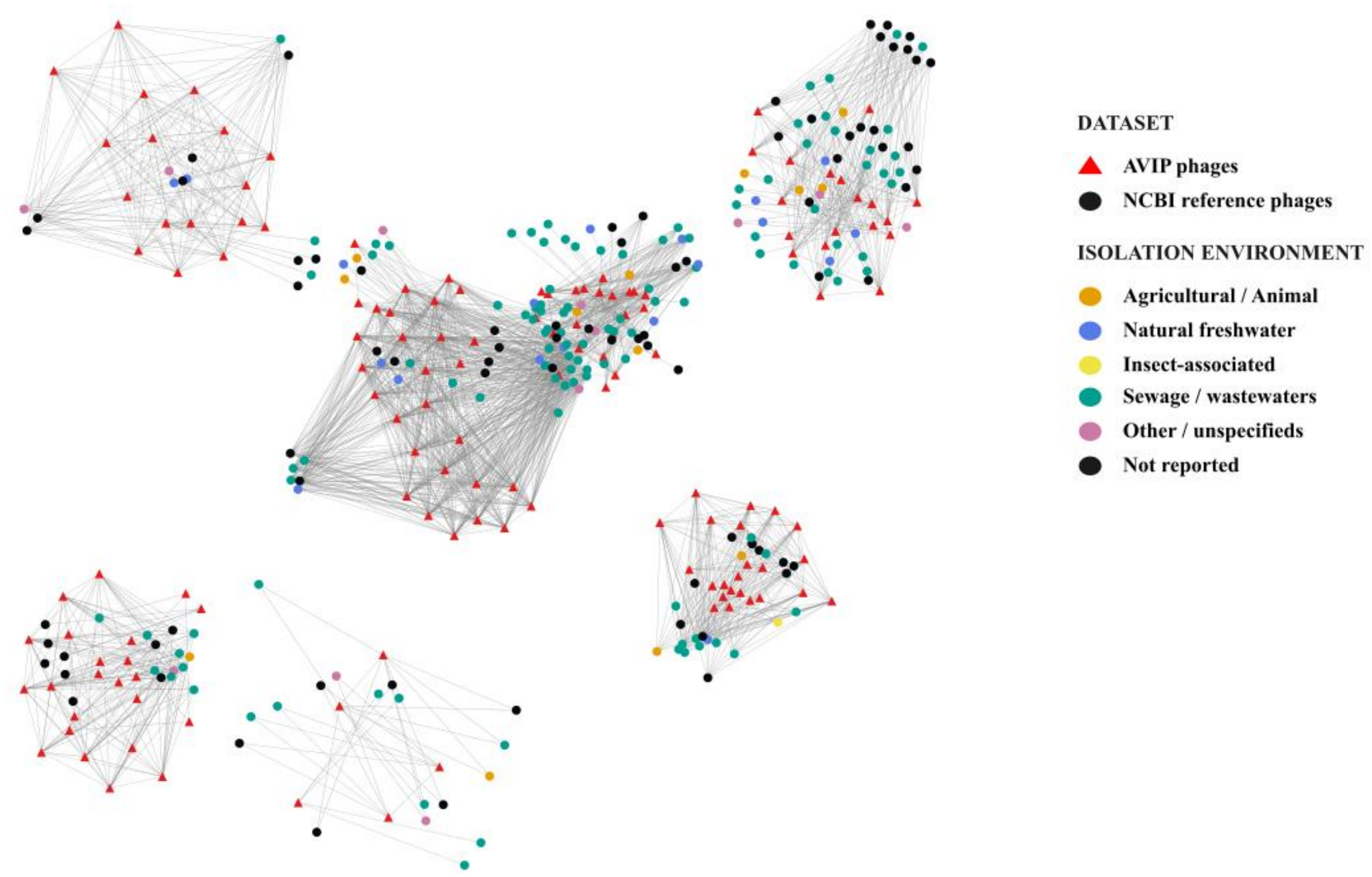
Genomic relationships between bacteriophages isolated from hospital-associated flies in Nigeria and reference bacteriophages from diverse environments. Genomic similarity network comparing 138 AVIP bacteriophages isolated from hospital-associated flies in Nigeria with 236 NCBI reference phages. Pairwise intergenomic similarities were calculated using VIRIDIC and visualised in Cytoscape. Red triangles represent AVIP phages, while circles represent NCBI phages, coloured according to their reported isolation environments. Edges indicate positive intergenomic similarity values, with greater opacity representing higher genomic similarity.

### Host-associated taxonomic structure

To investigate the host-associated taxonomic structure of the bacteriophage collection, a multi-layer Sankey diagram was generated linking bacterial host species, sequence types (STs), phage families, subfamilies, and genera (Figure 3). The analysis revealed a complex network of associations between bacterial hosts and phage taxa, highlighting substantial taxonomic diversity across the collection.

**Figure 3.**
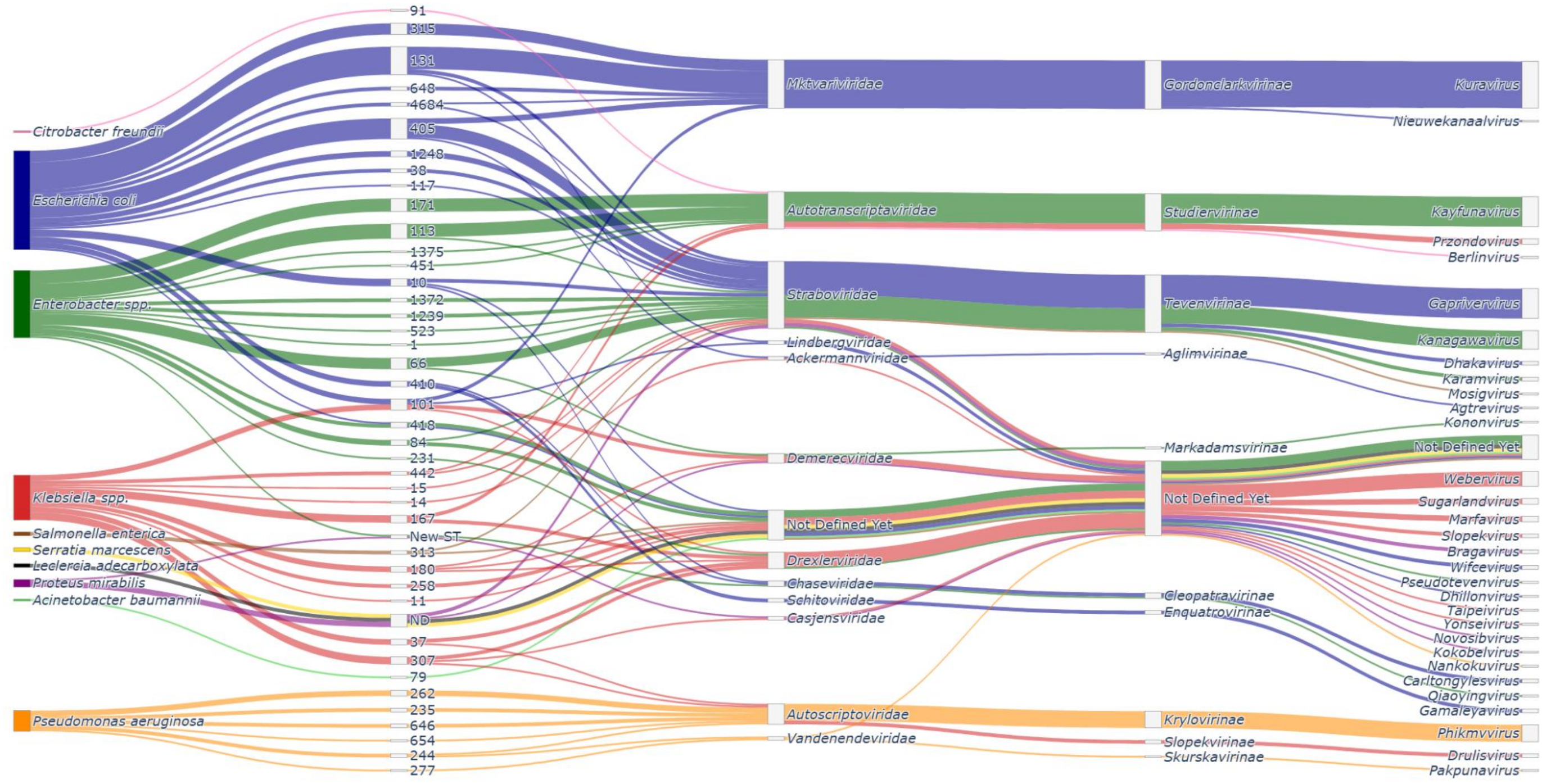
Host and taxonomic diversity of bacteriophages recovered from hospital-associated flies. Sankey diagram illustrating the relationships between the bacterial hosts used for phage isolation and the taxonomic classification of the recovered bacteriophages. Flows connect bacterial host species to host sequence type (ST), followed by phage family, subfamily and genus. The width of each flow is proportional to the number of phages represented within the corresponding category, while flow colours indicate the bacterial species from which the phages were isolated. Bacterial isolates for which a sequence type was unavailable or could not be assigned are indicated as ND or New ST, respectively. Phage taxonomic groups without a currently defined assignment at the corresponding taxonomic rank are indicated as Not Defined Yet.

Several phage families and subfamilies were identified across multiple bacterial isolation hosts, indicating that closely related phages could be recovered using distinct bacterial species despite originating from the same environmental reservoir. The family *Straboviridae* represented the most abundant taxonomic group within the collection, comprising 36 phages distributed across eight genera and recovered using 21 bacterial isolation hosts spanning multiple species (Table 1, Figure 3). However, stronger host-associated patterns emerged at lower taxonomic ranks demonstrated by the clear association of several genera with specific host lineages. For example, *Kuravirus* and *Gaprivervirus* were predominantly associated with *E. coli* lineages, including ST131, whereas *Kanagawavirus* was largely linked to *Enterobacter* spp. ST66, *Kayfunavirus* to *Enterobacter* spp., *Webervirus* to *Klebsiella* spp., and *Phikmvvirus* to *P. aeruginosa* (Figure 3). These findings indicate that while higher taxonomic groups are widely distributed across bacterial hosts, phage genera exhibit increasing host-associated clustering, revealing a structured host-phage network within the fly-associated phage community.

**Table 1.**
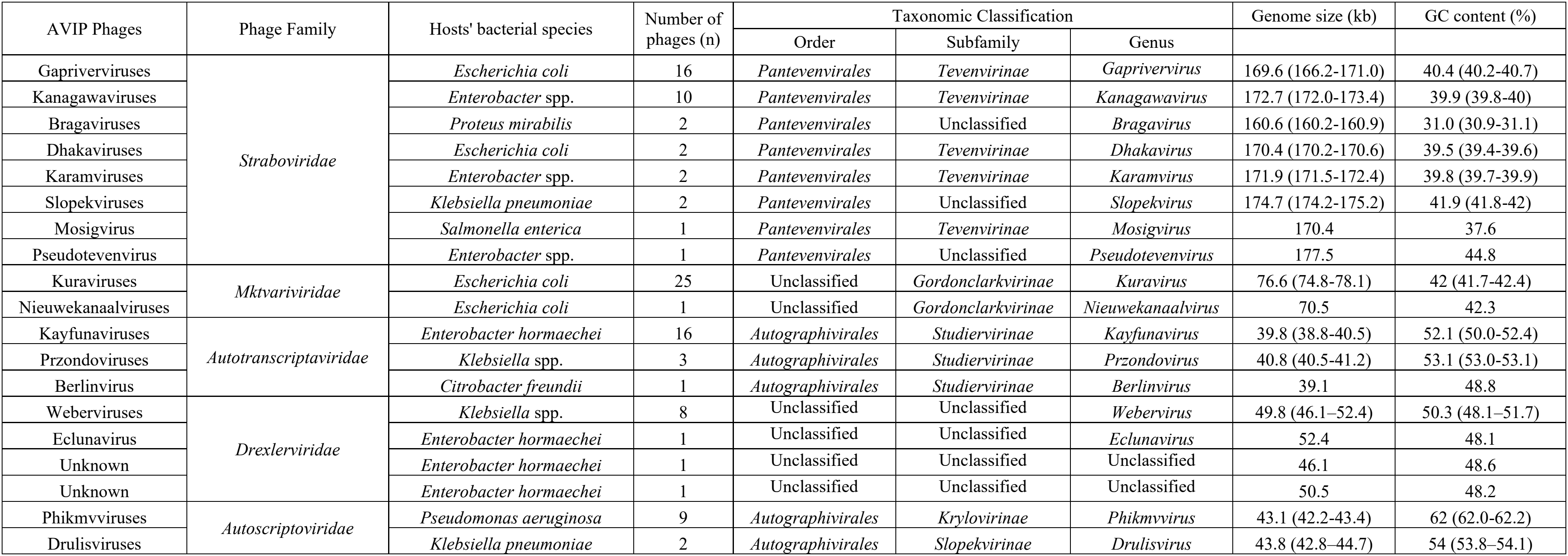
Taxonomic classification and genomic characteristics of AVIP bacteriophages isolated against different bacterial hosts. Bacteriophages are grouped according to their assigned viral families and genera. The table presents the bacterial host species used for phage isolation, the number of phages assigned to each taxonomic group, and their classification at the order, subfamily and genus levels. Genome size (kb) and guanine–cytosine (GC) content (%) are expressed as mean values, with the corresponding minimum and maximum values in parentheses for groups containing multiple phages. For groups represented by a single phage, individual values are reported. Unclassified indicates taxonomic ranks for which no classification was assigned. Taxonomic assignments are presented according to the classification used in this study.

### Phylogenomic diversity reveals multiple evolutionary lineages among fly-associated phages

Proteome-based phylogenomic analysis of the 138 sequenced AVIP phages revealed extensive evolutionary diversity, with isolates distributed across multiple deeply separated lineages corresponding broadly to their family- and genus-level taxonomic assignments (Figure 4). Rather than being dominated by a small number of closely related phages, the collection encompassed numerous phylogenetically distinct lineages, including both densely sampled clades and genera represented by individual or few isolates. Phylogenetic structure was partly associated with bacterial host, with phages infecting the same species frequently clustering within related lineages. However, multiple distantly related phage lineages infected the same bacterial hosts, demonstrating that the phage diversity recovered from hospital-associated flies extends across independent evolutionary backgrounds.

**Figure 4.**
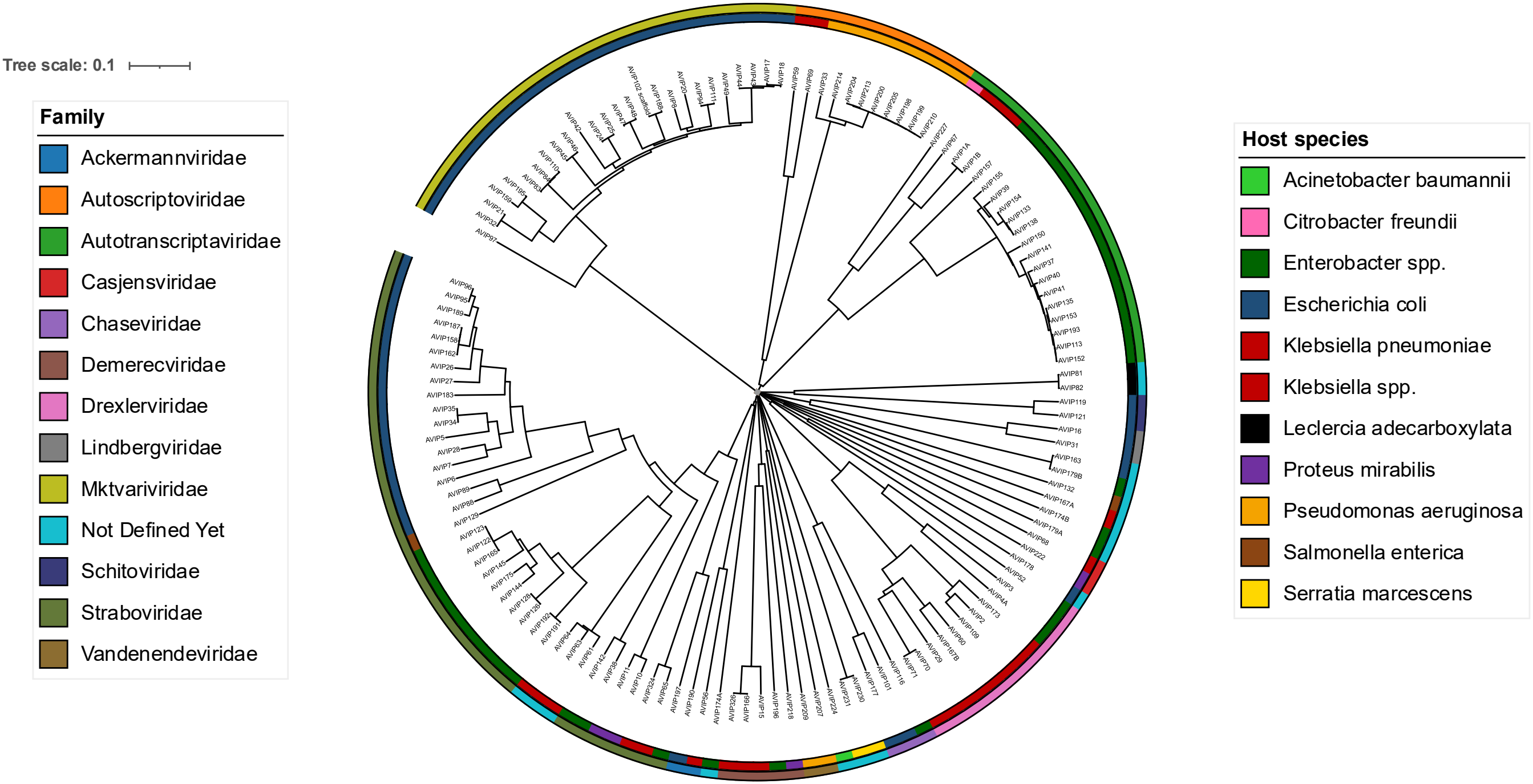
Proteome-based phylogenetic relationships among the AVIP bacteriophage collection. Proteomic relationships among AVIP phages were inferred using VIPTree based on genome-wide sequence similarities calculated by tBLASTx. The resulting proteomic tree was visualised and annotated using Interactive Tree Of Life (iTOL). Concentric annotation rings indicate taxonomic family (inner ring) and bacterial host species used for phage isolation (outer ring), with colours corresponding to the categories shown in the accompanying keys. Phages without a family-level taxonomic assignment are indicated as unassigned.

To complement the proteome-based phylogenomic analysis, pairwise intergenomic similarities were calculated using VIRIDIC (Supplemental Figure 4). The resulting similarity matrix revealed clusters of closely related genomes separated by regions of low nucleotide similarity, further resolving genomic relationships within the AVIP collection. *Straboviridae* was the most represented family and encompassed multiple distinct AVIP lineages. Its extensive representation and genomic diversity prompted further comparative analysis with publicly available *Straboviridae* genomes.

### Comparative phylogenomics reveals conserved and lineage-specific genomic diversity within Straboviridae

To place the fly-associated *Straboviridae* within the known diversity of the family, the 36 AVIP genomes were compared with 82 publicly available *Straboviridae* genomes representing eight genera. Phylogenomic reconstruction broadly supported the taxonomic assignments of the AVIP isolates, with phages assigned to *Kanagawavirus*, *Karamvirus*, *Gaprivervirus*, *Dhakavirus*, *Bragavirus*, *Mosigvirus*, *Pseudotevenvirus* and *Slopekvirus* clustering with corresponding reference genomes (Figure 5). Several AVIP genomes were closely related to previously characterised representatives, including AVIP38 within *Karamvirus*, AVIP10 and AVIP11 within *Bragavirus*, AVIP129 within *Mosigvirus*, AVIP197 within *Pseudotevenvirus* and AVIP65 within *Slopekvirus*.

**Figure 5.**
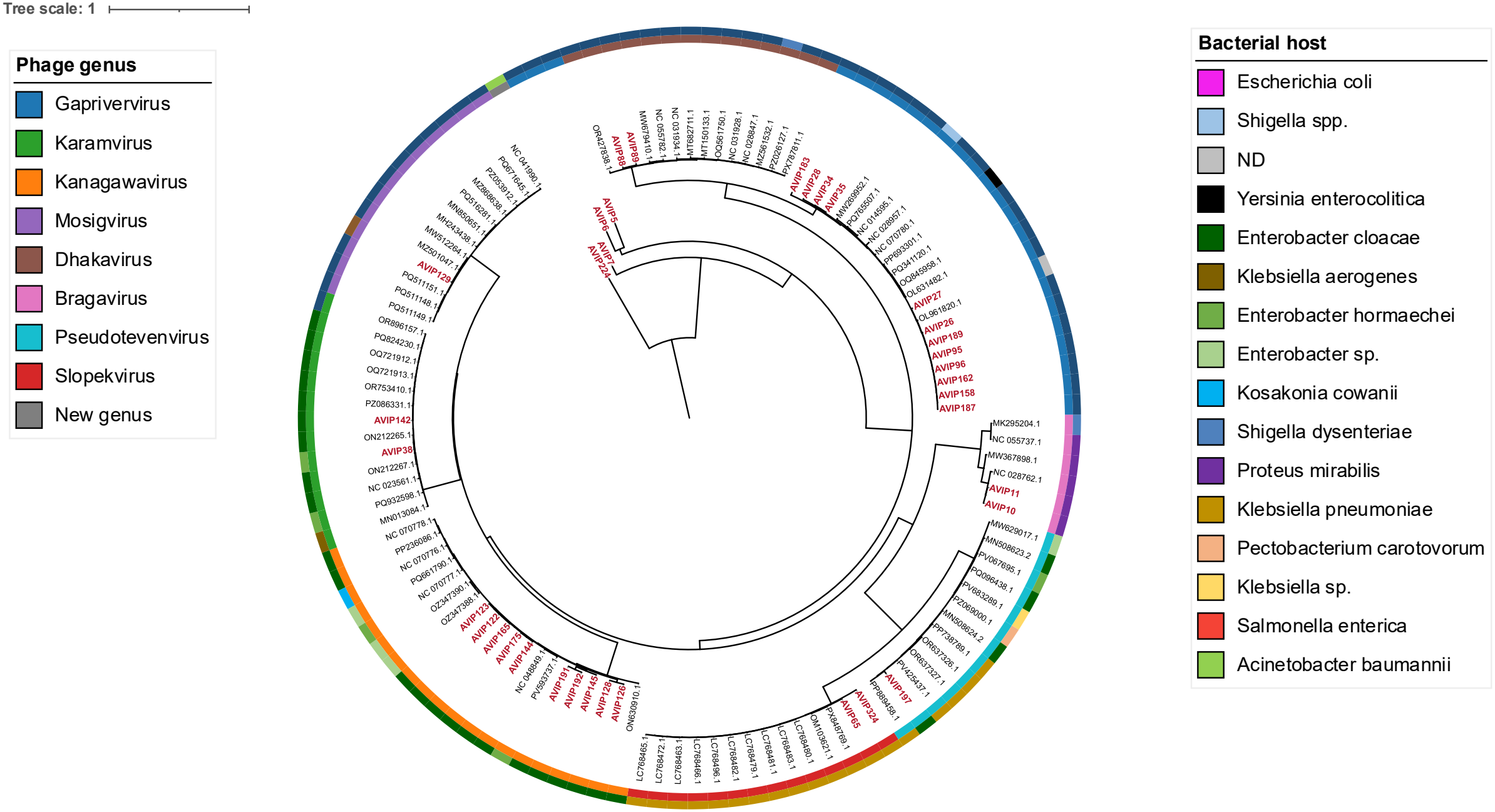
Phylogenomic relationships of AVIP phages within the family *Straboviridae*. Phylogenomic relationships were inferred from 119 phage genomes, comprising 36 AVIP phages assigned to the family *Straboviridae*, 82 closely related *Straboviridae* reference genomes retrieved from NCBI, and AVIP224 included as an outgroup. Orthologous protein groups and the species tree were inferred using OrthoFinder v2.5.5. The resulting tree was visualised and annotated using Interactive Tree Of Life (iTOL), with annotation layers indicating phage origin and taxonomic classification according to the accompanying colour keys.

Despite this overall concordance, the AVIP genomes were not uniformly interspersed among reference phages. Several AVIP-enriched sub lineages were evident within established genera. Within *Gaprivervirus*, AVIP95, AVIP96, AVIP158, AVIP162, AVIP187 and AVIP189 formed a closely related lineage, whereas AVIP34 and AVIP35 constituted a second distinct cluster. Similarly, within *Kanagawavirus*, AVIP122, AVIP123 and AVIP165 formed a tightly related subgroup, with AVIP144 and AVIP175 occupying a neighbouring AVIP-enriched lineage. These patterns demonstrate that the fly-associated collection contains previously underrepresented genomic diversity within established *Straboviridae* genera rather than representing exclusively close derivatives of currently available reference genomes.

Comparative proteomic analysis further revealed a conserved genomic backbone accompanied by extensive accessory diversity. Across the 118 *Straboviridae* genomes, OrthoFinder identified 1,250 orthogroups, including 79 core orthogroups shared by all genomes and seven single-copy core orthogroups. Ninety-three orthogroups were present in ≥95% of genomes, whereas the remaining orthogroups displayed variable distributions across the family. Overall, 35,707 of 36,482 predicted proteins (97.9%) across the complete dataset, including the outgroup, were assigned to orthogroups. Together, these results indicate that the broad phylogenetic diversity of *Straboviridae* is underpinned by a conserved protein repertoire alongside a substantially more variable accessory genome.

Accessory gene repertoires showed pronounced genus-associated structuring. *Bragavirus* and *Karamvirus* exhibited the largest numbers of genus-enriched orthogroups (76 and 68, respectively), whereas *Dhakavirus* contained only five, indicating substantial differences in the extent of lineage-associated gene content across *Straboviridae*. Several genus-associated orthogroups encoded proteins implicated in host–phage interactions and phage development, including inhibitors of host transcription, RNA polymerase-modifying proteins, restriction-modification evasion factors, transcriptional regulators, glucosyltransferases, tail-fibre adhesins, and Hoc-like capsid decoration proteins. Nevertheless, most genus-associated orthogroups encoded hypothetical proteins, indicating that much of the functional diversification separating these evolutionary lineages remains uncharacterised.

### Morphological diversity reflects the genomic diversification of the AVIP collection

Transmission electron microscopy demonstrated that the extensive genomic diversity of the AVIP collection was accompanied by equally diverse virion architectures (Figure 6). Representatives of all major taxonomic groups displayed characteristic morphologies concordant with their genomic classification, whereas phages belonging to the same genus exhibited highly conserved structural organisation. Overall, the TEM analyses provided independent morphological support for the taxonomic framework established through whole-genome sequencing.

**Figure 6.**
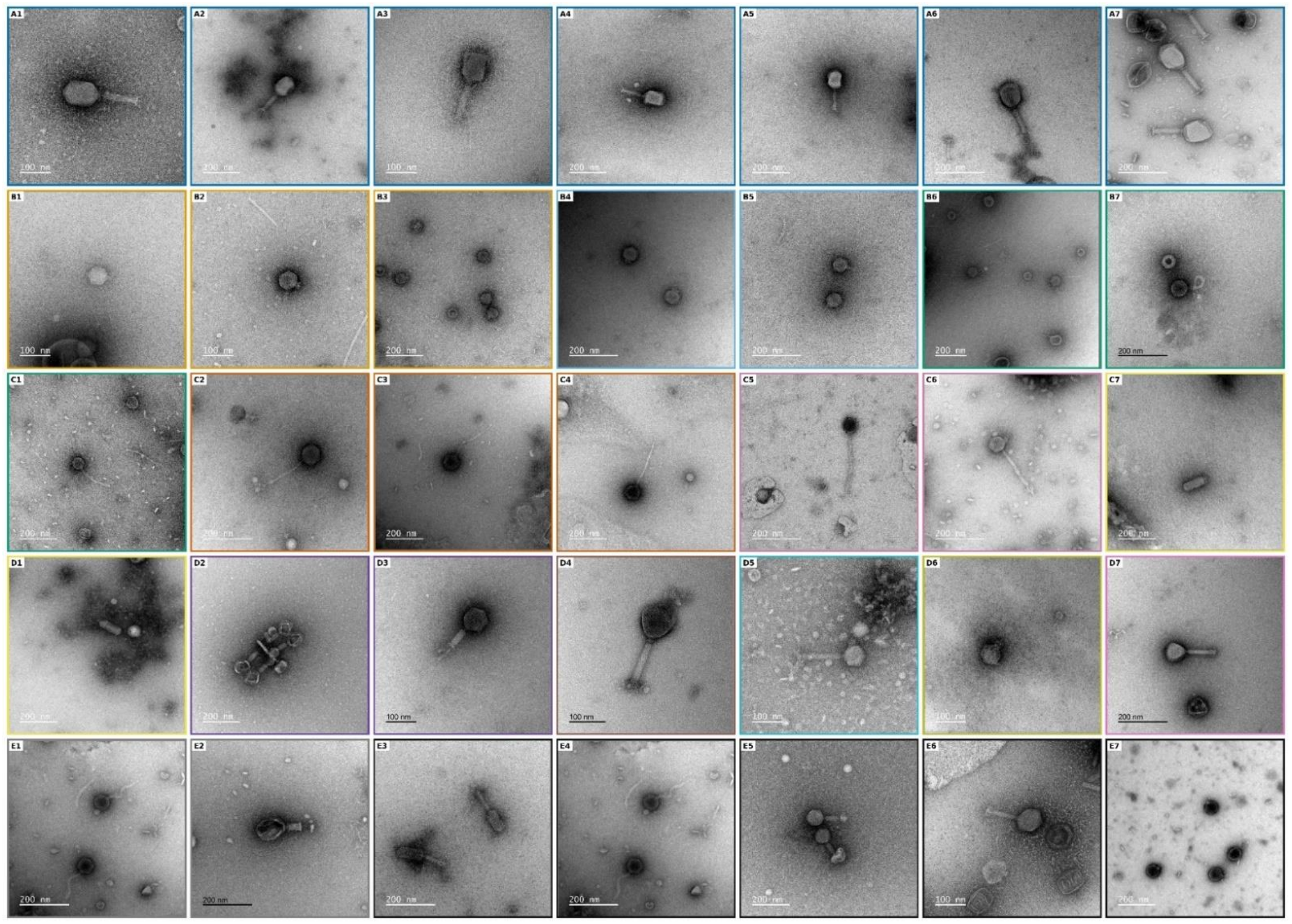
Morphological diversity of bacteriophages isolated from flies collected in hospital environments. Representative transmission electron microscopy (TEM) images of 35 bacteriophages selected to illustrate the morphological and taxonomic diversity of the AVIP collection. Individual phages are shown in panels A1–E7 (Phage IDs can be found in the Supplemental Table 10). Coloured borders indicate the taxonomic assignment of each phage at the family level, with distinct colours representing different families; phages without an established family-level assignment are indicated separately. The collection exhibited substantial morphological diversity, including phages with different capsid architectures and tail morphologies, consistent with the broad genomic diversity observed across the collection. Scale bars are shown individually within each micrograph and correspond to either 100 or 200 nm.

Comparative morphometric analyses revealed the presence of the three morphotypes often associated with tailed phages (Myoviridae, Siphoviridae, and Podoviridae). The morphological differences were observed across several structural features, including capsid dimensions, capsid morphology, tail length and width, tail shape, collar presence or absence, tail fibre architecture, and overall virion size. Rather than being restricted to a single virion component, these differences reflected broader genus-associated structural variation across the collection.

These patterns were particularly evident within the family *Straboviridae*, whose members shared the characteristic myovirus morphology consisting of an icosahedral capsid attached to a contractile tail, yet exhibited pronounced genus-associated structural variation (Figure 6). Comparative morphometric analysis demonstrated significant differences in capsid dimensions, neck/collar width, tail length, tail width, tail fibre length, and overall virion size among the analysed genera, whereas baseplate width remained comparatively conserved (Supplemental Table 1, Supplemental Table 2). Among the analysed representatives, *Slopekvirus* exhibited the largest virions and longest tail fibres, whereas *Karamvirus* and *Pseudotevenvirus* displayed comparatively compact virion architectures. *Gaprivervirus* representatives were characterised by relatively long tail fibres, while *Kanagawavirus* exhibited distinct tail morphology, including thicker tails and more prominent collar/baseplate structures.

*Kuravirus* exhibited the distinctive elongated C3 morphotype that remained highly conserved among analysed representatives. Similar morphological conservation was observed within *Webervirus*, *Kayfunavirus*, *Berlinvirus*, *Przondovirus*, *Drulisvirus,* and *Phikmvvirus*, indicating that virion architecture is strongly conserved within genera despite the extensive diversity observed across the collection (Figure 6).

Finally, representative ICTV-unclassified phages were examined to assess whether their virion morphology paralleled the genomic novelty identified through phylogenomic analyses. Although several representatives exhibited distinctive structural characteristics, others were morphologically indistinguishable from members of recognised genera despite their highly divergent genomes (Figure 6, Supplemental Figure 5). This discordance between genomic and morphological diversity suggests that virion architecture is evolutionarily more conserved than genome composition, emphasising that morphology alone is insufficient to resolve bacteriophage taxonomy.

### Functional characterisation and therapeutic options

#### Phage susceptibility patterns across bacterial species and lineages

Phage susceptibility testing performed at 25°C was quantitatively assessed using the Weighted Lytic Activity Index (wLAI), which integrates positive lysis (P) and opaque lysis (OL) reactions into a single metric (Figure 7). Following quality control, 144 AVIP phages were included in the analysis. The wLAI values ranged from 1 to 73, corresponding to normalised weighted lytic activity (nwLAI) values of 0.002–0.131, whereas species-adjusted weighted lytic activity (sawLAI), accounting for differences in the number of eligible bacterial isolates, ranged from 0.006 to 0.493 (Supplemental Table 3). The highest wLAI values were recorded for AVIP38 (*Karamvirus*; 73), followed by AVIP144 and AVIP175 (*Kanagawavirus*; both 72), and AVIP122 and AVIP123 (*Kanagawavirus*; both 66) (Figure 7). These phages exhibited activity against multiple bacterial species, particularly members of the *Enterobacter cloacae* complex and related *Enterobacter* spp., encompassing several sequence types (STs) (Supplemental Table 3).

**Figure 7.**
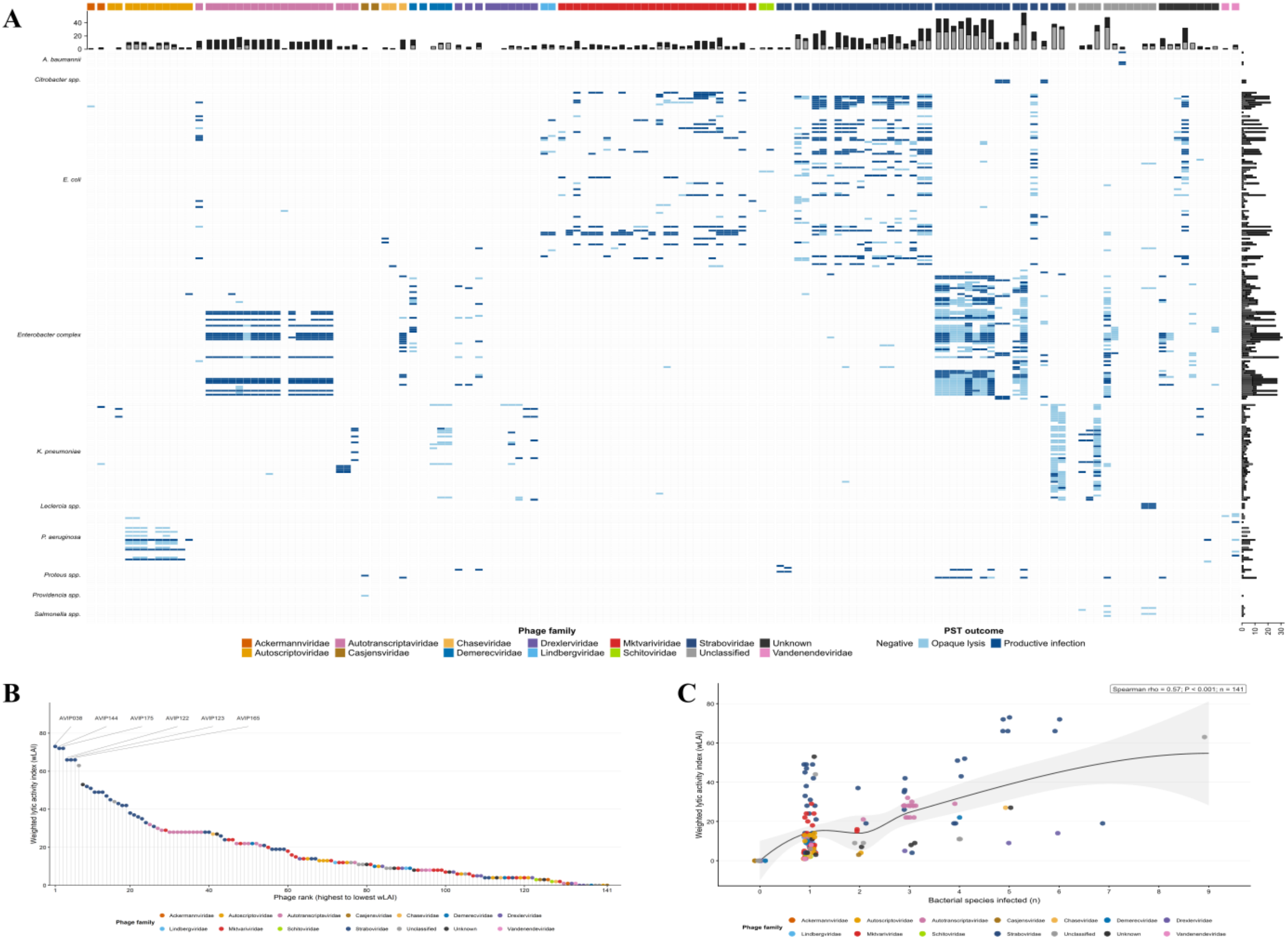
Phage susceptibility profile weighted lytic activity and bacterial host-range breadth of AVIP bacteriophages. (A) Global phage susceptibility profiles of 141 AVIP bacteriophages against 291 bacterial isolates tested at 25°C. Heatmap cells represent productive infection (P, dark blue), opaque lysis (OL, light blue) or no detectable susceptibility (N, white). Bacterial isolates are grouped by species or species complex (rows), while bacteriophages are organised according to viral family and genus (columns). The coloured annotation strip above the heatmap indicates viral family, including unclassified phages and those with unknown taxonomic assignments. Stacked bar charts above and to the right of the heatmap indicate the numbers of productive infections (black) and opaque lysis reactions (grey) recorded for each phage and bacterial isolate, respectively. (B) Distribution of weighted lytic activity index (wLAI) values across the 141 AVIP bacteriophages, ranked from highest to lowest activity. The wLAI was calculated by assigning scores of 2 for productive infection, 1 for opaque lysis and 0 for non-susceptibility, with scores summed across bacterial isolates. Each point represents an individual phage, coloured according to its viral family. The six highest-ranking phages are identified. (C) Relationship between bacterial species host-range breadth and wLAI among the AVIP bacteriophages. Each point represents an individual phage, coloured according to viral family. Host-range breadth represents the number of bacterial species exhibiting productive infection or opaque lysis. The fitted curve represents a locally estimated scatterplot smoothing (LOESS) trend, with the shaded area indicating its 95% confidence interval. Spearman’s rank correlation revealed a moderate positive association between species breadth and wLAI (ρ = 0.57, P < 0.001; n = 141). P, productive infection; OL, opaque lysis; N, non-susceptible; wLAI, weighted lytic activity index.

Substantial differences in lytic activity were observed across phage taxonomic groups. At the family level, *Straboviridae* exhibited the highest mean wLAI (37.1 ± 19.8) and sawLAI (0.239), followed by *Autotranscriptaviridae* (mean wLAI = 22.9 ± 8.5; mean sawLAI = 0.209), whereas *Mktvariviridae* displayed lower overall activity (mean wLAI = 11.9; mean sawLAI = 0.065). Among genera represented by multiple phages, *Gaprivervirus* exhibited the highest mean wLAI (32.0 ± 14.2), followed by *Kayfunavirus* (25.4 ± 6.9), whereas *Kuravirus* displayed comparatively low activity (12.3 ± 7.1). Additional analyses can be found in the Supplemental Table 4. However, species-adjusted normalisation revealed a different pattern, with *Kayfunavirus* exhibiting a higher mean sawLAI than *Gaprivervirus* (0.236 versus 0.169). These differences were accompanied by variation in host breadth: *Kayfunavirus* phages infected an average of 2.9 bacterial species, with individual phages infecting up to four, whereas *Gaprivervirus* phages infected an average of 1.5 species despite their relatively high weighted activity. Members of *Straboviridae* collectively exhibited susceptibility interactions across eight bacterial species, demonstrating the diversity of host associations represented within this family (Figure 7; Supplemental Table 5).

Bacterial susceptibility varied considerably across the tested species, with members of the *Enterobacter cloacae* complex exhibiting the highest overall susceptibility. *Enterobacter hormaechei* showed the highest normalised susceptibility score (0.104), followed by *Enterobacter cloacae* (0.058). In contrast, *K. pneumoniae* exhibited comparatively low susceptibility despite representing 50 isolates in the panel. Although *E. coli* was the most represented species (89 isolates), it displayed an intermediate normalised susceptibility score (0.041), while exhibiting susceptibility to phages belonging to 15 genera. Similarly, *E. hormaechei*, *E. cloacae,* and *K. pneumoniae* were susceptible to phages from 14, 12, and 13 genera, respectively. Distinct host-associated patterns were also observed among phage genera. *Gaprivervirus* and *Kuravirus* were predominantly associated with *E. coli*, accounting for 98.2% and 99.3% of their respective susceptible interactions. Conversely, *Kayfunavirus* phages were primarily active against *E. hormaechei* (68.8%) and *E. cloacae* (22.9%), whereas *Kanagawavirus* displayed a broader distribution of susceptible interactions across *Enterobacter* spp., with individual phages infecting up to six bacterial species. Members of *Pseudotevenvirus* exhibited activity against seven bacterial species, further illustrating the variation in species-level host breadth across the collection (Supplemental Table 6).

At the bacterial lineage level, phage susceptibility ranged from highly restricted interactions to broad activity across genetically diverse hosts. AVIP132, AVIP38, AVIP165, and AVIP144 exhibited the greatest lineage breadth, with activity against 32, 29, 25 and 24 distinct STs, respectively. At the genus level, *Gaprivervirus* and *Kanagawavirus* collectively exhibited activity against 39 and 36 bacterial lineages, respectively, followed by *Karamvirus* (29) and *Kuravirus* (25). Conversely, several genera, including *Drulisvirus*, *Nieuwekanaalvirus*, *Bragavirus*, *Agtrevirus,* and *Nankokuvirus*, exhibited activity against only one bacterial lineage. Substantial variation was also observed among clinically relevant bacterial STs. *E. hormaechei* ST113 exhibited the highest normalised susceptibility score (0.184), with all tested isolates susceptible to at least one phage and 31 phages exhibiting activity against this lineage. Similarly, *E. cloacae* ST346 and *E. hormaechei* ST171 were susceptible to 27 and 30 phages, respectively. Although *E. coli* ST69 and ST131 were susceptible to 37 and 36 phages, respectively, their normalised susceptibility scores were lower than those of the most susceptible *Enterobacter* lineages, indicating differences in the distribution and intensity of observed lysis reactions.

#### Temperature effect on phage activity

We also investigated whether the phage collection maintained its lytic activity under physiological conditions (37°C). Overall, only a modest reduction in susceptibility was observed, with the proportion of positive PST interactions decreasing from 2.8% at 25°C to 2.6% at 37°C (Supplemental Figure 6). This reduction corresponded to a decrease in the total weighted lytic activity index (wLAI) from 2687 to 2465, indicating an overall reduction of 8.3% in lytic activity at 37°C. Despite this reduction, most phages remained active at physiological temperature, suggesting that the collection is generally robust to temperature changes, although the magnitude of the effect varied considerably among individual phages and taxonomic groups.

Among the bacterial species evaluated, phage activity against *P. aeruginosa* was largely preserved at 37°C, with the total number of positive interactions remaining unchanged (77 interactions at both temperatures) and only a marginal reduction in weighted lytic activity (wLAI) from 104 to 102, corresponding to 98.1% of the activity observed at 25°C. In contrast, phage activity against several members of the Enterobacterales was more markedly affected by the increase in temperature, with wLAI values decreasing to 88.4% of the activity observed at 25°C for *E. coli* and 87.0% for *K. pneumoniae*.

Analysis of the individual phages exhibiting the greatest increases and decreases in weighted lytic activity following incubation at 37°C suggested no consistent association with phage taxonomy or bacterial host. Both temperature-resilient and temperature-sensitive phages were distributed across multiple families and genera and infected diverse bacterial species, indicating that the response to increased temperature was highly phage-specific rather than determined by broad taxonomic affiliation or host range. At the genus level, the effect of temperature was not uniform across the collection. Several genera maintained similar levels of weighted lytic activity at both temperatures, including *Kayfunavirus* (mean wLAI 25.4 at 25°C versus 25.5 at 37°C), *Kanagawavirus* (52.6 versus 50.9) and *Phikmvvirus* (10.4 versus 9.8). In contrast, greater reductions were observed for *Gaprivervirus* (32.0 versus 28.3), *Kuravirus* (12.3 versus 10.5) and *Marfavirus* (21.7 versus 11.3). These results indicate that the effect of temperature on phage activity was genus-dependent, although comparisons involving genera represented by few phages should be interpreted cautiously.

#### Quantitative assessment of phage infectivity and bacterial growth inhibition

To further characterise the therapeutic potential of the AVIP collection, efficiency of plating (EOP) was determined for all phage–host interactions classified as productive or opaque lysis during phage susceptibility testing. A total of 1,630 phage-host interactions involving 133 phages and 279 clinical isolates were evaluated (Supplemental Figure 7). Detectable phage replication was observed for 80.7% of interactions, whereas 19.3% produced no detectable plaques despite being classified as susceptible by PST (Figure 8). Among interactions with detectable replication, EOP values spanned several orders of magnitude and displayed a bimodal distribution, with a population of low-efficiency interactions and a second, more prominent peak centred around EOP values approaching 1 (Figure 8). Among all tested interactions, 40.5% exhibited high infection efficiency (EOP ≥ 0.1), including 15.0% with EOP ≥ 1, demonstrating that a substantial proportion of the AVIP collection retained efficient productive infection across genetically diverse clinical isolates (Figure 8).

**Figure 8.**
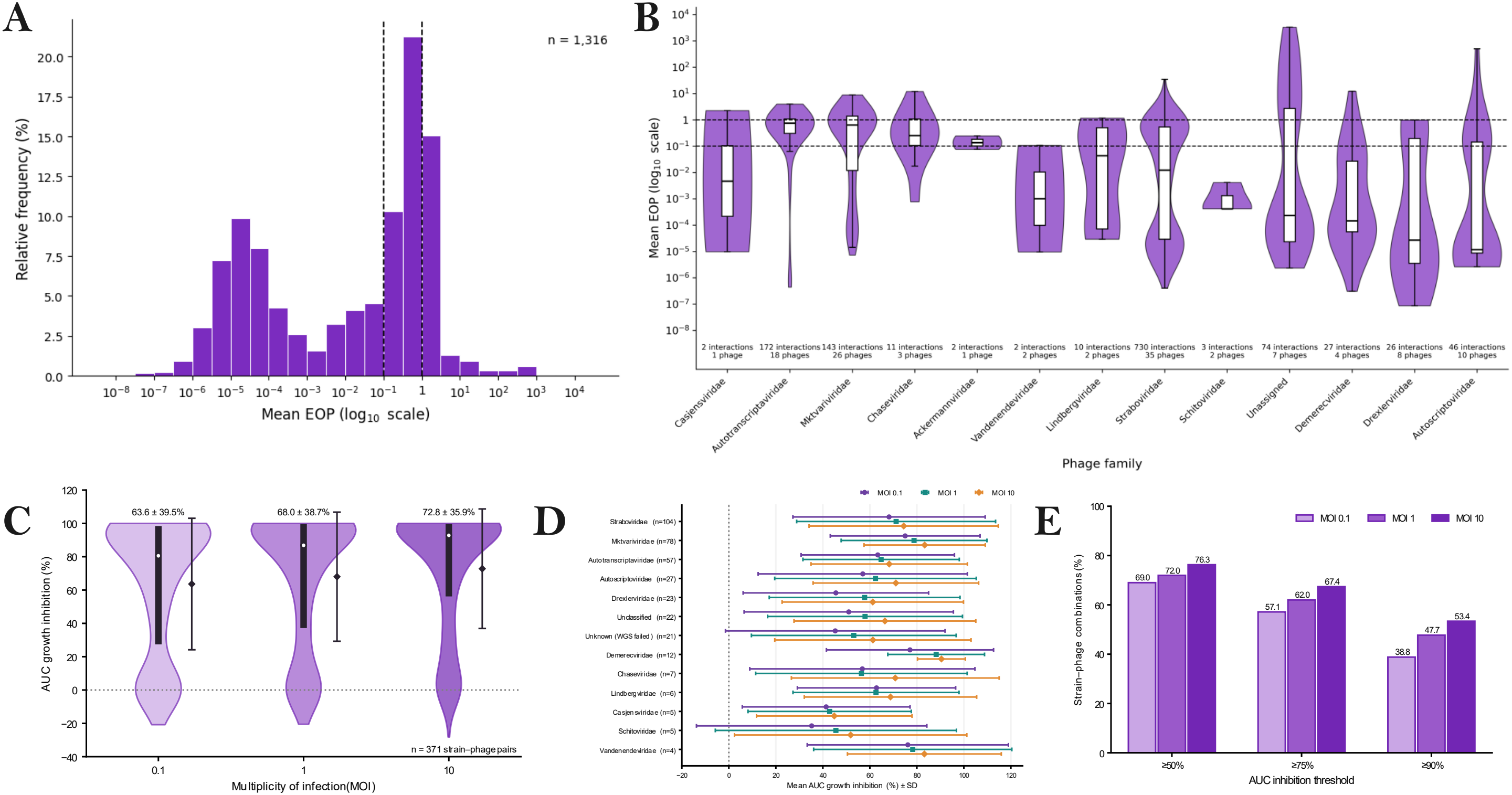
Efficiency of plating and bacterial growth inhibition across the AVIP bacteriophage collection and according to phage taxonomic family. (A) Distribution of mean efficiency of plating (EOP) values among phage–bacterial isolate interactions with detectable plaque formation (EOP > 0). Bars represent the relative frequency of interactions within each EOP interval, with EOP displayed on a log₁₀ scale. (B) Distribution of mean EOP values according to phage taxonomic family. Violin plots represent the distribution of individual phage–isolate interactions, with internal boxplots indicating the median and interquartile range. The number of interactions and independent phages contributing to each family is indicated below each distribution. Phages for which a taxonomic family could not be assigned following whole-genome sequencing are designated Unassigned. In panels A and B, dashed horizontal or vertical lines indicate EOP thresholds of 0.1 and 1, and interactions with EOP = 0 are excluded because values are displayed on a logarithmic scale. (C) Distribution of bacterial growth inhibition across 346 phage–bacterial isolate combinations at multiplicities of infection (MOIs) of 0.1, 1 and 10. Inhibition was calculated as the percentage reduction in the area under the bacterial growth curve (AUC) relative to the corresponding untreated control over 24 h. Boxplots represent the median and interquartile range, with individual observations and mean ± standard deviation (SD) shown. (D) Mean percentage of AUC-based bacterial growth inhibition ± SD according to phage taxonomic family and MOI. The number of phage–bacterial isolate combinations contributing to each taxonomic group is indicated in parentheses. Phages without an assigned family are shown separately from those for which whole-genome sequencing was unsuccessful. (E) Proportion of phage–bacterial isolate combinations achieving at least 50%, 75% or 90% AUC-based growth inhibition at each MOI. Percentages were calculated relative to the 346 combinations evaluated at each MOI.

Comparison of PST and EOP demonstrated that qualitative susceptibility did not necessarily translate into efficient productive infection. Although all isolates included in the analysis exhibited either productive lysis or opaque lysis during PST, 19.3% failed to produce detectable plaques during the EOP assay. Furthermore, productive (P) interactions exhibited significantly higher EOP values than opaque lysis (OL) interactions (Mann–Whitney U test, *P* = 2.0 × 10⁻⁹³), confirming that the two PST phenotypes represent biologically distinct levels of phage activity. These findings highlight the complementary nature of both methodologies, with PST providing a sensitive high-throughput screening approach and EOP offering a quantitative measure of productive infection.

Quantitative infectivity also differed among phage taxonomic groups (Kruskal–Wallis test, *P* = 1.05 × 10⁻³²). Among the major genera, *Kayfunavirus*, *Gaprivervirus*, and *Kuravirus* exhibited the highest median EOP values, whereas *Kanagawavirus*, *Phikmvvirus*, and *Sugarlandvirus* generally produced lower infection efficiencies despite displaying broad host ranges in the PST analysis (Figure 8). Interestingly, the broad host-range profile observed for several *Kanagawavirus* phages did not translate into uniformly high infection efficiency by EOP. Although members of this genus ranked among the highest phages by wLAI and infected multiple bacterial species and lineages, their median EOP values were comparatively low. This suggests that *Kanagawavirus* phages may be capable of initiating infection across a broad host spectrum, but productive replication efficiency varies substantially among susceptible hosts. Thus, broad PST activity does not necessarily indicate highly efficient replication across all infected isolates.

Bacterial growth inhibition was evaluated across 371 phage–bacterial isolate combinations at three MOIs (0.1, 1 and 10). Mean AUC-based growth inhibition increased with MOI, reaching 63.6 ± 39.5%, 68.0 ± 38.7% and 72.8 ± 35.9%, respectively, representing an overall increase of 9.2 percentage points between the lowest and highest MOIs (Figure 8). Considerable variability in inhibitory activity was observed both within and among phage taxonomic families, with the magnitude of improvement at higher MOIs differing across families (Figure 8). The proportion of combinations achieving ≥50% growth inhibition increased from 69.0% at MOI 0.1 to 76.3% at MOI 10, while those achieving ≥75% inhibition increased from 57.1% to 67.4%. A more pronounced increase was observed for combinations achieving ≥90% inhibition, from 38.8% at MOI 0.1 to 47.7% and 53.4% at MOIs of 1 and 10, respectively (Figure 8). Despite the overall improvement in inhibitory activity at higher MOIs, substantial growth inhibition was already observed at the lowest MOI tested.

## Discussion

Studies investigating fly-associated bacteriophages remain relatively scarce, particularly those combining phage isolation with comprehensive genomic characterisation. Nearly a century ago, Shope (1927)^9^ demonstrated bacteriophage activity against four bacterial species in housefly (*Musca domestica*) extracts, providing early evidence of their association with flies. More recently, metagenomic investigations of *Drosophila melanogaster* identified 167 viral metagenome-assembled genomes, predominantly associated with bacteriophages, with predicted hosts including *Pseudomonas*, *Escherichia,* and *Staphylococcus*^10^. Similarly, diverse phage communities have been identified in honeybee gut microbiomes, including infectious phages targeting *Bifidobacterium asteroides*^11^. Beyond insects, extensive bacteriophage diversity has been recovered from environmental reservoirs, particularly sewage and wastewater. Olsen et al. (2020)^12^ isolated 136 *E. coli* phages from Danish wastewater, representing 104 putative species, while Jurczak-Kurek et al. (2016)^13^ recovered 83 phages infecting five bacterial species from urban sewage. Likewise, Essoh et al. (2015)^14^ identified 22 genetically distinct *P. aeruginosa* phages distributed across ten genera from sewage in Côte d’Ivoire. These studies demonstrate the substantial diversity of environmental phages, although their recovery is influenced by the bacterial hosts used for isolation and the extent of genomic characterisation. Our findings extend these observations by identifying 144 culturable bacteriophages spanning 13 families and 34 genera from hospital-associated flies, using a broad panel of clinically relevant Gram-negative bacteria. This extensive taxonomic diversity may reflect both the heterogeneous microbial communities encountered by flies and the diversity of bacterial hosts used for phage isolation, highlighting flies as an underexplored source of genetically diverse bacteriophages.

The identification of genetically related bacteriophages across distinct ecological environments and geographical regions suggests that certain viral lineages have broad environmental and geographical distributions. Although several AVIP phages exhibited high intergenomic similarity to previously described genomes, only 7.2% of the collection reached ≥95% similarity, indicating substantial genomic differentiation from the analysed reference genomes. These findings are consistent with previous studies reporting genetically related bacteriophages across distinct biomes and geographical regions, potentially reflecting dispersal, bacterial host distribution, and ecological filtering^15,16^. The diverse bacterial communities associated with flies may provide opportunities for phage–host interactions and evolutionary diversification, although the extent to which such processes occur within the fly-associated microbiome remains unknown. Notably, Bellas et al. (2020)^17^ demonstrated that closely related bacteriophages recovered from geographically distant glacier-associated aquatic ecosystems can retain conserved core genomic regions while exhibiting variation in flexible gene modules, highlighting how genomic diversification may occur within broadly distributed viral lineages.

Among the diverse bacteriophages recovered from Nigerian flies, a strong association was observed between phage genus and bacterial isolation-host species, although some genera included phages capable of infecting multiple bacterial species. Similarly, Gencay et al. (2019)^18^ demonstrated that phage genus and bacterial receptor usage were major determinants of host-range variation among *Salmonella*-infecting phages. These findings are further supported by Kauffman et al. (2022)^19^, who demonstrated that phage–bacterial infection networks exhibit phylogenetically structured interactions, with infection patterns reflecting the evolutionary relationships of both phages and their bacterial hosts. In the context of increasing antimicrobial resistance, the AVIP collection represents a potentially valuable resource for developing targeted phage-based interventions, encompassing phages with narrow host ranges, including representatives of *Gaprivervirus* and *Kuravirus*, alongside others exhibiting broader infectivity profiles. The occurrence of phages with broader infectivity profiles is consistent with findings by Cazares et al. (2021)^20^, who characterised six closely related environmental bacteriophages capable of infecting bacteria from six different genera. However, substantial variation in efficiency of plating among susceptible hosts demonstrated that broad host range does not necessarily translate into equally efficient productive infection.

Importantly, several AVIP phages exhibited antibacterial activity against multidrug-resistant clinical isolates carrying resistance determinants associated with critically important antibiotics, including last-resort agents, such as *mcr*-like, *bla*_KPC_, *bla*_NDM_, and *bla*_OXA-48-like_ genes. These findings were supported by susceptibility testing against a geographically and genetically diverse bacterial collection, including isolates from the BARNARDS study of neonatal sepsis and maternal carriage in LMICs^21–23^, alongside clinical surveillance collections from Brazil^24,25^ and Laos^26^. By demonstrating activity against bacterial lineages originating from distinct geographical regions and clinical settings, our findings extend beyond locally restricted host-range assessments and highlight the potential of environmentally derived bacteriophages as resources for developing phage-based strategies against multidrug-resistant pathogens. Furthermore, while metagenomic approaches primarily provide sequence-based insights into viral diversity and potential host associations, our culture-based approach enabled the recovery and functional characterisation of viable bacteriophages, providing experimentally validated candidates for further investigation towards therapeutic applications.

Although initially isolated and propagated at 25°C, AVIP phages largely retained infectivity at 37°C, with an overall reduction of 8.3% in observed susceptibility, demonstrating their capacity to infect bacterial hosts at human physiological temperature. The greatest reductions in susceptibility were observed among *Klebsiella* and *Escherichia* isolates, suggesting that temperature-dependent changes in phage–host interactions may vary across bacterial genera. Previous studies have demonstrated that temperature can influence the fitness costs of phage resistance and the evolutionary dynamics of phage–bacteria interactions^27,28^. These effects may involve changes in bacterial physiology and phage–host recognition, as temperature has also been shown to influence phage adsorption, plaque formation, and bacterial susceptibility ^29,30^. Beyond host-range diversity and temperature-dependent infectivity, EOP analyses provided further evidence of the functional potential of the AVIP collection, with 40.5% of the evaluated phage–host interactions exhibiting high plating efficiency. This distinction is particularly relevant for therapeutic phage selection, as positive spot-test results do not necessarily correspond to efficient productive infection. Nevertheless, high EOP alone does not guarantee effective bacterial killing or therapeutic efficacy, highlighting the importance of complementary functional characterisation^31^. These findings are further supported by the bacterial growth inhibition assays, which demonstrated substantial inhibitory activity even at low MOIs. Given the size of the phage collection and the large number of possible phage–bacterial isolate combinations, these assays aimed to provide a broader assessment of inhibitory potential, including interactions characterised by low EOP values or opaque lysis in PSTs. This complementary approach provides a more comprehensive assessment of phage activity beyond that inferred from plaque formation alone.

Several limitations should be considered when interpreting these findings. The culture-dependent isolation approach, restricted to selected Gram-negative bacterial hosts (since only *S. aureus* was present in the host panel), may have underestimated the broader diversity of fly-associated bacteriophages. Furthermore, although the recovery of viable phages from hospital-associated flies highlights their potential ecological significance, the extent to which these phages replicate within flies or contribute to environmental transmission remains unknown. Finally, despite the promising genomic and functional characteristics of the AVIP collection, further investigations are required to establish the safety and efficacy of individual phages for therapeutic applications.

In conclusion, this study reveals substantial taxonomic, genomic and functional diversity among bacteriophages recovered from hospital-associated flies, establishing these insects as an underexplored source of viable phages infecting clinically relevant Gram-negative bacteria. The identification of genetically differentiated phages related to lineages recovered across diverse geographical and ecological environments further expands our understanding of fly-associated phage diversity. Importantly, the recovery of predominantly predicted lytic phages with variable host ranges against bacterial clones associated with AMR dissemination and retained infectivity at physiological temperature provides a valuable resource for future investigations into phage ecology and the development of phage-based antimicrobial strategies.

## Material and Methods

### Flies’ collection and processing

For this study, a total of 1,819 flies circulating within hospital environments were collected between August 2022 and September 2023 from eight hospitals in Nigeria, distributed across six Nigerian states (Federal Capital Territory, Kaduna, Enugu, Kano, Lagos and Sokoto). A detailed description of the collection sites and sampling timeline is provided in Supplemental Table 7. Flies were collected in hospital wards using Sticky Fly Traps (SFTs; Pelsis UK, Fixman, UK) as part of a broader study aimed at characterising flies as vectors of AMR (https://www.ineosoxford.ox.ac.uk/aviar). SFTs were inspected daily, and trapped flies were removed using sterile tweezers and individually transferred into 1.5 mL microcentrifuge tubes. Samples were maintained at 4°C throughout the collection period (approximately 14 days) and subsequently shipped to Oxford under UN3373 conditions for microbiological processing^8^.

In Oxford, individual flies were homogenised in 1 mL sterile saline (0.85% NaCl) for 20 s using a FastPrep-24™ homogeniser (MP Biomedicals). For each hospital, 200 µL aliquots of homogenate from individual flies were pooled into a 50 mL tube to generate hospital-specific fly supernatant pools. Pooled samples were clarified by centrifugation at 5,000 × g for 10 min, followed by filtration through a 0.22 µm membrane. Filtered supernatants were stored at 4 °C until bacteriophage screening.

### Assembly of an Antibiotic-Resistant Bacterial Panel and Phage Screening

Based on the genomic epidemiology of bacterial clones associated with human infections caused by antimicrobial-resistant pathogens, we assembled a panel of 140 previously genomically characterised strains originating from multiple sources and isolated across different countries. To maximise the diversity of bacteriophages isolated, bacterial sequence type (ST) was used as a genomic selection criterion, with up to three isolates included per ST. The collection predominantly comprised Gram-negative pathogens (n = 120), including *Klebsiella* spp. (n = 28), *Leclercia adecarboxylata* (n = 2), *Escherichia coli* (n = 18), *Salmonella enterica* (n = 3), *Enterobacter* complex spp. (n = 23), *Proteus mirabilis* (n = 4), *Citrobacter* spp. (n = 2), *Serratia marcescens* (n = 4), *Acinetobacter* spp. (n = 17), *Pseudomonas aeruginosa* (n = 11), *Stenotrophomonas maltophilia* (n = 3) and *Burkholderia* spp. (n = 5). In addition, 20 *Staphylococcus aureus* isolates were included as the Gram-positive group (Supplemental Table 8).

Bacterial strains were revived from −80 °C frozen stocks by streaking onto UTI ChromoSelect agar plates (Millipore®) and incubating overnight at 37 ± 1 °C. Two well-isolated colonies were then inoculated into Luria–Bertani broth (Miller formulation; Sigma-Aldrich®) and incubated at 37 °C with shaking at 180 rpm until the culture reached an optical density at 600 nm (OD₆₀₀) of 0.25 (approximately 10⁸ cells mL⁻¹). Subsequently, 2 mL of each bacterial culture was mixed with 100 µL of filtered fly supernatant pools and incubated at 25 ± 1 °C for 16–18 h (enrichment step). On the following day, co-cultures were transferred to 1.5 mL microcentrifuge tubes and centrifuged at 10,000 × g for 5 min. The resulting supernatant was diluted 10⁻² in Sodium chloride (SM) buffer [100 mM NaCl, 8 mM MgSO₄·7H₂O, 50 mM Tris-HCl, pH 7.5]. The presence of bacteriophages was assessed by spot testing, whereby 10 µL of the diluted supernatant was pipetted onto the surface of LB agar plates overlaid with the same bacterial host used during the fly supernatant incubation. Agar plates were prepared using the double-layer agar (DLA) method as previously described by Daubie et al. (2022)^32^. Once dried, plates were incubated at 25 °C for 16–20 h.

The appearance of clear inhibition zones at the spotted sites was considered indicative of successful phage amplification. Phages from positive samples were subsequently propagated, titrated, purified, and stored at 4 °C, as described by Martins et al. (2022)^33^. Newly isolated phages were incorporated into the phage library hosted at the University of Oxford and designated using the <u>AVI</u>AR <u>P</u>hages (AVIP) nomenclature, followed by consecutive numerical identifiers corresponding to the order of isolation. An overview of the techniques employed for phage isolation and characterisation is presented in Supplemental Figure 8.

### Whole Genome Sequencing

AVIP phage stock solutions were subjected to genomic DNA extraction using an adapted protocol described by Jakočiūnė and Moodley (2018)^34^. Briefly, 450 µL of phage lysate was treated with RNase (440 µg/mL) and DNase I (0.0022 U/μL), followed by incubation at 37 °C for 2 hours to degrade residual bacterial nucleic acids. The enzymatic reactions were then halted using EDTA (20 mM) for 10 minutes. Subsequently, proteinase K (550 µg/ mL) was added and incubated for a further 2 hours to lyse the phage capsids and release the genomic material. The liberated DNA was purified using the DNeasy Blood & Tissue Kit (Qiagen), following the manufacturer’s protocol^33^. DNA quantification was carried out using a Qubit Flex Fluorometer and dsDNA High Sensitivity Assay Kit (Life Technologies, USA). Long-read sequencing libraries were prepared using Oxford Nanopore Technologies (ONT) Rapid PCR Barcoding (SQK-RPB114-24) or Rapid Barcoding (SQK-RBK114-96) kits and sequenced on R10.4.1 Flongle (FLO-FLG114) or MinION (FLO-MIN114) flow cells using a GridION platform, with sequencing runs configured for 24 or 72 h, respectively. As sequencing was performed throughout the study period, different versions of the MinKNOW software and associated basecalling software were used. Basecalling was performed in real time using super-accurate (SUP) model. Detailed sequencing parameters, software versions and basecalling settings for individual sequencing runs are provided in Supplemental Table 9. If samples failed >2 attempts of in-house sequencing by ONT they were submitted to paired-end short read WGS (300 bp read lengths, v3 chemistry). Libraries were constructed using Nextera XT V2 library preparation kit and sequenced on an Illumina MiSeq (Illumina, USA). The same pipeline of genome assembly was employed for the short read sequenced phages.

### Bioinformatic analysis

Raw Oxford Nanopore Technologies (ONT) sequencing reads were assembled de novo using Flye (v2.9.4-b1799). For samples in which conventional Flye assembly did not yield a satisfactory phage genome, MetaFlye was used to facilitate assembly from potentially heterogeneous sequence data. Resulting assemblies were polished using Medaka (v1.12.1), and putative viral contigs were identified using geNomad (v1.7.6). Genome quality and completeness were subsequently evaluated using CheckV (v1.0.1). Phage genomes were reoriented and annotated using dnaapler (v0.7.0) and Pharokka (v1.7.0), respectively. Annotated genomes were screened for antimicrobial resistance genes (ARGs) using the Comprehensive Antibiotic Resistance Database (CARD) Resistance Gene Identifier (RGI)^35^. Taxonomic classification was initially performed using taxMyPhage (v3.3.6) and TaxaBlast against the International Committee on Taxonomy of Viruses (ICTV) reference taxonomy, with assignments further evaluated using INPHARED^36^. Phage lifestyle was assessed using BACPHLIP (v0.9.6), PhaTYP (PhaBOX2), Graphage (v0.1.1), DeePhage (v1.0), and PhageLeads^37^. Predictions were considered collectively, with discordant classifications further evaluated by screening Pharokka annotations for canonical lysogeny-associated genes, including integrases, excisionases, repressors, antirepressors, and partitioning proteins.

To assess nucleotide similarity between the 138 AVIP phages and publicly available genomes, 35,043 complete bacteriophage genome sequences were retrieved from NCBI using NCBI Datasets (v18.39.0). Genomes were compared using BLAST+ (v2.17.0), initially employing MegaBLAST (E-value ≤ 10⁻¹⁰), followed by a more sensitive BLASTn search (E-value ≤ 10⁻⁵) for 11 phages showing limited nucleotide similarity. Reference genomes were selected based on nucleotide identity and bidirectional alignment coverage, retaining up to five references per AVIP genome (≥80% identity and ≥70% coverage), with the highest-ranked match retained irrespective of these thresholds. The resulting 278 unique reference genomes were compared with the AVIP collection using VIRIDIC to calculate genome-wide intergenomic nucleotide similarities.

Phylogenomic relationships were investigated using two complementary approaches. First, proteome-based relationships among AVIP phages were inferred using VIPTree, based on genome-wide translated sequence similarities calculated using tBLASTx. Second, phylogenomic relationships within the family *Straboviridae* were reconstructed using OrthoFinder v2.5.5^38^, using protein sequences predicted from annotated phage genomes. This analysis included 119 phage genomes, comprising 36 AVIP *Straboviridae* phages, 82 closely related reference genomes retrieved from NCBI and AVIP224 as an outgroup. Predicted proteins were clustered into orthogroups for species-tree inference and comparative genomic analyses. Orthogroup presence-absence patterns were further examined to characterise core, near-core and accessory gene repertoires and identify orthogroups associated with individual taxonomic lineages. Both phylogenomic trees were visualised and annotated using Interactive Tree of Life (iTOL v7.6.1). Pairwise intergenomic similarities and genome-based clustering were additionally assessed using VIRIDIC^40^ to support the evaluation of taxonomic relationships at the species and genus levels.

### Transmission Electron Microscopy

Based on WGS, derived taxonomic assignments, a subset of phages (n = 48) representative of all families, subfamilies, and species identified in this study was selected for morphological characterisation by transmission electron microscopy. Phage particles were concentrated and purified using a polyethylene glycol (PEG) precipitation method^41^. Briefly, 10 mL of a 30% (w/v) PEG-8000/3 M NaCl solution was added to 20 mL of phage suspension, mixed thoroughly, and incubated at 4 °C for 16 h. Following incubation, samples were centrifuged at 10,000 × g at 4 °C for 1 h, after which the supernatant was discarded, and the resulting translucent pellet resuspended in 200 µL of SM buffer. To remove residual PEG, the resuspended phage preparation was extracted with an equal volume of chloroform (PA grade), centrifuged at 4,000 × g for 10 min, and the clarified aqueous phase transferred to fresh tubes.

Aliquots (10 µL) of the phage preparations were applied to Parafilm®, and virus particles were adsorbed onto 300-mesh Formvar/carbon-coated copper grids by floating the grids on the droplets. Adsorbed particles were negatively stained with 2% (w/v) uranyl acetate for 10 seconds and air-dried at room temperature. Electron micrographs were acquired using a JEM-1400 transmission electron microscope operated at 120 kV. Images were captured using the Digital Micrograph acquisition system and analysed with Fiji software^42^.

### Determination of phage host range

The host range of phages isolated in this study was assessed using a spot test in conjunction with the DLA method. Phage suspensions were diluted in SM buffer to a final concentration of 1–2 × 10⁷ plaque-forming units (PFU) mL⁻¹, and 2 µL aliquots were spotted onto the surface of agar plates overlaid with the bacterial strains under investigation. Spots were allowed to air-dry prior to incubation. All assays were performed in duplicate, and plates were incubated at both 25 ± 1 °C and 37 ± 1 °C.

The bacterial panel comprised 279 isolates, distinct from those used for phage isolation, originating from human and animal reservoirs. This collection included *E. coli* (n = 89), *Citrobacter* spp. (n = 10), *K. pneumoniae* (n = 50), *L. adecarboxylata* (n = 3), *Enterobacter* spp. (n = 66), *A. baumannii* (n = 8), *P. aeruginosa* (n = 26), *Providencia* spp. (n = 8), and *P. mirabilis* (n = 10). The bacterial panel was deliberately assembled to maximize sequence type diversity across clinically relevant species, enabling evaluation of phage activity against genetically diverse bacterial lineages rather than reflecting the epidemiological distribution of circulating clones.

To quantitatively compare the lytic activity of the AVIP phage collection, results from the phage susceptibility testing (PST) performed at 25 ± 1°C were converted into a weighted numerical scoring system. Each phage-bacterium interaction was assigned a score of 2 for productive infection (P), 1 for opaque lysis (OL), and 0 for non-susceptible isolates (N). Productive infections were weighted twice as much as opaque lysis reactions to distinguish clear lytic activity from weaker or less definitive interactions while retaining partial susceptibility within the quantitative analysis.

The Weighted Lytic Activity Index (wLAI) for each phage was defined as: wLAI = (2 × P) + (1 × OL), where P represents the total number of productive infections and OL the total number of opaque lysis reactions observed across all bacterial isolates.

To account for differences in the total number of bacterial isolates tested, a normalised Weighted Lytic Activity Index (nwLAI) was calculated by dividing the wLAI by the maximum theoretical score: nwLAI = wLAI / (2 × N), where N corresponds to the total number of bacterial isolates included in the PST panel (279 isolates in this study). The nwLAI ranges from 0 to 1, with higher values indicating broader lytic activity across the complete bacterial panel.

Because many phages exhibited a restricted host spectrum and infected only particular bacterial species, a species-adjusted Weighted Lytic Activity Index (sawLAI) was also calculated: sawLAI = wLAI / (2 × Ne), where Ne represents the total number of bacterial isolates belonging only to bacterial species susceptible to a given phage. For example, if a phage infected only *E. coli*, the denominator corresponded to the total number of *E. coli* isolates included in the bacterial panel. Likewise, phages infecting multiple bacterial species were normalised according to the combined number of isolates belonging to all susceptible species. This normalisation provides a measure of lytic activity within the susceptible host spectrum while minimising bias introduced by unequal representation of bacterial species in the PST panel.

The wLAI, nwLAI and sawLAI values were subsequently integrated with phage taxonomic classifications derived from whole-genome sequencing to compare lytic activity among ICTV families and genera. For each taxonomic group, descriptive statistics including the mean, median, standard deviation, minimum and maximum wLAI values were calculated. Phages were also ranked according to their wLAI to identify the broadest and narrowest lytic activity profiles within the AVIP collection.

### Efficiency of plating (EOP)

The efficiency of plating (EOP) was determined for strains previously classified as susceptible in the phage susceptibility assays. Ten microlitres of serially diluted phage suspensions (10¹ to 10⁸ PFU mL⁻¹) were spotted onto the surface of agar plates seeded with the respective susceptible strains. Experiments were conducted in biological triplicate. EOP was calculated as the ratio of the number of plaques formed on each test strain to the number obtained on the original propagating host.

### Phage Inhibition studies

Bacterial growth inhibition assays were performed to quantitatively assess the antibacterial activity of AVIP phages against their respective propagation hosts and up to two additional bacterial strains selected according to their efficiency-of-plating (EOP) profiles, representing high and low EOP values where possible. Bacterial strains were streaked onto MacConkey agar and incubated overnight at 37 ± 1°C. Subsequently, bacterial suspensions were prepared from isolated colonies and adjusted to 0.5 McFarland before being diluted 1:100 in Luria–Bertani (LB) broth to obtain approximately 1–2 × 10⁶ CFU mL⁻¹. Phage–bacterium mixtures were prepared in 384-well microplates by combining 25 µL of bacterial suspension with 25 µL of phage suspension to achieve final multiplicities of infection (MOIs) of 0.1, 1 and 10. Bacterial growth was monitored by measuring optical density at 600 nm (OD₆₀₀) every 30 min over 24 h using a CLARIOstar Plus microplate reader (BMG LABTECH, USA), with incubation at 25 ± 1°C and orbital shaking at 200 rpm between measurements. Assays were performed using technical replicates, and bacterial growth inhibition was quantified by calculating the area under the growth curve (AUC) relative to phage-free bacterial controls.

### Statistical analysis

Descriptive statistics were used to summarise phage susceptibility, bacterial host-range breadth, efficiency of plating (EOP) and AUC-based bacterial growth inhibition. Spearman’s rank correlation coefficient (ρ) was used to assess the association between bacterial species host-range breadth and the weighted lytic activity index (wLAI). For EOP analyses, reference-host records were excluded, and EOP values were log₁₀-transformed following the addition of a pseudocount of 10⁻⁸ to accommodate zero values. Differences in EOP between phage–host interactions classified as productive (P) or opaque lysis (OL) during phage susceptibility testing were assessed using the Mann–Whitney U test. Differences in EOP across phage taxonomic groups were assessed using the Kruskal–Wallis test, restricting the analysis to groups represented by at least three bacteriophages and 20 tested phage–host interactions. The association between bacterial species host-range breadth and wLAI was assessed using a two-sided Spearman’s rank correlation test with asymptotic P-value estimation. The relationship was visualised using locally estimated scatterplot smoothing (LOESS), with a 95% confidence interval, implemented in the ggplot2 package in R.

## Author contributions

W.M.B.S.M. and K.S. conceived and designed the study. C.A., K.I., O. Oboh., S.A., A.A., Y.M., J.A., I.N., N.P., O. Oduyebo, K.A.O., A.I., A.M.I., and Z.T. coordinated the sampling strategy and research activities in Nigeria. C.O.R., K.C., T.I., S.P.B., E.P., M.L., and T.B. contributed to sample collection and processing. W.M.B.S.M. and C.O.R., performed bacteriophage isolation, purification and amplification. W.M.B.S.M. and C.O.R. conducted phage susceptibility testing, efficiency-of-plating assays and bacterial growth inhibition experiments. W.M.B.S.M. performed transmission electron microscopy and morphological characterisation. C.O.R., C.F., K.S., K.C. and A.K.L. performed genome sequencing, assembly and annotation. W.M.B.S.M., G.J., and A.K.L. conducted comparative genomic, phylogenomic and bioinformatic analyses. W.M.B.S.M. performed statistical analyses, curated the data and prepared the figures. R.F., Y.Z., and T.W. contributed bacterial isolates and other research resources. K.S., and T.W. supervised the study and secured funding. W.M.B.S.M. drafted the manuscript. All authors contributed to manuscript revision and approved the final version.

## Acknowledgements

We thank all participating hospitals and members of the Nigeria-AVIAR group (listed in the Supplementary Information) for their valuable contributions to this study. We acknowledge the support of the Ineos Oxford Institute for Antimicrobial Research and the use of the University of Oxford Advanced Research Computing (ARC) facility in carrying out this work. We also thank Dr Dann Turner for his guidance on bioinformatic tools for bacteriophage taxonomy and Prof. Owen Brad Spiller for providing access to Illumina sequencing facilities at Cardiff University.

## Data availability

The bacteriophage genome sequences generated in this study have been submitted to NCBI GenBank under BioProject accession PRJNA1560932, with individual genome accession numbers pending assignment and sequence data are available from the corresponding author upon request for peer review.

## References

1. Zünd, M., Dunham, S. J. B., Rothman, J. A. & Whiteson, K. L. What lies beneath? Taking the plunge into the murky waters of phage biology. mSystems 8, e00807–22 (2023).

2. Castledine, M. & Buckling, A. Critically evaluating the relative importance of phage in shaping microbial community composition. Trends Microbiol. 32, 957–969 (2024).

3. Sinclair, H. A. et al. Phage therapy: from basic biology to clinical application. Nat. Rev. Microbiol. 10.1038/s41579-026-01352-5 (2026).

4. Onwugamba, F. C. et al. The role of ‘filth flies’ in the spread of antimicrobial resistance. Travel Med. Infect. Dis. 22, 8–17 (2018).

5. Yang, Q. E. et al. Environmental dissemination of *mcr-1* positive Enterobacteriaceae by *Chrysomya* spp. (common blowfly): an increasing public health risk. Environ. Int. 122, 281–290 (2019).

6. Hassan, B. et al. A role for arthropods as vectors of multidrug-resistant Enterobacterales in surgical site infections from South Asia. Nat. Microbiol. 6, 1259–1270 (2021).

7. Gan, D. et al. Housefly gut microbiomes as a reservoir and facilitator for the spread of antibiotic resistance. ISME J. 18, wrae128 (2024).

8. Cook, K. et al. Flies as carriers of antimicrobial resistant (AMR) bacteria in Nigerian hospitals: a workflow for surveillance of AMR bacteria carried by arthropod pests in hospital settings. Environ. Int. 196, 109294 (2025).

9. Shope, R. E. Bacteriophage isolated from the common house fly (*Musca domestica*). J. Exp. Med. 45, 1037–1044 (1927).

10. Ansari, M. H., Staubach, F., Alacatli, N. & Obbard, D. J. A diverse gut virome in natural populations of *Drosophila melanogaster*. *Anim*. Microbiome 8, 80 (2026).

11. Bonilla-Rosso, G., Steiner, T., Wichmann, F., Bexkens, E. & Engel, P. Honey bees harbor a diverse gut virome engaging in nested strain-level interactions with the microbiota. Proc. Natl Acad. Sci. USA 117, 7355–7362 (2020).

12. Olsen, N. S., Hendriksen, N. B., Hansen, L. H. & Kot, W. A new high-throughput screening method for phages: enabling crude isolation and fast identification of diverse phages with therapeutic potential. Phage 1, 137–148 (2020).

13. Jurczak-Kurek, A. et al. Biodiversity of bacteriophages: morphological and biological properties of a large group of phages isolated from urban sewage. Sci. Rep. 6, 34338 (2016).

14. Essoh, C. et al. Investigation of a large collection of *Pseudomonas aeruginosa* bacteriophages collected from a single environmental source in Abidjan, Côte d’Ivoire. PLoS ONE 10, e0130548 (2015).

15. Breitbart, M. et al. Diversity and population structure of a near-shore marine-sediment viral community. Proc. R. Soc. Lond. B Biol. Sci. 271, 565–574 (2004).

16. Ramos-Barbero, M. D. et al. Characterization of crAss-like phage isolates highlights Crassvirales genetic heterogeneity and worldwide distribution. Nat. Commun. 14, 4295 (2023).

17. Bellas, C. M., Schroeder, D. C., Edwards, A., Barker, G. & Anesio, A. M. Flexible genes establish widespread bacteriophage pan-genomes in cryoconite hole ecosystems. Nat. Commun. 11, 4403 (2020).

18. Gencay, Y. E., Gambino, M., Prüssing, T. F. & Brøndsted, L. The genera of bacteriophages and their receptors are the major determinants of host range. Environ. Microbiol. 21, 2095–2111 (2019).

19. Kauffman, K. M. et al. Resolving the structure of phage–bacteria interactions in the context of natural diversity. Nat. Commun. 13, 372 (2022).

20. Cazares, D. et al. A novel group of promiscuous podophages infecting diverse Gammaproteobacteria from river communities exhibits dynamic intergenus host adaptation. mSystems 6, e00773–20 (2021).

21. Sands, K. et al. Characterization of antimicrobial-resistant Gram-negative bacteria that cause neonatal sepsis in seven low- and middle-income countries. Nat. Microbiol. 6, 512–523 (2021).

22. Sands, K. etal. CharacterisationofStaphylococci species from neonatal blood cultures in low- and middle-income countries. BMC Infect. Dis. 22, 593 (2022).

23. Carvalho, M. J. et al. Antibiotic resistance genes in the gut microbiota of mothers and linked neonates with or without sepsis from low- and middle-income countries. Nat. Microbiol. 7, 1337–1347 (2022).

24. Andrey, D. O., et al. An emerging clone, *Klebsiella pneumoniae* carbapenemase 2-producing *K. pneumoniae* sequence type 16, associated with high mortality rates in a CC258-endemic setting. Clin. Infect. Dis. 71, e141–e150 (2020).

25. Martins, W. M. B. S. et al. Silent circulation of BKC-1-producing *Klebsiella pneumoniae* ST442: molecular and clinical characterization of an early and unreported outbreak. Int. J. Antimicrob. Agents 59, 106568 (2022).

26. Zhou, Y. et al. A One-Health sampling strategy to explore the dissemination and relationship between colistin resistance in human, animal, and environmental sectors in Laos. Engineering 15, 45–56 (2022).

27. Quance, M. A. & Travisano, M. Effects of temperature on the fitness cost of resistance to bacteriophage T4 in *Escherichia coli*. Evolution 63, 1406–1416 (2009).

28. Padfield, D., Castledine, M. & Buckling, A. Temperature-dependent changes to host-parasite interactions alter the thermal performance of a bacterial host. ISME J. 14, 389–398 (2020).

29. Seeley, N. D. & Primrose, S. B. The isolation of bacteriophages from the environment. J. Appl. Bacteriol. 53, 1–17 (1982).

30. Tokman, J. I., Kent, D. J., Wiedmann, M. & Denes, T. Temperature significantly affects the plaquing and adsorption efficiencies of *Listeria* phages. Front. Microbiol. 7, 631 (2016).

31. Khan Mirzaei, M. & Nilsson, A. S. Isolation of phages for phage therapy: a comparison of spot tests and efficiency of plating analyses for determination of host range and efficacy. PLoS ONE 10, e0118557 (2015).

32. Daubie, V. et al. Determination of phage susceptibility as a clinical diagnostic tool: a routine perspective. Front. Cell. Infect. Microbiol. 12, 1000721 (2022).

33. Martins, W. M. B. S. et al. Diversity of lytic bacteriophages against XDR *Klebsiella pneumoniae* sequence type 16 recovered from sewage samples in different parts of the world. Sci. Total Environ. 839, 156074 (2022).

34. Jakočiūnė, D. & Moodley, A. A rapid bacteriophage DNA extraction method. Methods Protoc. 1, 27 (2018).

35. Alcock, B. P., et al. CARD 2023: expanded curation, support for machine learning, and resistome prediction at the Comprehensive Antibiotic Resistance Database. Nucleic Acids Res. 51, D690–D699 (2023).

36. Cook, R. et al. INfrastructure for a PHAge REference Database: identification of large-scale biases in the current collection of cultured phage genomes. Phage 2, 214–223 (2021).

37. Yukgehnaish, K. et al. PhageLeads: rapid assessment of phage therapeutic suitability using an ensemble machine learning approach. Viruses 14, 342 (2022).

38. Emms, D. M. & Kelly, S. OrthoFinder: phylogenetic orthology inference for comparative genomics. Genome Biol. 20, 238 (2019).

40. Moraru, C., Varsani, A. & Kropinski, A. M. VIRIDIC—a novel tool to calculate the intergenomic similarities of prokaryote-infecting viruses. Viruses 12, 1268 (2020).

41. Yamamoto, K. R., Alberts, B. M., Benzinger, R., Lawhorne, L. & Treiber, G. Rapid bacteriophage sedimentation in the presence of polyethylene glycol and its application to large-scale virus purification. Virology 40, 734–744 (1970).

42. Schindelin, J. et al. Fiji: an open-source platform for biological-image analysis. Nat. Methods 9, 676–682 (2012).

