## Supplemental Material for "Synanthropic Flies as an Underexplored Reservoir of Lytic Bacteriophages Targeting Antibiotic-Resistant Bacteria"

**Nigeria-AVIAR Study Group**

The Nigeria-AVIAR Study Group comprises researchers and clinical collaborators from participating Nigerian institutions who contributed to the coordination, sample collection and implementation of the AVIAR study.

The complete membership of the Nigeria-AVIAR Study Group is provided below, organised by participating institution. Eight members are also individually named authors of the manuscript.

Ahmadu Bello University and associated institutions, Kaduna State

Seniyat Larai Afegbua

Abdurrasul Ibrahim

Zainab Tanko

National Hospital Abuja, Federal Capital Territory

Kenneth Iregbu

Nubwa Medugu

Pindar Gadzama

Oghenetega Mudiaga Agbomedarho

Tobechi Akujobi

University of Nigeria Teaching Hospital, Enugu State

Nwafia Ifeyinwa Nkeiruka

Nwachukwu Paul Tochukwu

Emeribe Shedrack Chikezie

Somtochukwu Nwafia

Lagos Island Maternity Hospital, Lagos State

Sofia Danjuma

Aminu Kano Teaching Hospital, Kano State

Aliyu Aminu

Abdulrazak M Idris

Abubakar Gwarzo

Salisu Inuwa

Usmanu Danfodiyo University Teaching Hospital, Sokoto State

Yahaya Mohammed

Jibril Abubakar

Abdulmalik Abdussalam

Mathew Habilla

Bello Abubakar Gwandu

Salma Muhammad Galalain

Lagos University Teaching Hospital and College of Medicine, University of Lagos, Lagos State

Oyin Oduyebo

Kafilat A.Oginni

Osuagwu Chioma Stella

Massey Street Children's Hospital, Lagos State

Aisha Mustapha

**Supplemental Figure 1.** Distribution of bacteriophages isolated from hospital-associated flies according to their bacterial isolation hosts. The doughnut chart illustrates the distribution of 149 bacteriophages recovered from hospital-associated flies in Nigeria, categorised according to the bacterial species or genera used for phage isolation. Each colour represents a bacterial host group, with segment sizes proportional to the number of phages recovered. The largest numbers of phages were isolated using *E. coli* (n = 56), *Enterobacter* spp. (n = 42), *Klebsiella* spp. (n = 25) and *Pseudomonas* *aeruginosa* (n = 12). Smaller numbers were recovered using *Proteus mirabilis*, *Leclercia adecarboxylata*, *Salmonella enterica*, *Acinetobacter baumannii*, *Citrobacter freundii* and *Serratia marcescens* as isolation hosts.

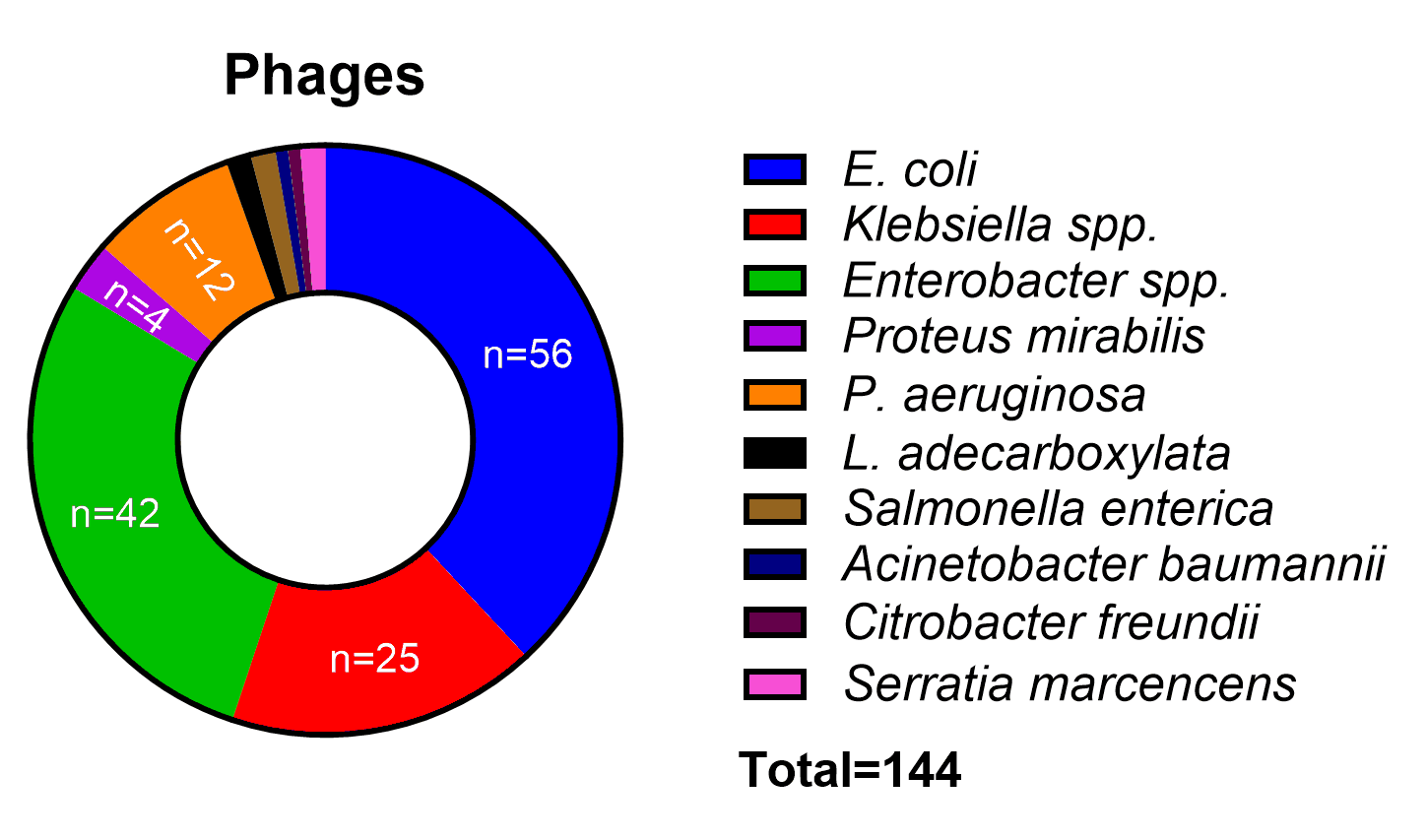

**Supplemental Figure 2.** Heatmap showing lifecycle predictions for 138 AVIP bacteriophages using DeePhage, PhageLeads, BACPHLIP, Graphage and PhaTYP. Green and orange indicate predicted lytic and lysogenic lifecycles, respectively. Phages are grouped by viral family and prediction agreement, with individual AVIP identifiers displayed alongside the heatmap. The coloured annotation strip indicates viral family, while horizontal bars on the right represent the number of platforms predicting a lysogenic lifecycle for each phage (0–5). Predictions are computational and do not constitute experimental confirmation of lifecycle.

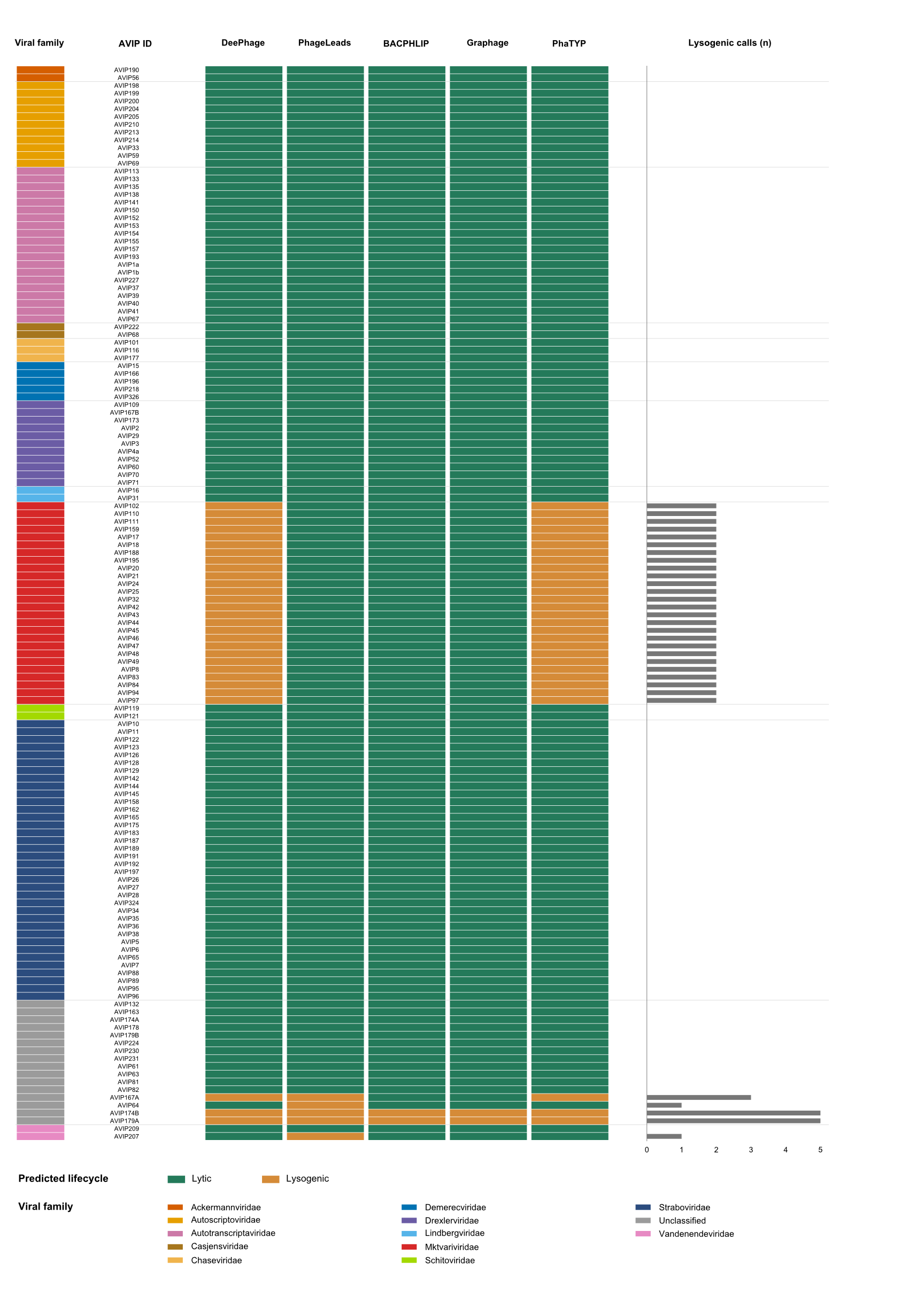

**Supplemental Figure 3.** Genomic similarity network comparing 138 AVIP bacteriophages isolated from hospital-associated flies in Nigeria with 236 NCBI reference phages. Pairwise intergenomic similarities were calculated using VIRIDIC and visualised in Cytoscape. Red triangles represent AVIP phages, while circles represent NCBI phages, coloured according to their reported isolation geographical regions. Edges indicate positive intergenomic similarity values, with greater opacity representing higher genomic similarity.

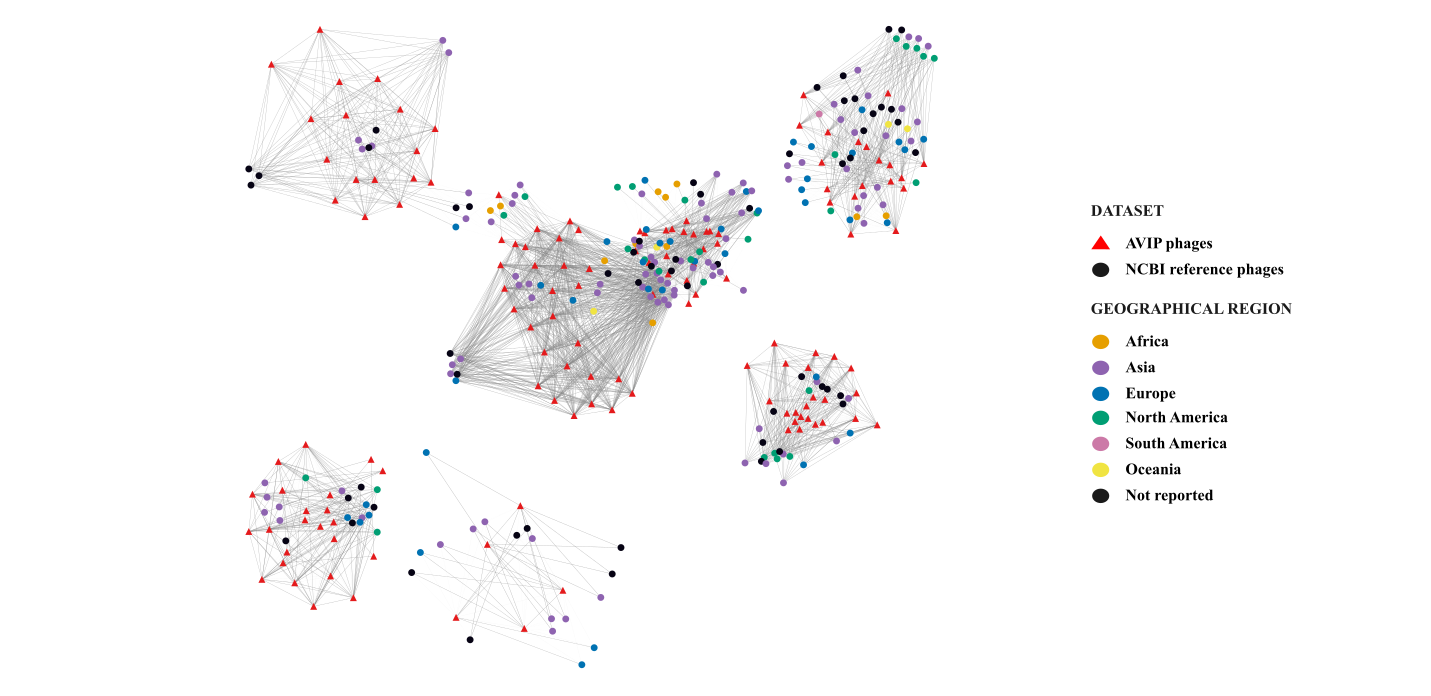

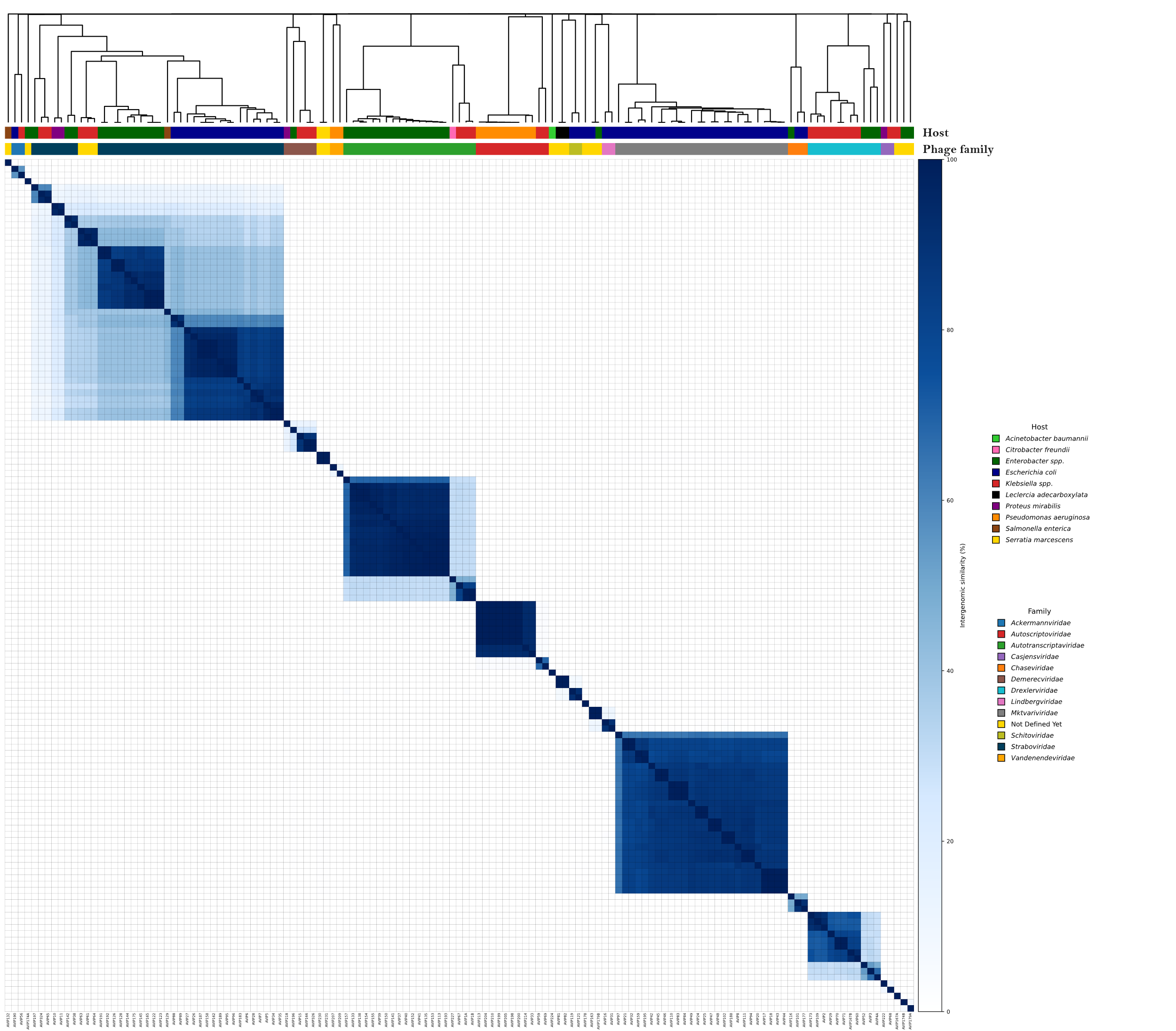

**Supplemental Figure 4.** Intergenomic similarity and genomic clustering of the AVIP bacteriophage collection. Pairwise whole-genome similarities among sequenced AVIP bacteriophages were calculated using VIRIDIC and visualised as a hierarchically clustered heatmap. Each row and column represents an individual phage, with cell colour indicating the percentage of intergenomic similarity according to the scale shown on the right; darker blue indicates greater genomic similarity, whereas white indicates little or no detectable similarity. The dendrogram represents hierarchical clustering based on the intergenomic similarity profiles. Annotation bars above the heatmap indicate the bacterial host used for phage isolation and the corresponding phage family, with colours defined in the accompanying keys. Distinct high-similarity blocks illustrate the genomic clustering of related phages, while the limited similarity between many clusters highlights the extensive genomic diversity represented within the fly-associated phage collection.

**Supplemental Figure 5.** Transmission electron micrographs of bacteriophages representing putative novel taxonomic groups. Representative transmission electron microscopy (TEM) images of eight AVIP bacteriophages assigned to putative novel taxonomic groups. Scale bars are indicated in each micrograph.

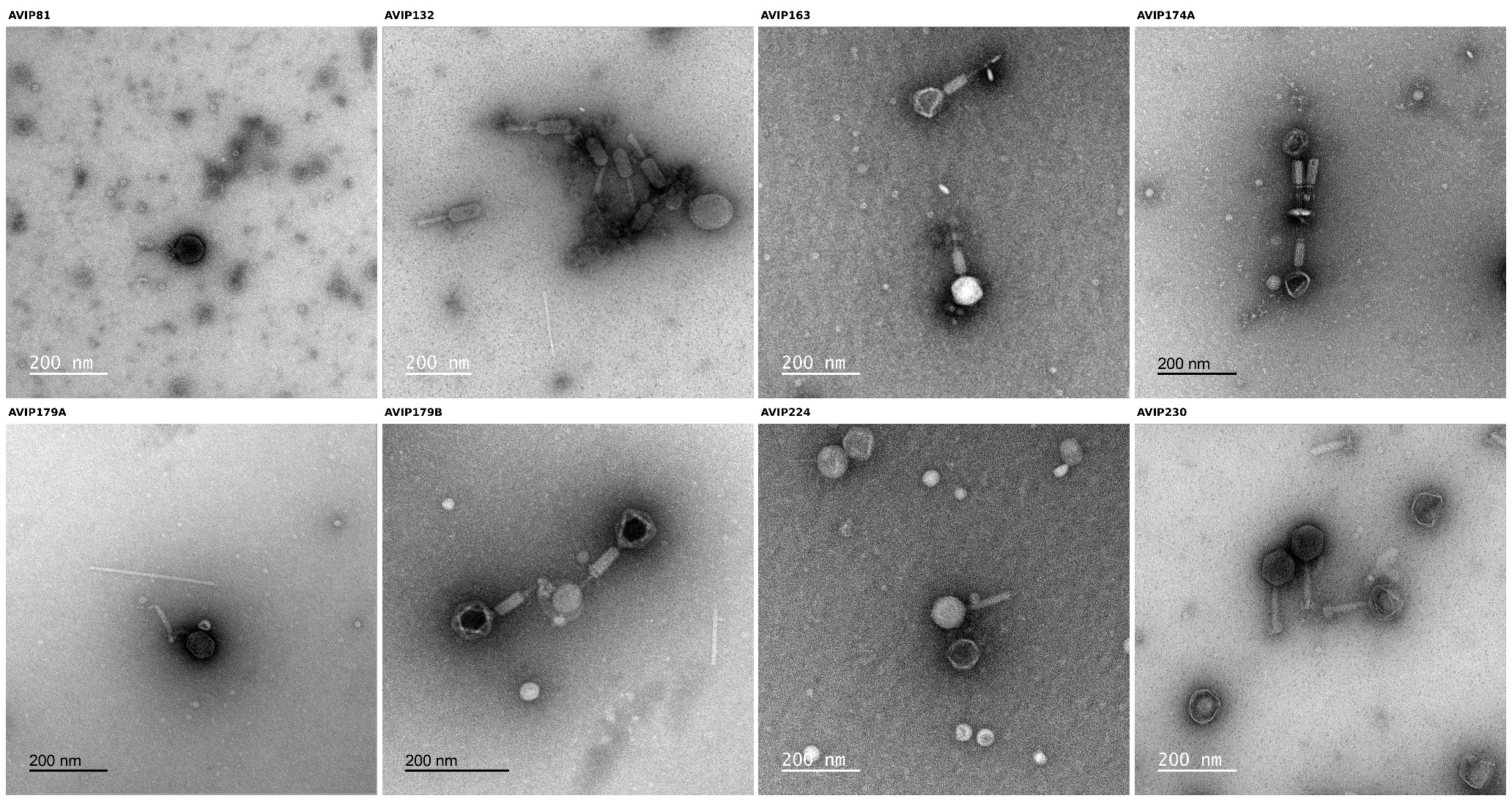

**Supplemental Figure 6.** Phage susceptibility profiles of AVIP bacteriophages at 37°C. Heatmap showing the susceptibility of bacterial isolates to AVIP bacteriophages tested at 37°C. Each cell represents an individual phage–bacterium interaction, classified as productive infection (P, dark blue), opaque lysis (OL, light blue) or no susceptibility (N, white). Bacterial isolates are grouped by species, while bacteriophages are organised according to their taxonomic family and genus. The coloured annotation bar indicates viral family assignments.

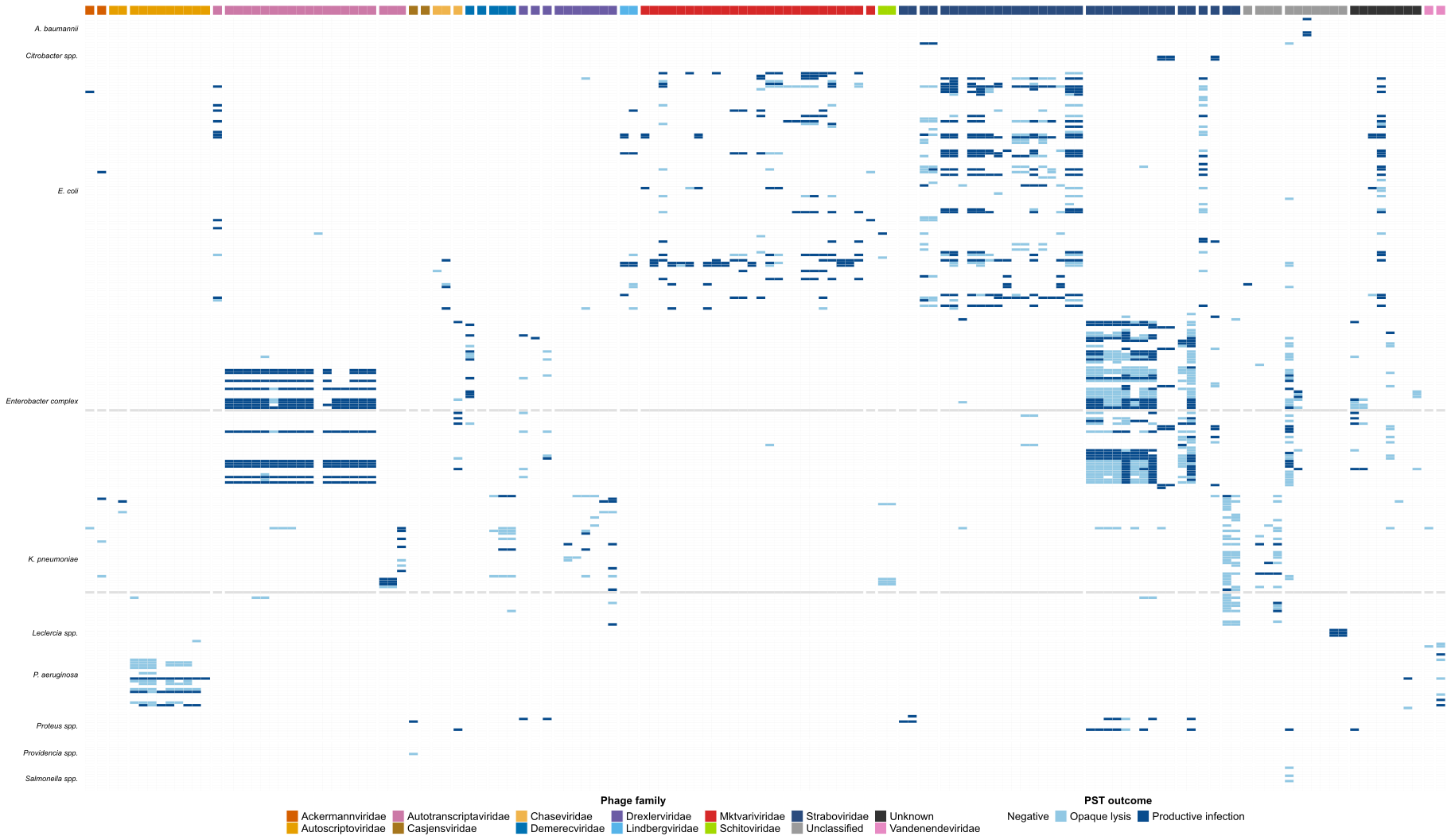

**Supplemental Figure 7.** Phage inhibition curves analysed during this study.

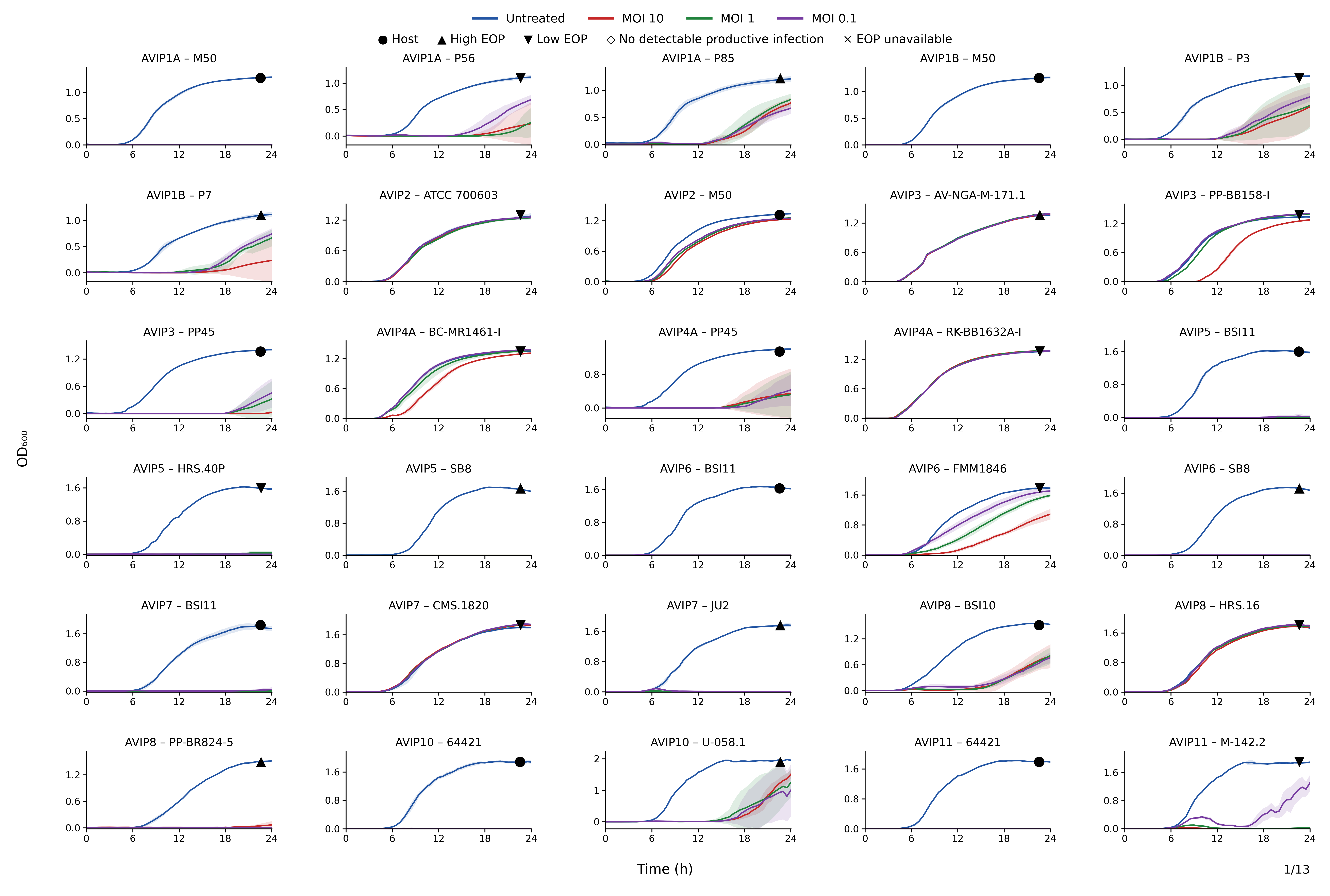

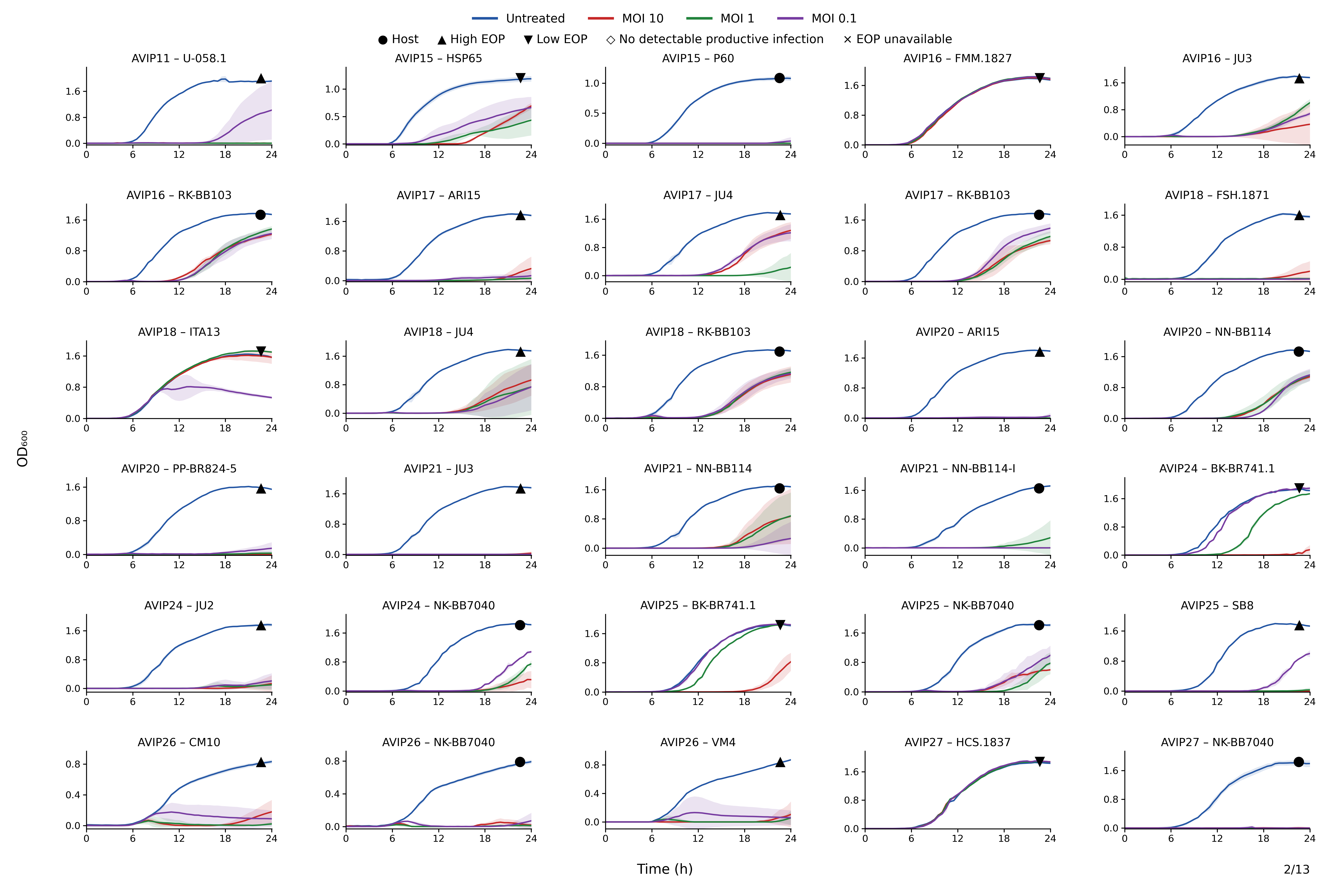

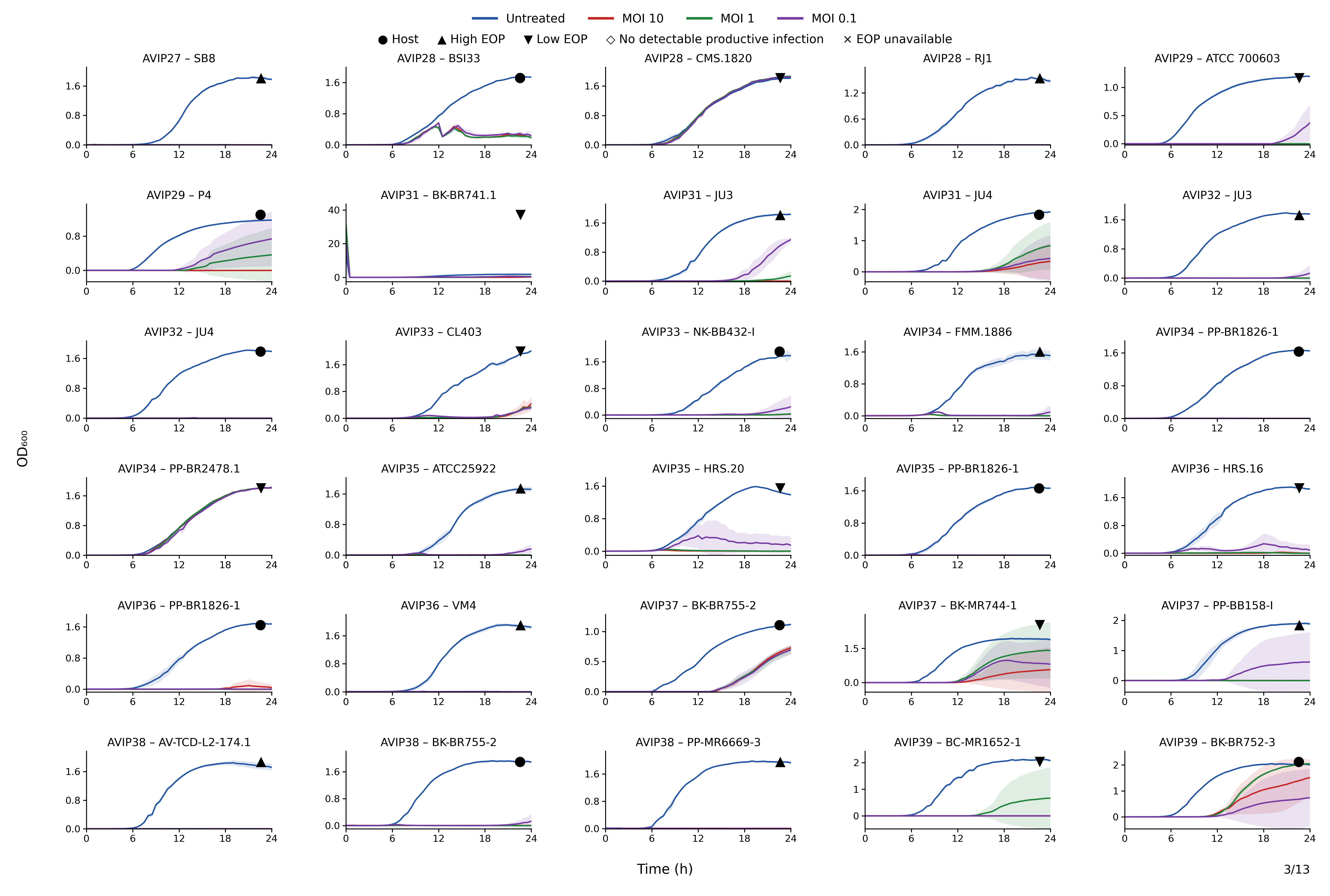

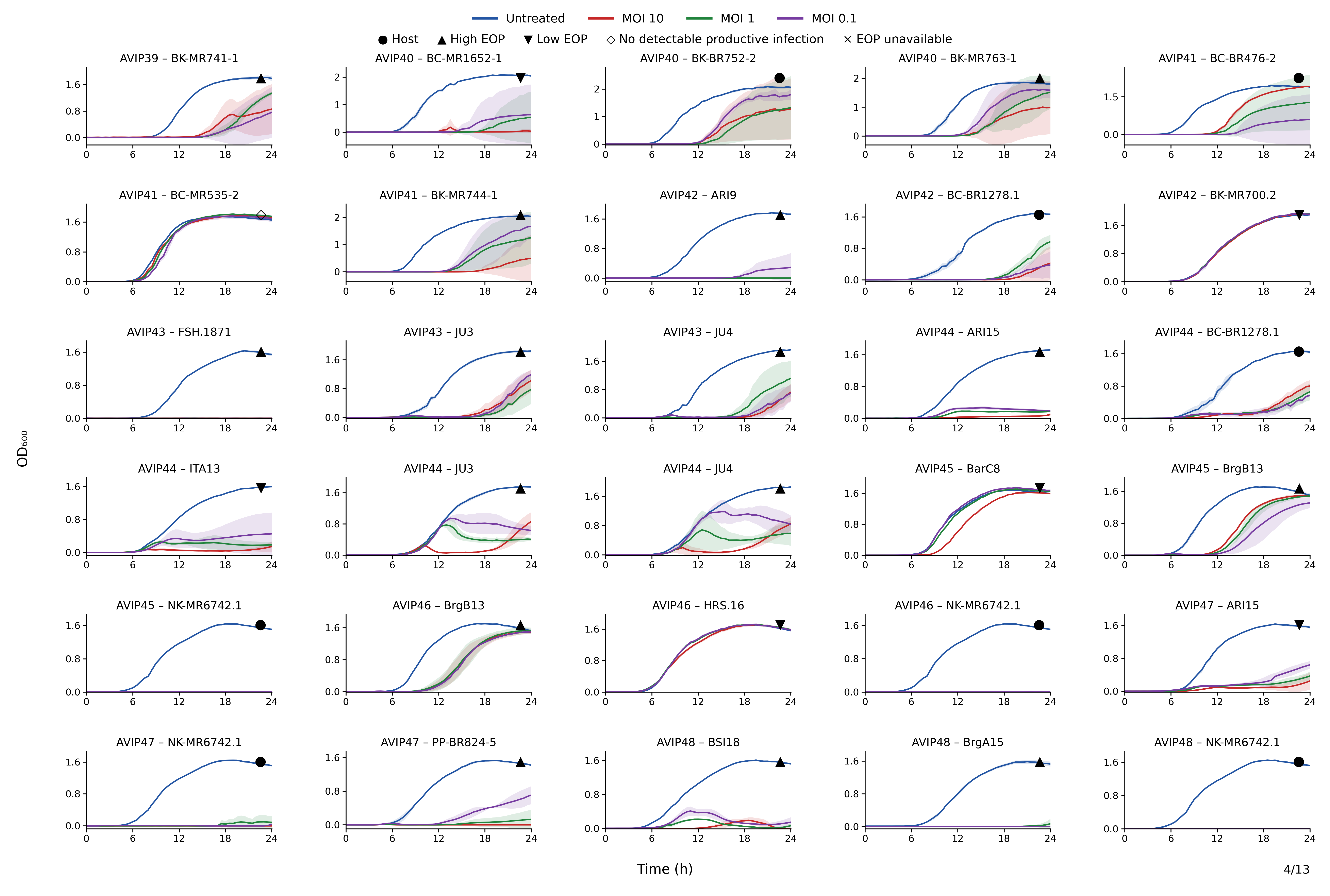

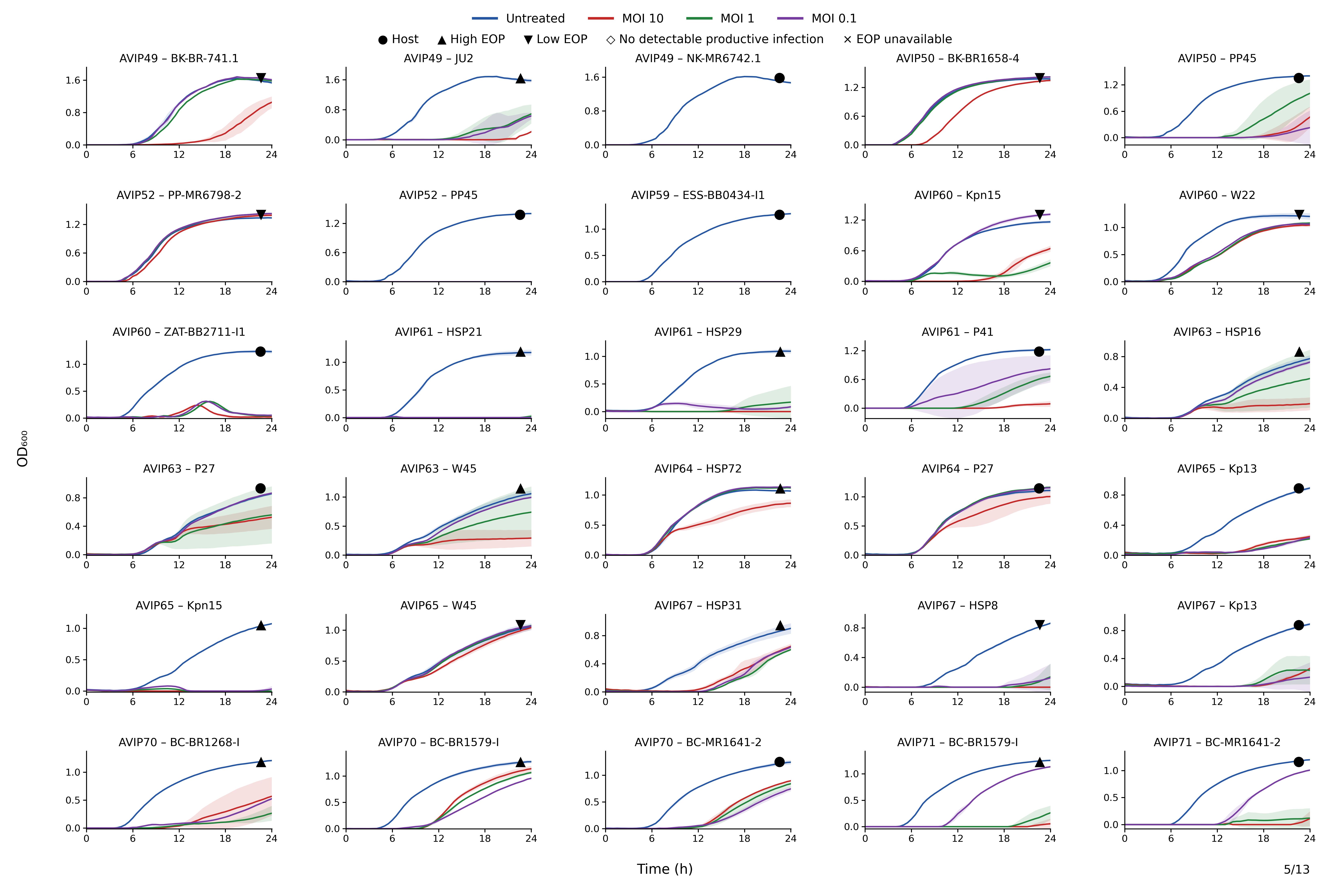

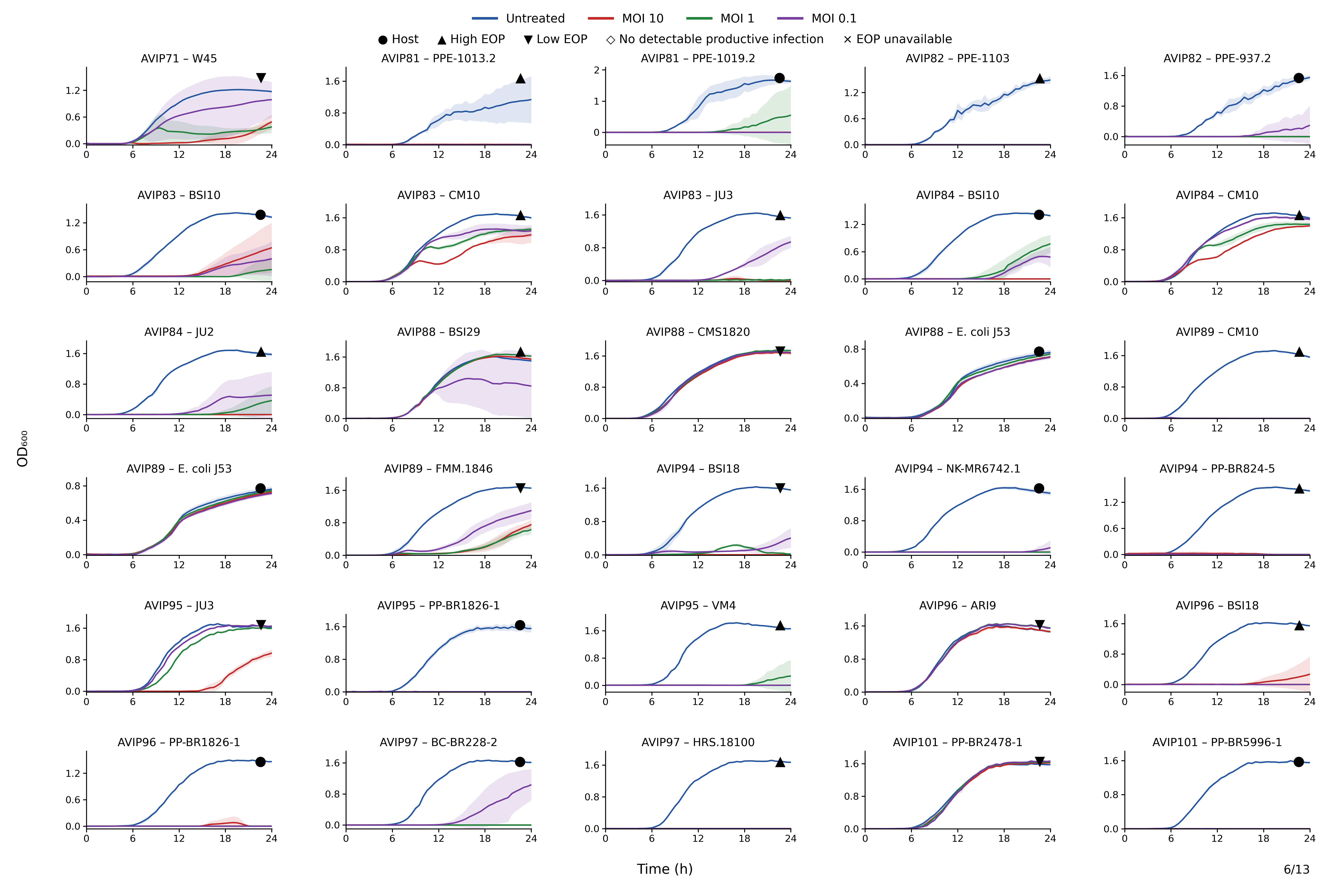

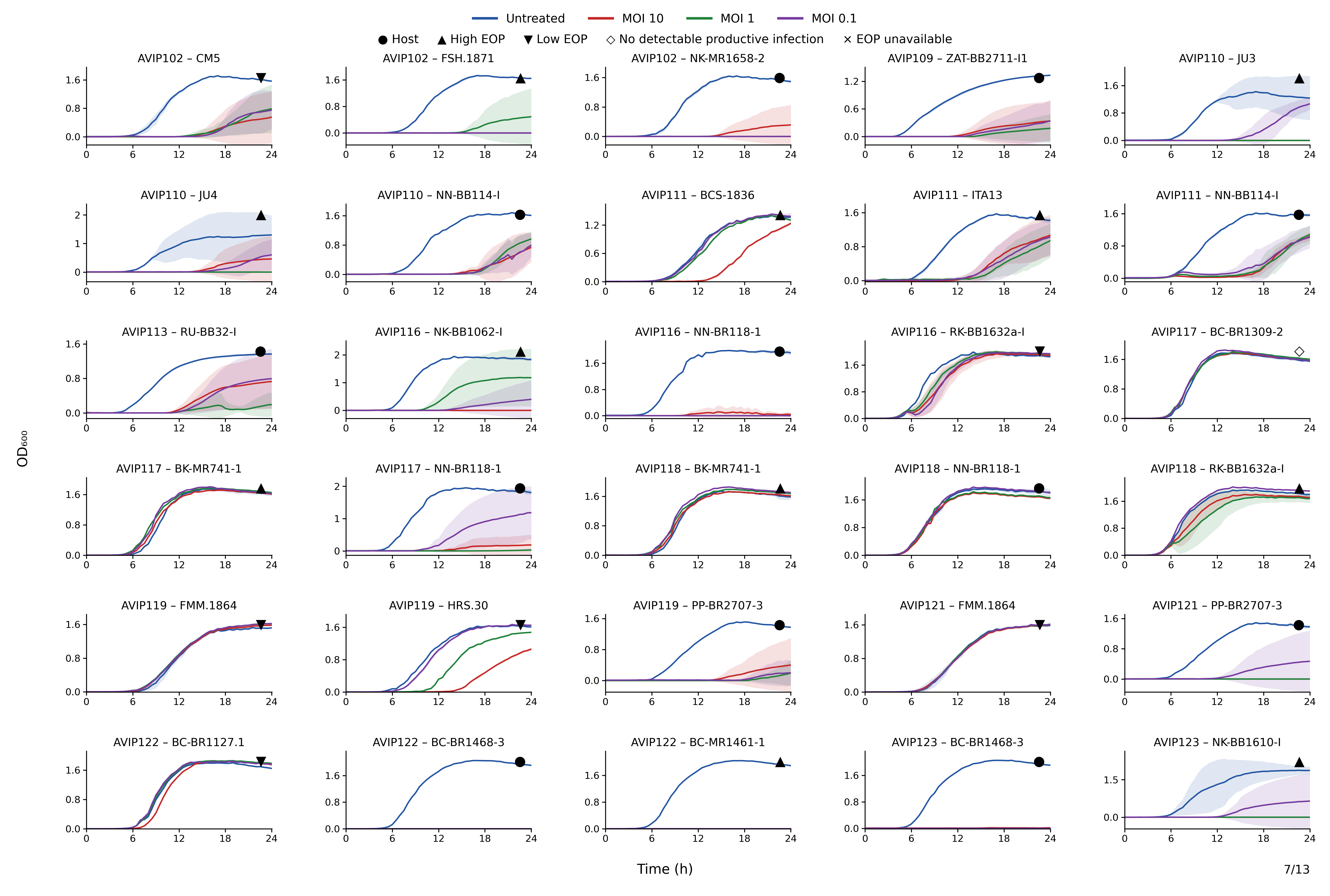

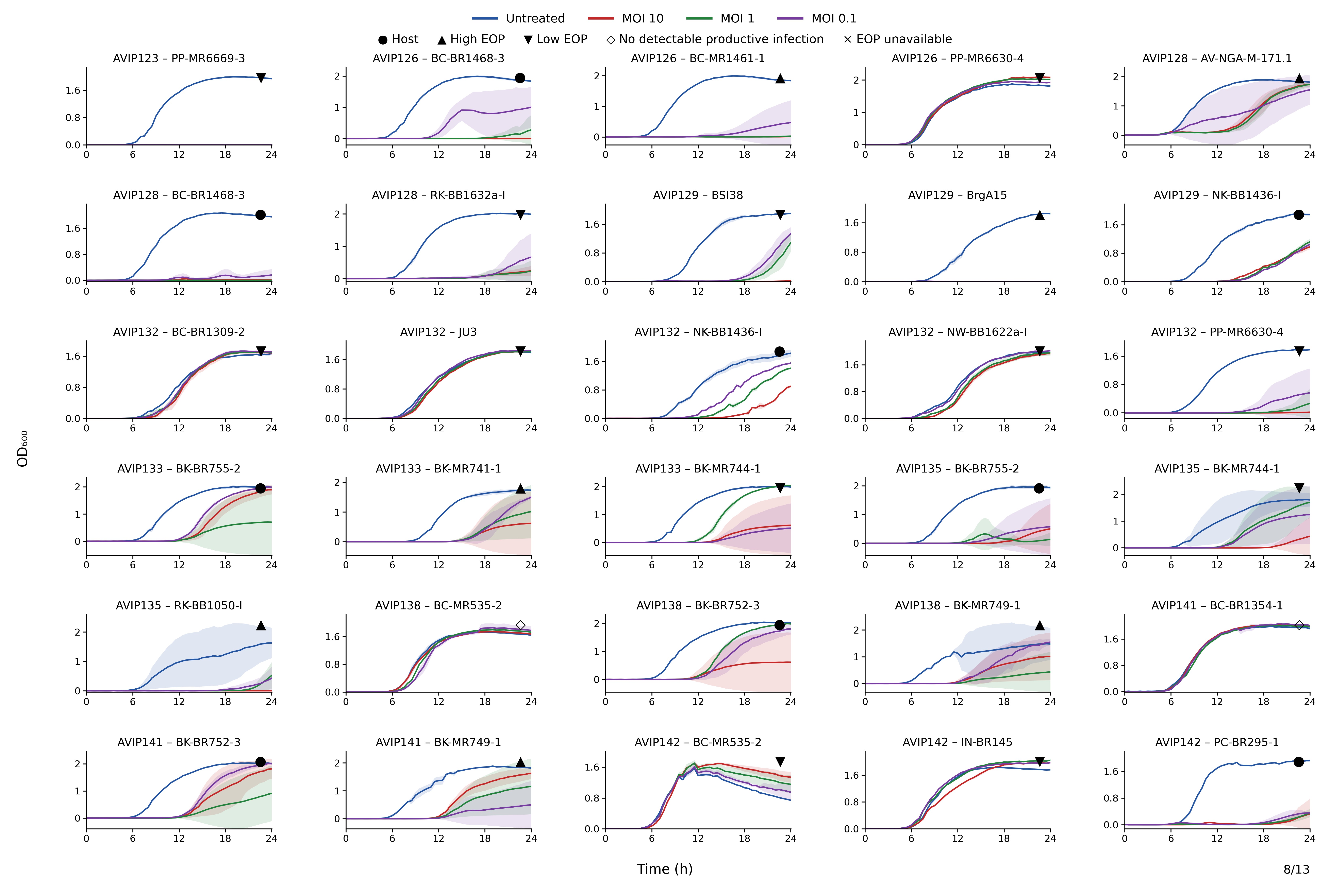

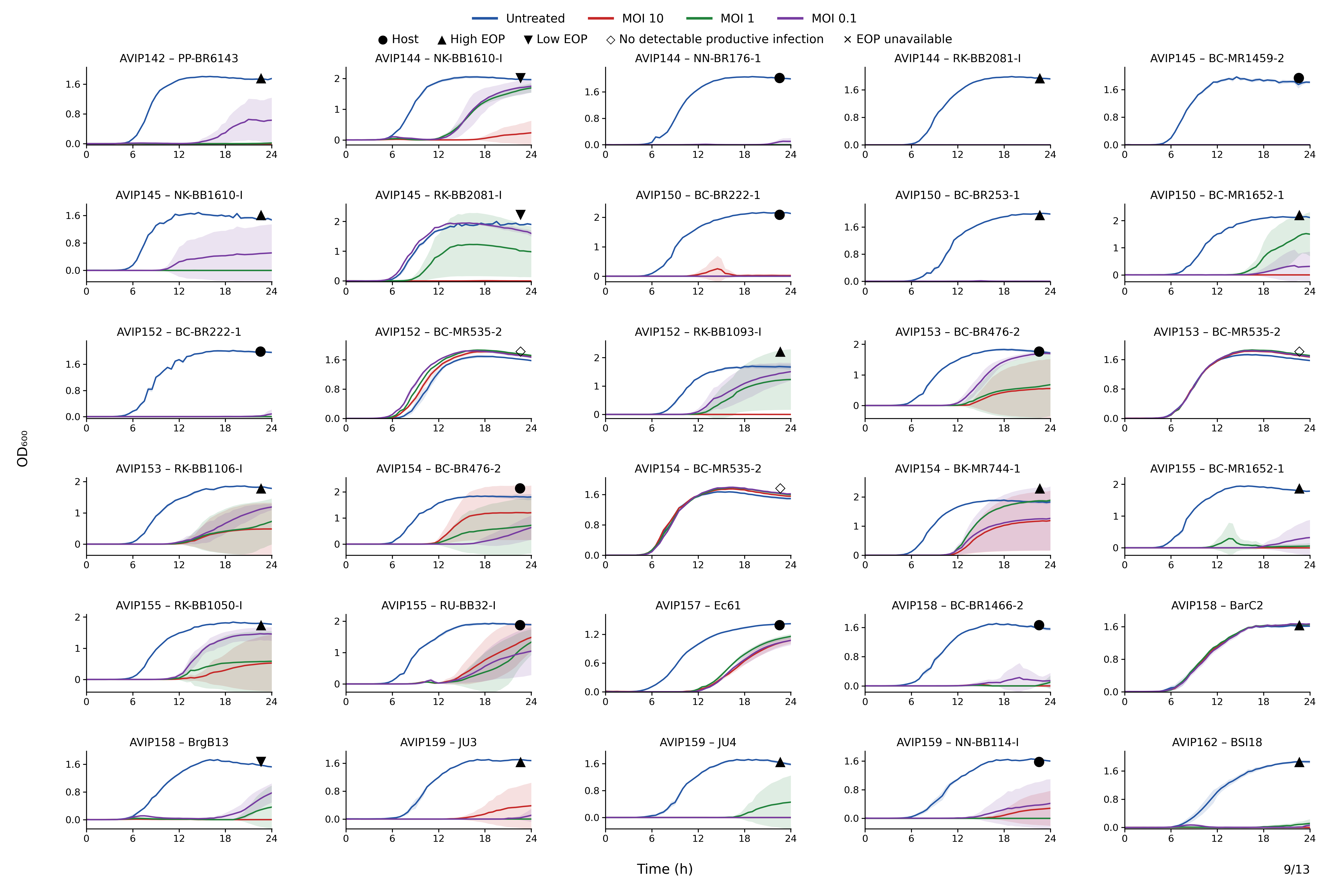

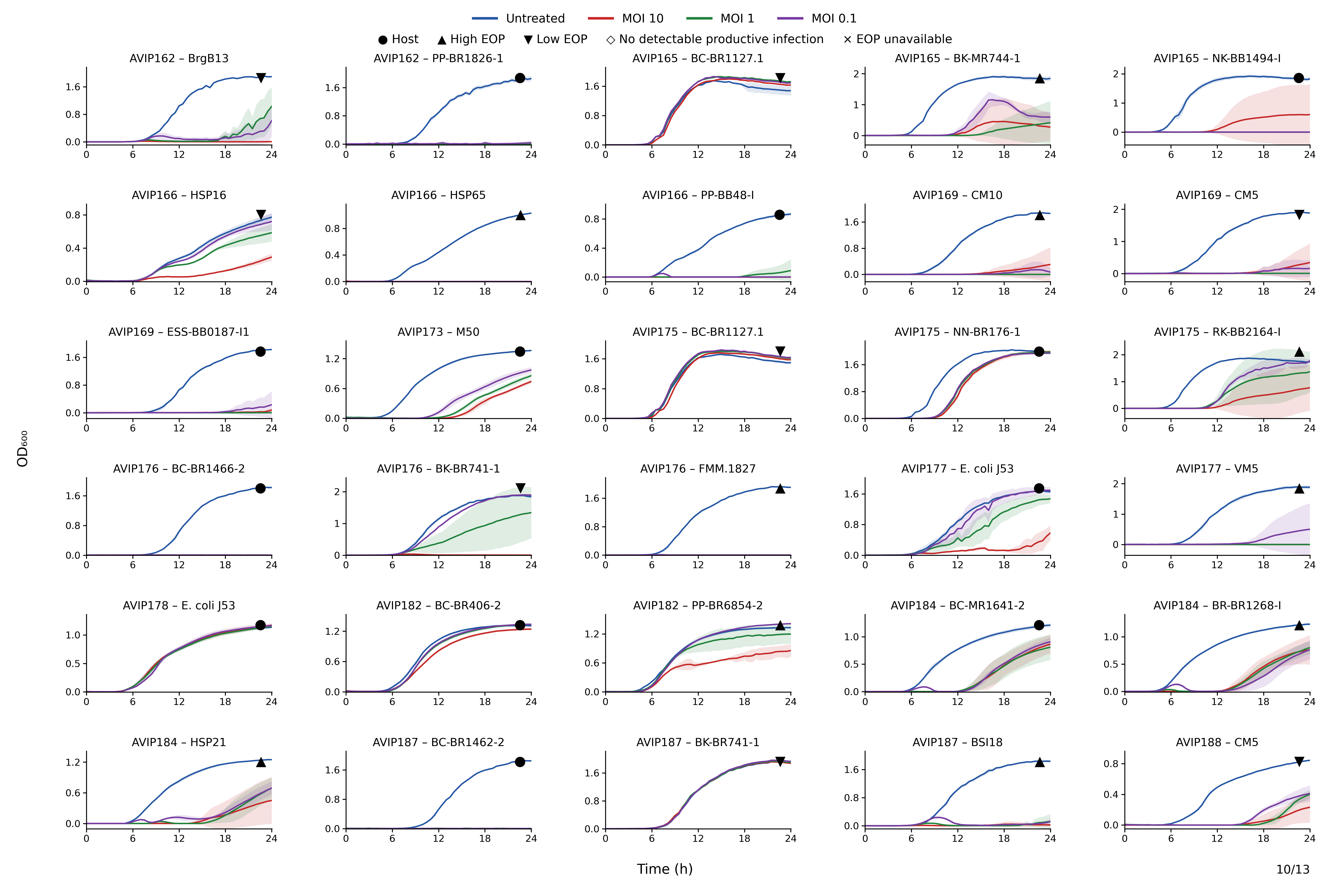

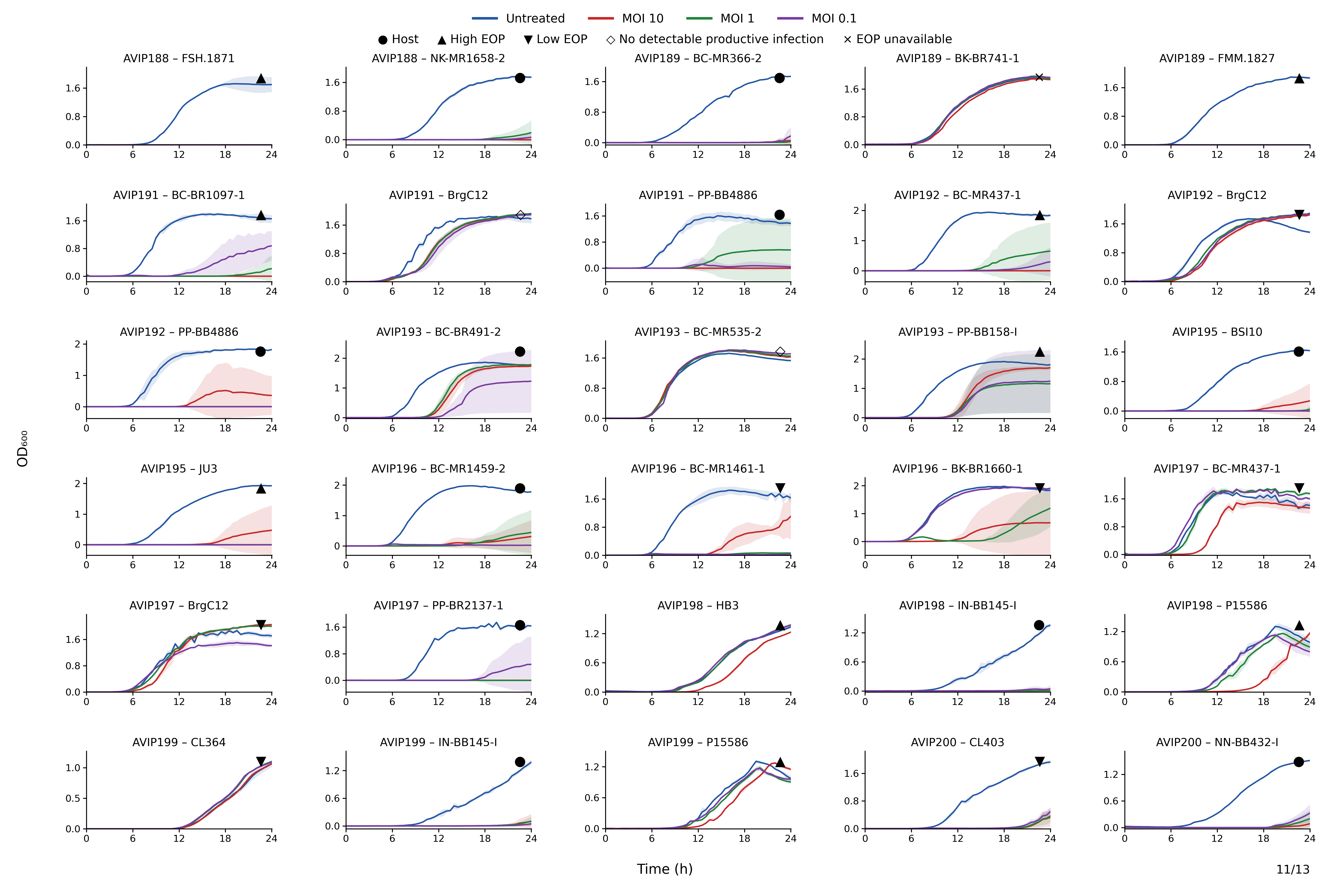

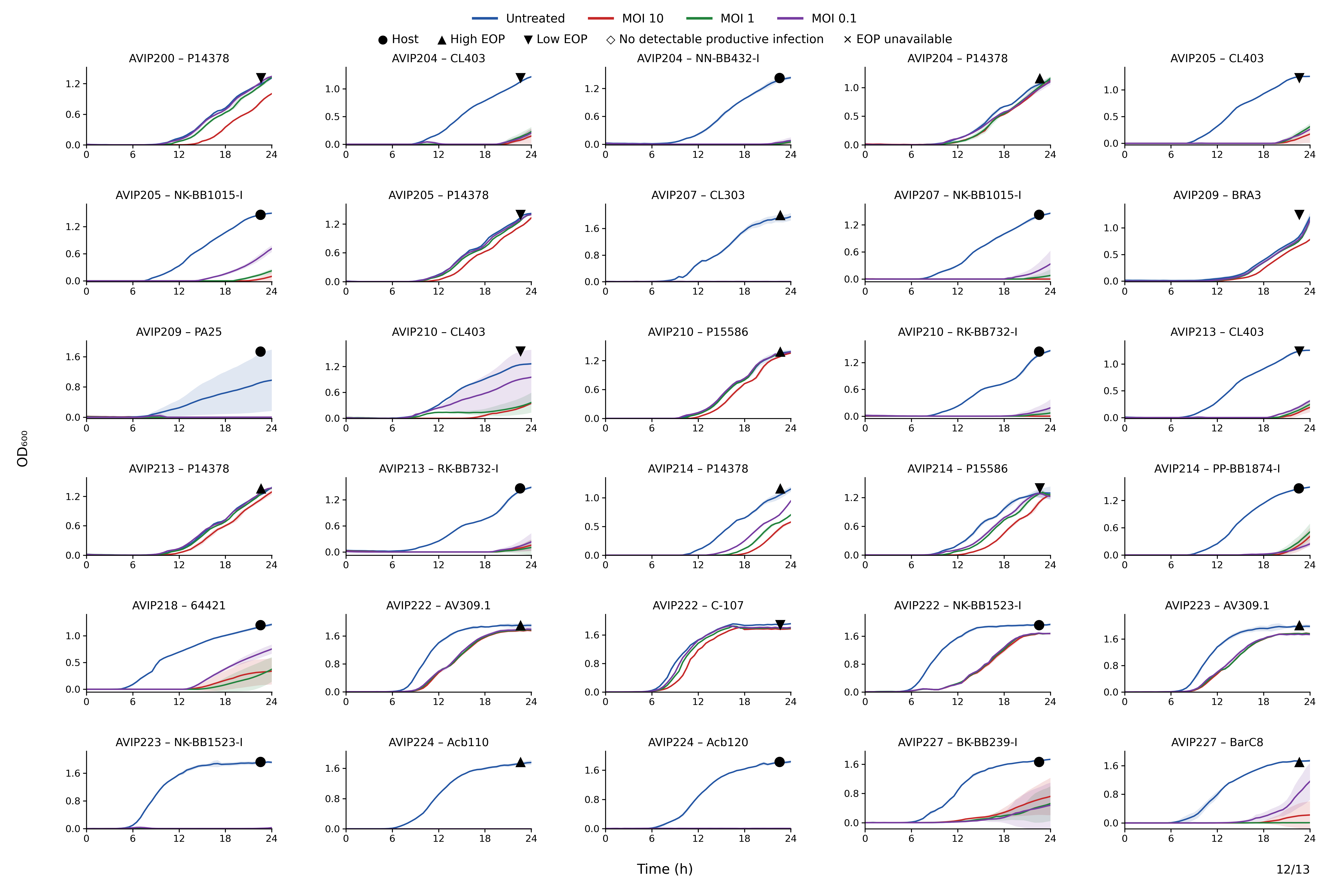

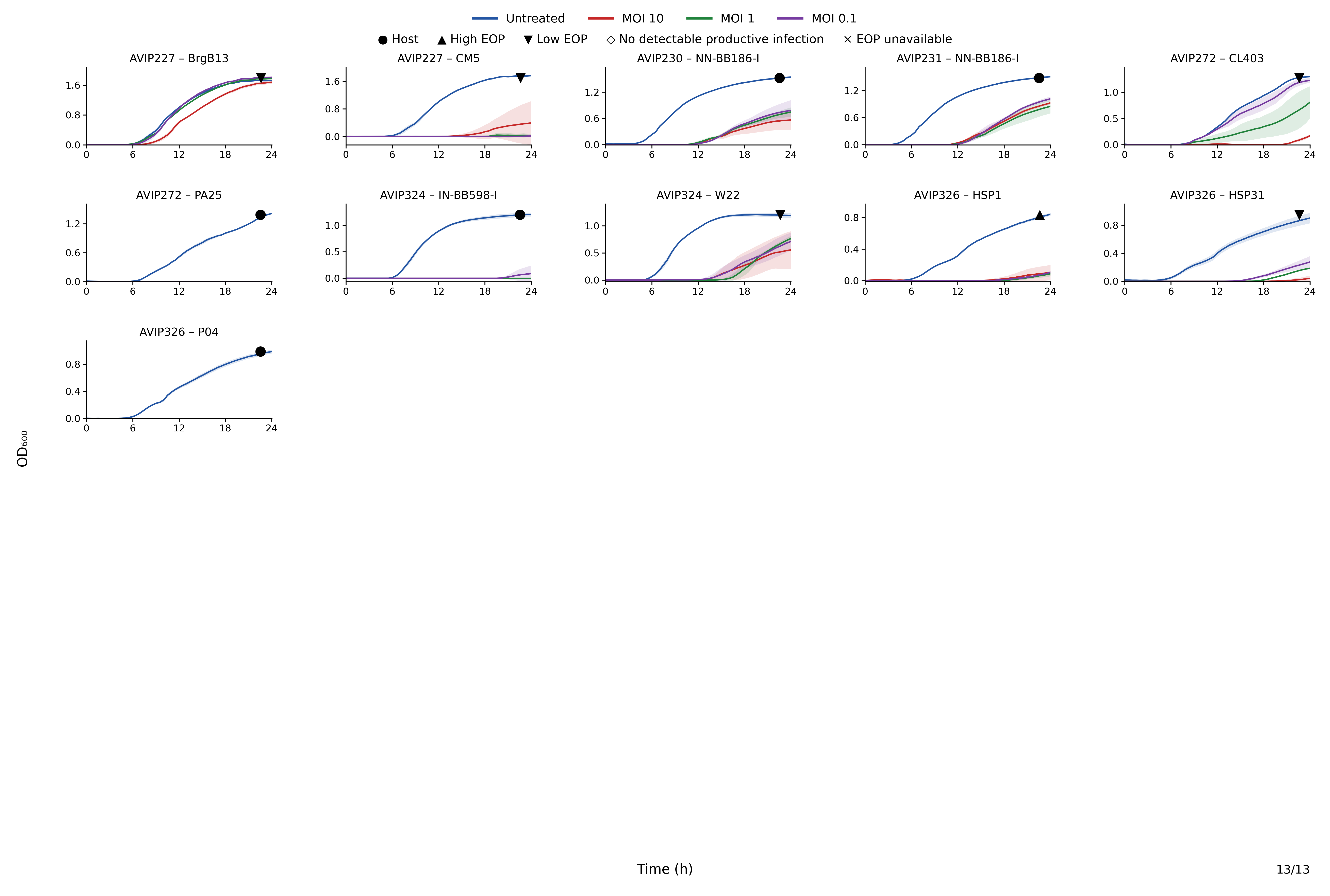

**Supplemental Figure 8.** Schematic overview of bacteriophage isolation and characterisation from hospital-associated flies. Fly-derived supernatants were pooled according to the hospital of collection, centrifuged and filtered to remove cellular debris. Approximately 100 µL of the resulting filtrate was combined with 2 mL of bacterial culture prepared from previously recovered isolates grown in Luria–Bertani (LB) at 37°C for 2–3 h. The mixtures were incubated at 25°C for 20–24 h to enrich for bacteriophages infecting the selected bacterial hosts. Following incubation, samples were centrifuged, diluted in SM Buffer and the resulting supernatants were screened for phage activity. Putative positive samples were subsequently evaluated using bacterial lawn assays, followed by incubation at 25°C for 20–24 h. Recovered bacteriophages were subjected to three passages for clonal purification and further submitted to genomic characterisation, taxonomic classification and morphological examination using transmission electron microscopy (TEM).

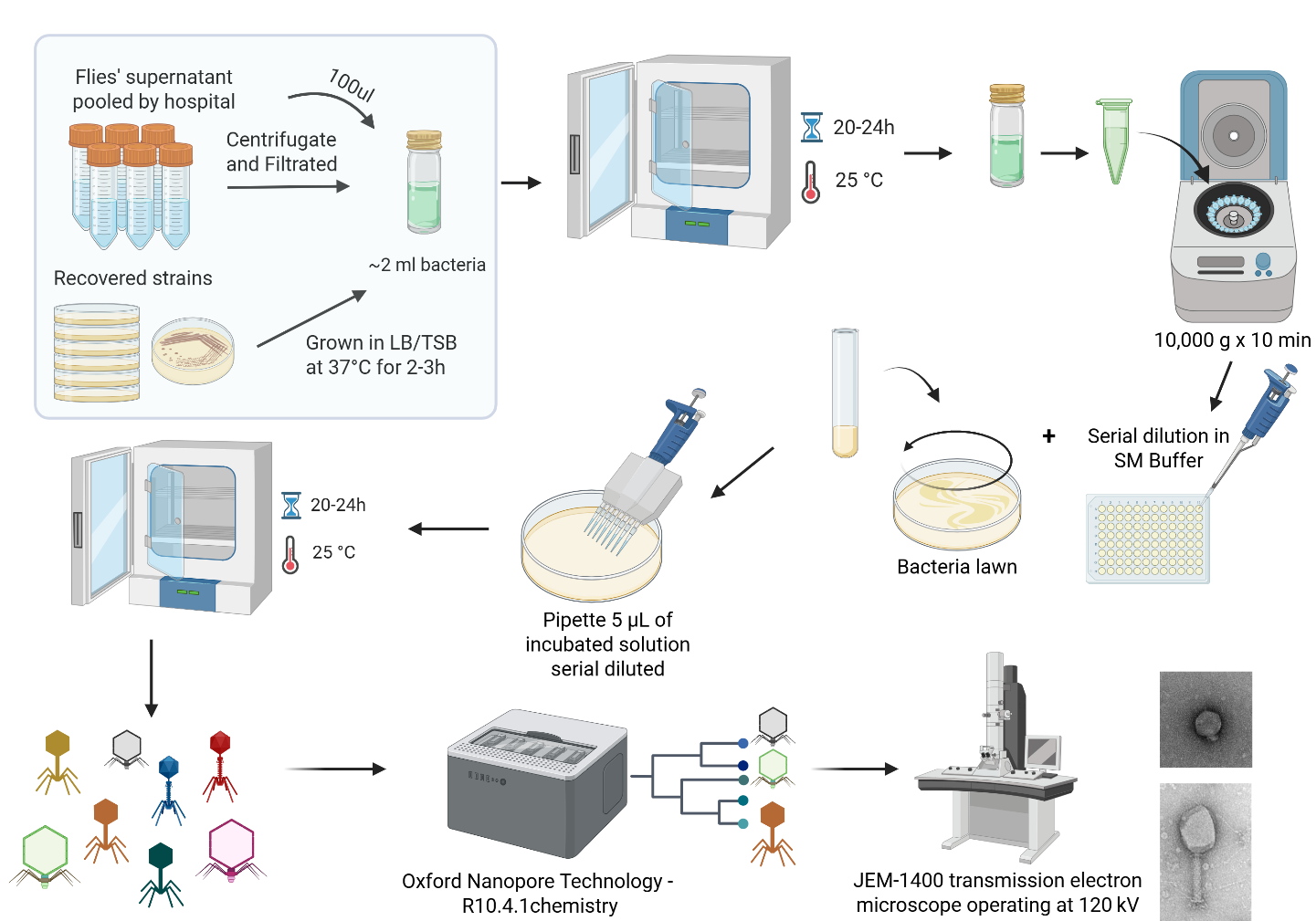

**Supplemental Table 1.** Morphometric characteristics of *Straboviridae* bacteriophages determined by transmission electron microscopy (TEM). Morphological measurements of 67 viral particles representing nine bacteriophages across seven genera. Values are expressed as pooled mean ± standard deviation (SD) in nanometres (nm). The number of particles measured (*n*) is indicated for each genus. All measurements were obtained from a single TEM preparation per phage.

| **Morphological parameter** | ***Bragavirus*** | ***Dhakavirus*** | ***Gaprivervirus*** | ***Kanagawavirus*** | ***Karamvirus*** | ***Pseudotevenvirus*** | ***Slopekvirus*** |
| --- | --- | --- | --- | --- | --- | --- | --- |
| **Particles measured (n)** | 7 | 10 | 10 | 10 | 10 | 10 | 10 |
| **Capsid width (nm)** | 79.88 ± 3.22 | 90.44 ± 6.98 | 83.90 ± 5.78 | 84.26 ± 4.52 | 82.92 ± 6.20 | 81.79 ± 4.08 | 96.54 ± 5.56 |
| **Capsid length (nm)** | 116.39 ± 3.40 | 113.75 ± 6.93 | 116.85 ± 4.12 | 111.67 ± 8.55 | 107.06 ± 3.63 | 109.46 ± 5.92 | 119.46 ± 3.81 |
| **Neck/collar width (nm)** | 22.81 ± 5.33 | 36.37 ± 5.81 | 25.80 ± 3.44 | 32.38 ± 5.61 | 29.03 ± 4.43 | 30.25 ± 5.90 | 37.28 ± 5.87 |
| **Tail length (nm)** | 118.81 ± 3.89 | 110.54 ± 8.99 | 113.19 ± 5.45 | 119.07 ± 12.44 | 105.36 ± 6.75 | 108.58 ± 3.17 | 116.99 ± 6.60 |
| **Tail width (nm)** | 22.86 ± 2.89 | 24.49 ± 2.26 | 22.48 ± 2.80 | 27.68 ± 5.40 | 20.27 ± 2.55 | 21.17 ± 2.09 | 25.11 ± 2.99 |
| **Baseplate width (nm)** | 35.19 ± 2.97 | 35.63 ± 5.48 | 35.70 ± 6.26 | 38.52 ± 4.81 | 34.35 ± 3.07 | 36.38 ± 2.15 | 38.71 ± 3.08 |
| **Tail fibre length (nm)** | 132.46 ± 4.01 | 131.57 ± 17.35 | 144.30 ± 20.88 | 123.33 ± 15.00 | 112.07 ± 15.94 | 109.20 ± 20.86 | 164.59 ± 15.05 |
| **Overall length (nm)** | 381.14 ± 10.42 | 372.48 ± 27.06 | 386.01 ± 23.42 | 370.13 ± 28.71 | 343.08 ± 20.10 | 344.13 ± 19.80 | 420.70 ± 17.02 |

**Supplemental Table 2**. Exploratory comparison of morphological characteristics among seven *Straboviridae* genera. Differences in eight morphological parameters were assessed using the Kruskal–Wallis test based on measurements from 67 viral particles representing nine bacteriophages across seven genera. The H statistic and corresponding P-values are presented for each parameter.

| **Morphological parameter** | **Kruskal-Wallis H** | **Exploratory p** |
| --- | --- | --- |
| Capsid width | 29.443 | 5.016E-05 |
| Capsid length | 27.285 | 1.281E-04 |
| Neck/collar width | 30.76 | 2.817E-05 |
| Tail length | 27.187 | 1.336E-04 |
| Tail width | 22.86 | 8.447E-04 |
| Baseplate width | 8.774 | 1.867E-01 |
| Tail fiber length | 36.614 | 2.094E-06 |
| Overall length | 37.358 | 1.499E-06 |

**Supplemental Table 3.** Weighted lytic activity indices and susceptibility profiles of AVIP bacteriophages at 25°C. Summary of phage susceptibility testing (PST) results for 141 AVIP bacteriophages against 279 bacterial isolates. Productive infections (P), opaque lysis reactions (OL) and non-susceptible interactions (N) are reported for each phage. The weighted lytic activity index (wLAI) was calculated as 2P + OL, assigning a weight of two to productive infections and one to opaque lysis reactions. The normalised weighted lytic activity index (nwLAI) was calculated by dividing the wLAI by the maximum theoretical score (2 × 279), allowing comparisons of phage activity across the complete bacterial panel. Viral family and genus assignments are provided for each bacteriophage.

| **Phage ID** | **Family** | **Genus** | **P (n)** | **OL (n)** | **P + OL (n)** | **N (n)** | **wLAI** | **nwLAI** |
| --- | --- | --- | --- | --- | --- | --- | --- | --- |
| AVIP190 | *Ackermannviridae* | *Agtrevirus* | 0 | 1 | 1 | 278 | 1 | 0.002 |
| AVIP56 | *Ackermannviridae* | *Taipeivirus* | 1 | 1 | 2 | 277 | 3 | 0.005 |
| AVIP59 | *Autoscriptoviridae* | *Drulisvirus* | 0 | 0 | 0 | 279 | 0 | 0.000 |
| AVIP69 | *Autoscriptoviridae* | *Drulisvirus* | 2 | 0 | 2 | 277 | 4 | 0.007 |
| AVIP198 | *Autoscriptoviridae* | *Phikmvvirus* | 3 | 7 | 10 | 269 | 13 | 0.023 |
| AVIP199 | *Autoscriptoviridae* | *Phikmvvirus* | 3 | 8 | 11 | 268 | 14 | 0.025 |
| AVIP200 | *Autoscriptoviridae* | *Phikmvvirus* | 3 | 7 | 10 | 269 | 13 | 0.023 |
| AVIP204 | *Autoscriptoviridae* | *Phikmvvirus* | 3 | 0 | 3 | 276 | 6 | 0.011 |
| AVIP205 | *Autoscriptoviridae* | *Phikmvvirus* | 3 | 6 | 9 | 270 | 12 | 0.022 |
| AVIP210 | *Autoscriptoviridae* | *Phikmvvirus* | 3 | 7 | 10 | 269 | 13 | 0.023 |
| AVIP213 | *Autoscriptoviridae* | *Phikmvvirus* | 3 | 4 | 7 | 272 | 10 | 0.018 |
| AVIP214 | *Autoscriptoviridae* | *Phikmvvirus* | 2 | 0 | 2 | 277 | 4 | 0.007 |
| AVIP33 | *Autoscriptoviridae* | *Phikmvvirus* | 2 | 0 | 2 | 277 | 4 | 0.007 |
| AVIP227 | *Autotranscriptaviridae* | *Berlinvirus* | 9 | 3 | 12 | 267 | 21 | 0.038 |
| AVIP113 | *Autotranscriptaviridae* | *Kayfunavirus* | 14 | 0 | 14 | 265 | 28 | 0.050 |
| AVIP133 | *Autotranscriptaviridae* | *Kayfunavirus* | 14 | 0 | 14 | 265 | 28 | 0.050 |
| AVIP135 | *Autotranscriptaviridae* | *Kayfunavirus* | 14 | 0 | 14 | 265 | 28 | 0.050 |
| AVIP138 | *Autotranscriptaviridae* | *Kayfunavirus* | 15 | 0 | 15 | 264 | 30 | 0.054 |
| AVIP141 | *Autotranscriptaviridae* | *Kayfunavirus* | 14 | 4 | 18 | 261 | 32 | 0.057 |
| AVIP150 | *Autotranscriptaviridae* | *Kayfunavirus* | 8 | 6 | 14 | 265 | 22 | 0.039 |
| AVIP152 | *Autotranscriptaviridae* | *Kayfunavirus* | 14 | 0 | 14 | 265 | 28 | 0.050 |
| AVIP153 | *Autotranscriptaviridae* | *Kayfunavirus* | 14 | 0 | 14 | 265 | 28 | 0.050 |
| AVIP154 | *Autotranscriptaviridae* | *Kayfunavirus* | 14 | 1 | 15 | 264 | 29 | 0.052 |
| AVIP155 | *Autotranscriptaviridae* | *Kayfunavirus* | 14 | 0 | 14 | 265 | 28 | 0.050 |
| AVIP157 | *Autotranscriptaviridae* | *Kayfunavirus* | 0 | 1 | 1 | 278 | 1 | 0.002 |
| AVIP193 | *Autotranscriptaviridae* | *Kayfunavirus* | 11 | 0 | 11 | 268 | 22 | 0.039 |
| AVIP37 | *Autotranscriptaviridae* | *Kayfunavirus* | 11 | 0 | 11 | 268 | 22 | 0.039 |
| AVIP37 | *Autotranscriptaviridae* | *Kayfunavirus* | 11 | 0 | 11 | 268 | 22 | 0.039 |
| AVIP39 | *Autotranscriptaviridae* | *Kayfunavirus* | 14 | 0 | 14 | 265 | 28 | 0.050 |
| AVIP40 | *Autotranscriptaviridae* | *Kayfunavirus* | 14 | 0 | 14 | 265 | 28 | 0.050 |
| AVIP41 | *Autotranscriptaviridae* | *Kayfunavirus* | 14 | 0 | 14 | 265 | 28 | 0.050 |
| AVIP1A | *Autotranscriptaviridae* | *Przondovirus* | 4 | 0 | 4 | 275 | 8 | 0.014 |
| AVIP1B | *Autotranscriptaviridae* | *Przondovirus* | 4 | 0 | 4 | 275 | 8 | 0.014 |
| AVIP67 | *Autotranscriptaviridae* | *Przondovirus* | 6 | 0 | 6 | 273 | 12 | 0.022 |
| AVIP222 | *Casjensviridae* | *Kokobelvirus* | 1 | 1 | 2 | 277 | 3 | 0.005 |
| AVIP68 | *Casjensviridae* | *Yonseivirus* | 0 | 0 | 0 | 279 | 0 | 0.000 |
| AVIP101 | *Chaseviridae* | *Carltongylesvirus* | 2 | 0 | 2 | 277 | 4 | 0.007 |
| AVIP177 | *Chaseviridae* | *Carltongylesvirus* | 1 | 0 | 1 | 278 | 2 | 0.004 |
| AVIP116 | *Chaseviridae* | *Qiaoyingvirus* | 13 | 1 | 14 | 265 | 27 | 0.048 |
| AVIP196 | *Demerecviridae* | *Kononvirus* | 8 | 6 | 14 | 265 | 22 | 0.039 |
| AVIP218 | *Demerecviridae* | *Novosibvirus* | 0 | 0 | 0 | 279 | 0 | 0.000 |
| AVIP15 | *Demerecviridae* | *Sugarlandvirus* | 0 | 4 | 4 | 275 | 4 | 0.007 |
| AVIP166 | *Demerecviridae* | *Sugarlandvirus* | 1 | 8 | 9 | 270 | 10 | 0.018 |
| AVIP326 | *Demerecviridae* | *Sugarlandvirus* | 0 | 9 | 9 | 270 | 9 | 0.016 |
| AVIP3 | *Drexlerviridae* | *Eclunavirus* | 3 | 3 | 6 | 273 | 9 | 0.016 |
| AVIP4A | *Drexlerviridae* | *Undetermined* | 2 | 1 | 3 | 276 | 5 | 0.009 |
| AVIP52 | *Drexlerviridae* | *Undetermined* | 5 | 4 | 9 | 270 | 14 | 0.025 |
| AVIP109 | *Drexlerviridae* | *Webervirus* | 0 | 0 | 0 | 279 | 0 | 0.000 |
| AVIP173 | *Drexlerviridae* | *Webervirus* | 0 | 0 | 0 | 279 | 0 | 0.000 |
| AVIP2 | *Drexlerviridae* | *Webervirus* | 0 | 1 | 1 | 278 | 1 | 0.002 |
| AVIP29 | *Drexlerviridae* | *Webervirus* | 2 | 3 | 5 | 274 | 7 | 0.013 |
| AVIP60 | *Drexlerviridae* | *Webervirus* | 1 | 3 | 4 | 275 | 5 | 0.009 |
| AVIP70 | *Drexlerviridae* | *Webervirus* | 2 | 0 | 2 | 277 | 4 | 0.007 |
| AVIP71 | *Drexlerviridae* | *Webervirus* | 5 | 0 | 5 | 274 | 10 | 0.018 |
| AVIP16 | *Lindbergviridae* | *Wifcevirus* | 5 | 2 | 7 | 272 | 12 | 0.022 |
| AVIP31 | *Lindbergviridae* | *Wifcevirus* | 3 | 3 | 6 | 273 | 9 | 0.016 |
| AVIP102 | *Mktvariviridae* | *Kuravirus* | 2 | 3 | 5 | 274 | 7 | 0.013 |
| AVIP110 | *Mktvariviridae* | *Kuravirus* | 3 | 0 | 3 | 276 | 6 | 0.011 |
| AVIP111 | *Mktvariviridae* | *Kuravirus* | 10 | 2 | 12 | 267 | 22 | 0.039 |
| AVIP159 | *Mktvariviridae* | *Kuravirus* | 2 | 0 | 2 | 277 | 4 | 0.007 |
| AVIP17 | *Mktvariviridae* | *Kuravirus* | 7 | 0 | 7 | 272 | 14 | 0.025 |
| AVIP18 | *Mktvariviridae* | *Kuravirus* | 6 | 0 | 6 | 273 | 12 | 0.022 |
| AVIP188 | *Mktvariviridae* | *Kuravirus* | 3 | 2 | 5 | 274 | 8 | 0.014 |
| AVIP195 | *Mktvariviridae* | *Kuravirus* | 2 | 1 | 3 | 276 | 5 | 0.009 |
| AVIP20 | *Mktvariviridae* | *Kuravirus* | 6 | 0 | 6 | 273 | 12 | 0.022 |
| AVIP21 | *Mktvariviridae* | *Kuravirus* | 2 | 0 | 2 | 277 | 4 | 0.007 |
| AVIP24 | *Mktvariviridae* | *Kuravirus* | 4 | 1 | 5 | 274 | 9 | 0.016 |
| AVIP25 | *Mktvariviridae* | *Kuravirus* | 5 | 1 | 6 | 273 | 11 | 0.020 |
| AVIP32 | *Mktvariviridae* | *Kuravirus* | 2 | 0 | 2 | 277 | 4 | 0.007 |
| AVIP42 | *Mktvariviridae* | *Kuravirus* | 5 | 5 | 10 | 269 | 15 | 0.027 |
| AVIP43 | *Mktvariviridae* | *Kuravirus* | 6 | 4 | 10 | 269 | 16 | 0.029 |
| AVIP44 | *Mktvariviridae* | *Kuravirus* | 6 | 1 | 7 | 272 | 13 | 0.023 |
| AVIP45 | *Mktvariviridae* | *Kuravirus* | 2 | 2 | 4 | 275 | 6 | 0.011 |
| AVIP46 | *Mktvariviridae* | *Kuravirus* | 3 | 2 | 5 | 274 | 8 | 0.014 |
| AVIP47 | *Mktvariviridae* | *Kuravirus* | 12 | 0 | 12 | 267 | 24 | 0.043 |
| AVIP48 | *Mktvariviridae* | *Kuravirus* | 12 | 0 | 12 | 267 | 24 | 0.043 |
| AVIP49 | *Mktvariviridae* | *Kuravirus* | 9 | 2 | 11 | 268 | 20 | 0.036 |
| AVIP8 | *Mktvariviridae* | *Kuravirus* | 12 | 5 | 17 | 262 | 29 | 0.052 |
| AVIP83 | *Mktvariviridae* | *Kuravirus* | 4 | 0 | 4 | 275 | 8 | 0.014 |
| AVIP84 | *Mktvariviridae* | *Kuravirus* | 4 | 0 | 4 | 275 | 8 | 0.014 |
| AVIP94 | *Mktvariviridae* | *Kuravirus* | 9 | 0 | 9 | 270 | 18 | 0.032 |
| AVIP97 | *Mktvariviridae* | *Nieuwekanaalvirus* | 1 | 0 | 1 | 278 | 2 | 0.004 |
| AVIP119 | *Schitoviridae* | *Gamaleyavirus* | 0 | 2 | 2 | 277 | 2 | 0.004 |
| AVIP121 | *Schitoviridae* | *Gamaleyavirus* | 1 | 1 | 2 | 277 | 3 | 0.005 |
| AVIP10 | *Straboviridae* | *Bragavirus* | 2 | 0 | 2 | 277 | 4 | 0.007 |
| AVIP11 | *Straboviridae* | *Bragavirus* | 2 | 0 | 2 | 277 | 4 | 0.007 |
| AVIP88 | *Straboviridae* | *Dhakavirus* | 6 | 16 | 22 | 257 | 28 | 0.050 |
| AVIP89 | *Straboviridae* | *Dhakavirus* | 3 | 13 | 16 | 263 | 19 | 0.034 |
| AVIP158 | *Straboviridae* | *Gaprivervirus* | 22 | 1 | 23 | 256 | 45 | 0.081 |
| AVIP162 | *Straboviridae* | *Gaprivervirus* | 21 | 7 | 28 | 251 | 49 | 0.088 |
| AVIP183 | *Straboviridae* | *Gaprivervirus* | 1 | 2 | 3 | 276 | 4 | 0.007 |
| AVIP187 | *Straboviridae* | *Gaprivervirus* | 22 | 3 | 25 | 254 | 47 | 0.084 |
| AVIP189 | *Straboviridae* | *Gaprivervirus* | 16 | 4 | 20 | 259 | 36 | 0.065 |
| AVIP26 | *Straboviridae* | *Gaprivervirus* | 16 | 1 | 17 | 262 | 33 | 0.059 |
| AVIP27 | *Straboviridae* | *Gaprivervirus* | 15 | 1 | 16 | 263 | 31 | 0.056 |
| AVIP28 | *Straboviridae* | *Gaprivervirus* | 6 | 2 | 8 | 271 | 14 | 0.025 |
| AVIP34 | *Straboviridae* | *Gaprivervirus* | 8 | 8 | 16 | 263 | 24 | 0.043 |
| AVIP35 | *Straboviridae* | *Gaprivervirus* | 8 | 10 | 18 | 261 | 26 | 0.047 |
| AVIP36 | *Straboviridae* | *Gaprivervirus* | 20 | 2 | 22 | 257 | 42 | 0.075 |
| AVIP5 | *Straboviridae* | *Gaprivervirus* | 9 | 10 | 19 | 260 | 28 | 0.050 |
| AVIP6 | *Straboviridae* | *Gaprivervirus* | 6 | 2 | 8 | 271 | 14 | 0.025 |
| AVIP7 | *Straboviridae* | *Gaprivervirus* | 8 | 5 | 13 | 266 | 21 | 0.038 |
| AVIP95 | *Straboviridae* | *Gaprivervirus* | 18 | 13 | 31 | 248 | 49 | 0.088 |
| AVIP96 | *Straboviridae* | *Gaprivervirus* | 18 | 13 | 31 | 248 | 49 | 0.088 |
| AVIP122 | *Straboviridae* | *Kanagawavirus* | 20 | 26 | 46 | 233 | 66 | 0.118 |
| AVIP123 | *Straboviridae* | *Kanagawavirus* | 20 | 26 | 46 | 233 | 66 | 0.118 |
| AVIP126 | *Straboviridae* | *Kanagawavirus* | 8 | 27 | 35 | 244 | 43 | 0.077 |
| AVIP128 | *Straboviridae* | *Kanagawavirus* | 10 | 32 | 42 | 237 | 52 | 0.093 |
| AVIP144 | *Straboviridae* | *Kanagawavirus* | 25 | 22 | 47 | 232 | 72 | 0.129 |
| AVIP145 | *Straboviridae* | *Kanagawavirus* | 15 | 21 | 36 | 243 | 51 | 0.091 |
| AVIP165 | *Straboviridae* | *Kanagawavirus* | 20 | 26 | 46 | 233 | 66 | 0.118 |
| AVIP175 | *Straboviridae* | *Kanagawavirus* | 28 | 16 | 44 | 235 | 72 | 0.129 |
| AVIP191 | *Straboviridae* | *Kanagawavirus* | 9 | 1 | 10 | 269 | 19 | 0.034 |
| AVIP192 | *Straboviridae* | *Kanagawavirus* | 9 | 1 | 10 | 269 | 19 | 0.034 |
| AVIP142 | *Straboviridae* | *Karamvirus* | 11 | 13 | 24 | 255 | 35 | 0.063 |
| AVIP38 | *Straboviridae* | *Karamvirus* | 18 | 37 | 55 | 224 | 73 | 0.131 |
| AVIP129 | *Straboviridae* | *Mosigvirus* | 12 | 14 | 26 | 253 | 38 | 0.068 |
| AVIP197 | *Straboviridae* | *Pseudotevenvirus* | 7 | 5 | 12 | 267 | 19 | 0.034 |
| AVIP324 | *Straboviridae* | *Slopekvirus* | 4 | 34 | 38 | 241 | 42 | 0.075 |
| AVIP65 | *Straboviridae* | *Slopekvirus* | 3 | 31 | 34 | 245 | 37 | 0.066 |
| AVIP178 | *Undetermined* | *Dhillonvirus* | 0 | 0 | 0 | 279 | 0 | 0.000 |
| AVIP61 | *Undetermined* | *Marfavirus* | 4 | 1 | 5 | 274 | 9 | 0.016 |
| AVIP63 | *Undetermined* | *Marfavirus* | 6 | 0 | 6 | 273 | 12 | 0.022 |
| AVIP64 | *Undetermined* | *Marfavirus* | 8 | 28 | 36 | 243 | 44 | 0.079 |
| AVIP132 | *Undetermined* | *Undetermined* | 15 | 33 | 48 | 231 | 63 | 0.113 |
| AVIP163 | *Undetermined* | *Undetermined* | 1 | 7 | 8 | 271 | 9 | 0.016 |
| AVIP224 | *Undetermined* | *Undetermined* | 3 | 0 | 3 | 276 | 6 | 0.011 |
| AVIP230 | *Undetermined* | *Undetermined* | 0 | 0 | 0 | 279 | 0 | 0.000 |
| AVIP231 | *Undetermined* | *Undetermined* | 0 | 0 | 0 | 279 | 0 | 0.000 |
| AVIP81 | *Undetermined* | *Undetermined* | 3 | 5 | 8 | 271 | 11 | 0.020 |
| AVIP82 | *Undetermined* | *Undetermined* | 3 | 5 | 8 | 271 | 11 | 0.020 |
| AVIP117 | *Undetermined* | *Undetermined* | 11 | 5 | 16 | 263 | 27 | 0.048 |
| AVIP118 | *Undetermined* | *Undetermined* | 1 | 6 | 7 | 272 | 8 | 0.014 |
| AVIP169 | *Undetermined* | *Undetermined* | 3 | 5 | 8 | 271 | 11 | 0.020 |
| AVIP176 | *Undetermined* | *Undetermined* | 21 | 11 | 32 | 247 | 53 | 0.095 |
| AVIP182 | *Undetermined* | *Undetermined* | 0 | 9 | 9 | 270 | 9 | 0.016 |
| AVIP184 | *Undetermined* | *Undetermined* | 3 | 1 | 4 | 275 | 7 | 0.013 |
| AVIP272 | *Undetermined* | *Undetermined* | 1 | 1 | 2 | 277 | 3 | 0.005 |
| AVIP50 | *Undetermined* | *Undetermined* | 0 | 4 | 4 | 275 | 4 | 0.007 |
| AVIP209 | *Vandenendeviridae* | *Nankokuvirus* | 0 | 1 | 1 | 278 | 1 | 0.002 |
| AVIP207 | *Vandenendeviridae* | *Pakpunavirus* | 2 | 4 | 6 | 273 | 8 | 0.014 |

**Supplemental Table 4.** Taxonomic distribution (family level) of weighted lytic activity among AVIP bacteriophages and bacterial hosts at 25°C.

| **Viral family** | **Phages (n)** | **P (total)** | **OL (total)** | **Median wLAI** | **Median nwLAI** | **Median sawLAI** | **Phages with sawLAI** |
| --- | --- | --- | --- | --- | --- | --- | --- |
| *Ackermannviridae* | 2 | 1 | 2 | 2 | 0.003584229 | 0.017808989 | 2 |
| *Autoscriptoviridae* | 11 | 27 | 39 | 10 | 0.017921147 | 0.211538462 | 10 |
| *Autotranscriptaviridae* | 21 | 233 | 15 | 28 | 0.050179211 | 0.269230769 | 21 |
| *Casjensviridae* | 2 | 1 | 1 | 1.5 | 0.002688172 | 0.083333333 | 1 |
| *Chaseviridae* | 3 | 16 | 1 | 4 | 0.007168459 | 0.02247191 | 3 |
| *Demerecviridae* | 5 | 9 | 27 | 9 | 0.016129032 | 0.095 | 4 |
| *Drexlerviridae* | 10 | 20 | 15 | 5 | 0.008960573 | 0.048584906 | 8 |
| *Lindbergviridae* | 2 | 8 | 5 | 10.5 | 0.018817204 | 0.058988764 | 2 |
| *Mktvariviridae* | 26 | 139 | 31 | 10 | 0.017921147 | 0.052259316 | 26 |
| *Schitoviridae* | 2 | 1 | 3 | 2.5 | 0.004480287 | 0.014044944 | 2 |
| *Straboviridae* | 36 | 446 | 445 | 36.5 | 0.065412186 | 0.201226994 | 36 |
| *Undetermined* | 19 | 83 | 121 | 9 | 0.016129032 | 0.083916084 | 16 |
| *Vandenendeviridae* | 2 | 2 | 5 | 4.5 | 0.008064516 | 0.086538462 | 2 |

**Supplemental Table 5.** Taxonomic distribution (genus level) of weighted lytic activity among AVIP bacteriophages and bacterial hosts at 25°C.

| **Viral family** | **Viral genus** | **Phages (n)** | **P (total)** | **OL (total)** | **Median wLAI** | **Median nwLAI** | **Median sawLAI** | **Phages with sawLAI** |
| --- | --- | --- | --- | --- | --- | --- | --- | --- |
| *Ackermannviridae* | *Agtrevirus* | 1 | 0 | 1 | 1 | 0.001792115 | 0.005617978 | 1 |
| *Ackermannviridae* | *Taipeivirus* | 1 | 1 | 1 | 3 | 0.005376344 | 0.03 | 1 |
| *Autoscriptoviridae* | *Drulisvirus* | 2 | 2 | 0 | 2 | 0.003584229 | 0.04 | 1 |
| *Autoscriptoviridae* | *Phikmvvirus* | 9 | 25 | 39 | 12 | 0.021505376 | 0.230769231 | 9 |
| *Autotranscriptaviridae* | *Berlinvirus* | 1 | 9 | 3 | 21 | 0.037634409 | 0.094594595 | 1 |
| *Autotranscriptaviridae* | *Kayfunavirus* | 17 | 210 | 12 | 28 | 0.050179211 | 0.269230769 | 17 |
| *Autotranscriptaviridae* | *Przondovirus* | 3 | 14 | 0 | 8 | 0.014336918 | 0.08 | 3 |
| *Casjensviridae* | *Kokobelvirus* | 1 | 1 | 1 | 3 | 0.005376344 | 0.083333333 | 1 |
| *Casjensviridae* | *Yonseivirus* | 1 | 0 | 0 | 0 | 0 |  | 0 |
| *Chaseviridae* | *Carltongylesvirus* | 2 | 3 | 0 | 3 | 0.005376344 | 0.016853933 | 2 |
| *Chaseviridae* | *Qiaoyingvirus* | 1 | 13 | 1 | 27 | 0.048387097 | 0.2109375 | 1 |
| *Demerecviridae* | *Kononvirus* | 1 | 8 | 6 | 22 | 0.039426523 | 0.171875 | 1 |
| *Demerecviridae* | *Novosibvirus* | 1 | 0 | 0 | 0 | 0 |  | 0 |
| *Demerecviridae* | *Sugarlandvirus* | 3 | 1 | 21 | 9 | 0.016129032 | 0.09 | 3 |
| *Drexlerviridae* | *Eclunavirus* | 1 | 3 | 3 | 9 | 0.016129032 | 0.069230769 | 1 |
| *Drexlerviridae* | *Undetermined* | 1 | 2 | 1 | 5 | 0.008960573 | 0.047169811 | 1 |
| *Drexlerviridae* | *Undetermined* | 1 | 5 | 4 | 14 | 0.025089606 | 0.045454545 | 1 |
| *Drexlerviridae* | *Webervirus* | 7 | 10 | 7 | 4 | 0.007168459 | 0.05 | 5 |
| *Lindbergviridae* | *Wifcevirus* | 2 | 8 | 5 | 10.5 | 0.018817204 | 0.058988764 | 2 |
| *Mktvariviridae* | *Kuravirus* | 25 | 138 | 31 | 11 | 0.019713262 | 0.053956835 | 25 |
| *Mktvariviridae* | *Nieuwekanaalvirus* | 1 | 1 | 0 | 2 | 0.003584229 | 0.011235955 | 1 |
| *Schitoviridae* | *Gamaleyavirus* | 2 | 1 | 3 | 2.5 | 0.004480287 | 0.014044944 | 2 |
| *Straboviridae* | *Bragavirus* | 2 | 4 | 0 | 4 | 0.007168459 | 0.2 | 2 |
| *Straboviridae* | *Dhakavirus* | 2 | 9 | 29 | 23.5 | 0.042114695 | 0.127121073 | 2 |
| *Straboviridae* | *Gaprivervirus* | 16 | 214 | 84 | 32 | 0.05734767 | 0.165730337 | 16 |
| *Straboviridae* | *Kanagawavirus* | 10 | 164 | 198 | 59 | 0.105734767 | 0.379774306 | 10 |
| *Straboviridae* | *Karamvirus* | 2 | 29 | 50 | 54 | 0.096774194 | 0.387750654 | 2 |
| *Straboviridae* | *Mosigvirus* | 1 | 12 | 14 | 38 | 0.068100358 | 0.213483146 | 1 |
| *Straboviridae* | *Pseudotevenvirus* | 1 | 7 | 5 | 19 | 0.034050179 | 0.044811321 | 1 |
| *Straboviridae* | *Slopekvirus* | 2 | 7 | 65 | 39.5 | 0.07078853 | 0.364166667 | 2 |
| *Undetermined* | *Dhillonvirus* | 1 | 0 | 0 | 0 | 0 |  | 0 |
| *Undetermined* | *Marfavirus* | 3 | 18 | 29 | 12 | 0.021505376 | 0.12 | 3 |
| *Undetermined* | *Undetermined* | 15 | 65 | 92 | 9 | 0.016129032 | 0.076923077 | 13 |
| *Vandenendeviridae* | *Nankokuvirus* | 1 | 0 | 1 | 1 | 0.001792115 | 0.019230769 | 1 |
| *Vandenendeviridae* | *Pakpunavirus* | 1 | 2 | 4 | 8 | 0.014336918 | 0.153846154 | 1 |

**Supplemental Table 6.** Distribution of phage susceptibility and normalised lytic activity across bacterial genera at 25°C.

| **Bacterial genus** | **Isolates tested (n)** | **Phages active (n)** | **P interactions (total)** | **OL interactions (total)** | **Max normalised activity** |
| --- | --- | --- | --- | --- | --- |
| *Acinetobacter* | 8 | 1 | 3 | 0 | 0.375 |
| *Citrobacter* | 10 | 3 | 6 | 0 | 0.2 |
| *Enterobacter* | 66 | 51 | 469 | 338 | 0.522727273 |
| *Escherichia* | 89 | 63 | 420 | 189 | 0.297752809 |
| *Klebsiella* | 50 | 24 | 55 | 128 | 0.44 |
| *Leclercia* | 3 | 2 | 6 | 0 | 1 |
| *Proteus* | 10 | 16 | 22 | 1 | 0.2 |
| *Providencia* | 8 | 1 | 0 | 1 | 0.0625 |
| *Pseudomonas* | 26 | 12 | 27 | 45 | 0.269230769 |
| *Salmonella* | 9 | 4 | 0 | 8 | 0.166666667 |

**Supplemental Table 7.** Geographical distribution, sampling locations and environmental conditions during fly collection in Nigerian hospitals. The table summarises the geographical locations and sampling characteristics of hospital-associated flies collected across six Nigerian states. Information includes the Nigerian state, city, hospital, geographical location expressed using what3words addresses, number of flies collected, collection date, and average ambient temperature (°C) and relative humidity (%) recorded during the sampling period. Each row represents an individual collection event at a participating hospital.

| Nigerian State | City | Hospital | what3words | Number of flies collected | Date of collection | Average temperature (^o^C) | Average humidity (%) |
| --- | --- | --- | --- | --- | --- | --- | --- |
| Federal Capital Territory | Abuja | National Hospital Abuja | ///domesticated. deceived.heaters | 106 | Aug- Sep 2022 | 27.7 | 65.4 |
| Kaduna | Shika-Zaria | Ahmadu Bello University Teaching Hospital | ///clinicians.admitted.keeping | 228 | Aug- Sep 2022 | 28.5 | 67 |
| Kaduna | Kaduna | Barau Dikko Teaching Hospital | ///clouds.talent.duplicate | 83 | Aug- Sep 2022 | 27.5 | 70.8 |
| Enugu | Ituku-Ozalla | University of Nigeria Teaching Hospital | ///catacombs.emporium.jumped | 202 | Aug- Sep 2022 | 28.2 | 72 |
| Kano | Kano | Aminu Kano Teaching Hospital | ///shop.instead.darling | 56 | Aug- Sep 2022 | 28.4 | 63.8 |
| Kano | Kano | Murtala Muhammad Specialist Hospital | ///stubble.mindset.buzzer | 159 | Aug- Sep 2022 | 30.8 | 58.1 |
| Lagos | Lagos | Lagos University Teaching Hospital | ///sliding.tailed.coconut | 34 | Aug- Sep 2022 | 28.2 | 72.2 |
| Sokoto | Sokoto | Usmanu Dandodiyo University Teaching Hospital | ///questions.bibs.processor | 528 | Aug- Sep 2022 | 27.5 | 70 |
| Kano | Kano | Murtala Muhammad Specialist Hospital | ///stubble.mindset.buzzer | 213 | Sep 2023 | 33.2 | 57 |
| Kano | Kano | Aminu Kano Teaching Hospital | ///shop.instead.darling | 210 | Sep 2023 | 30.8 | 56 |

**Supplemental Table 8.** List of microorganisms (hosts) used during phage screening in this study.

| Sample ID | Bacterial specie | Sequence type | Country of isolation |
| --- | --- | --- | --- |
| A58300 | *K. pneumoniae* | 23 | Brazil |
| KL12 | *K. pneumoniae* | 16 | Italy |
| P04 | *K. pneumoniae* | 101 | Brazil |
| BC-BB79-I | *K. pneumoniae* | 101 | Bangladesh |
| BC-BR1283 | *K. pneumoniae* | 14 | Bangladesh |
| P02 | *K. pneumoniae* | 15 | Brazil |
| HSP32 | *K. pneumoniae* | 15 | Brazil |
| IN-BB598-I | *K. pneumoniae* | 15 | India |
| PP-BB1096-I | *K. pneumoniae* | 15 | Pakistan |
| ESS-BB0434-I1 | *K. pneumoniae* | 37 | Ethiopia |
| ZAT-BB2711-I1 | *K. pneumoniae* | 37 | South Africa |
| NK-BB1596-I | *K. pneumoniae* | 11 | Nigeria |
| P41 | *K. pneumoniae* | 11 | Brazil |
| HSP73 | *K. pneumoniae* | 11 | Brazil |
| P26 | *K. pneumoniae* | 11 | Brazil |
| PP-BB314-I | *K. pneumoniae* | 11 | Pakistan |
| P27 | *K. pneumoniae* | 258 | Brazil |
| HSP31 | *K. pneumoniae* | 258 | Brazil |
| Kp13 | *K. pneumoniae* | 442 | Brazil |
| NN-BB1794-I1 | *K. pneumoniae* | 307 | Nigeria |
| BC-MR1641-2 | *K. pneumoniae* | 307 | Bangladesh |
| BC-BR113-4 | *K. pneumoniae* | 17 | Bangladesh |
| BC-BR131-2 | *K. pneumoniae* | 17 | Bangladesh |
| RK-BB145-I | *K. oxytoca* | 244 | Rwanda |
| M50 | *K. variicola* | 167 | Brazil |
| BC-MR418-1 | *K. quasipneumoniae subsp. similipneumoniae* | 736 | Bangladesh |
| PP-BB48-I | *Klebsiella michiganensis* | 180 | Pakistan |
| PPE1019.2 | *L. adecarboxylata* | ND | Pakistan |
| PPE937.2 | *L. adecarboxylata* | ND | Pakistan |
| NN-BB114-I | *E. coli* | 131 | Nigeria |
| BSI10 | *E. coli* | 131 | Brazil |
| ZAT-BB279-I3 | *E. coli* | 131 | South Africa |
| PP-BR940-1 | *E. coli* | 10 | Pakistan |
| E. coli J53 | *E. coli* | 10 | ND |
| NK-MR6742-1 | *E. coli* | 315 | Nigeria |
| BC-BR1278-1 | *E. coli* | 405 | Bangladesh |
| PP-BR1826-1 | *E. coli* | 405 | Pakistan |
| BC-MR366-2 | *E. coli* | 405 | Bangladesh |
| BC-BR228-2 | *E. coli* | 4684 | Bangladesh |
| ESS-BB0187-I1 | *E. coli* | 4363 | Ethiopia |
| NK-MR1658-2 | *E. coli* | 648 | Nigeria |
| BC-MR388-2 | *E. coli* | 648 | Bangladesh |
| BC-BR1462-2 | *E. coli* | 38 | Bangladesh |
| BC-BR1466-2 | *E. coli* | 38 | Bangladesh |
| PP-BR2707-3 | *E. coli* | 410 | Pakistan |
| PP-BR5996-1 | *E. coli* | 410 | Pakistan |
| BC-BR1465-2 | *E. coli* | 101 | Bangladesh |
| NK-BB1436-I | *Salmonella enterica* | 313 | Nigeria |
| NK-BB1787-I1 | *Salmonella enterica* | 11 | Nigeria |
| NK-BB2413-I | *Salmonella enterica* | 584 | Nigeria |
| BK-BR752-3 | *Enterobacter hormoachei* | 113 | Bangladesh |
| BK-BR755-2 | *Enterobacter hormoachei* | 113 | Bangladesh |
| BC-BR222-1 | *Enterobacter hormoachei* | 171 | Bangladesh |
| BC-BR476-2 | *Enterobacter hormoachei* | 171 | Bangladesh |
| RU-BB32-I | *Enterobacter hormoachei* | 171 | Rwanda |
| BC-BR1553-1 | *Enterobacter hormoachei* | 544 | Bangladesh |
| NN-BR118-1 | *Enterobacter hormoachei* | New ST | Nigeria |
| Ec61 | *Enterobacter hormoachei* | 451 | Brazil |
| BC-BR264-1 | *Enterobacter hormoachei* | 418 | Bangladesh |
| BC-BR267-1 | *Enterobacter hormoachei* | 418 | Bangladesh |
| BC-BR406-2 | *Enterobacter cloacae* | 68 | Bangladesh |
| PC-BR56-2 | *Enterobacter cloacae* | 84 | Pakistan |
| PC-BR295-1 | *Enterobacter cloacae* | 84 | Pakistan |
| NK-BB1494-I | *Enterobacter cloacae* | 1 | Nigeria |
| PP-BB4886 | *Enterobacter cloacae* | 1239 | Pakistan |
| BC-BR1097-1 | *Enterobacter cloacae complex* | 78 | Bangladesh |
| BC-BR491-2 | *Enterobacter hormaechei* | 1375 | Bangladesh |
| NN-BR176-1 | *Enterobacter cloacae* | 1372 | Nigeria |
| BC-BR1468-3 | *Enterobacter cloacae complex* | 66 | Bangladesh |
| BC-MR1459-2 | *Enterobacter cloacae complex* | 66 | Bangladesh |
| PP45 | *Enterobacter hormoachei* | 231 | Pakistan |
| PP - BR2096-1 | *Enterobacter cloacae complex* | 93 | Pakistan |
| PP-BR2137-1 | *Enterobacter cloacae complex* | 523 | Pakistan |
| PP-BR663-2 | *Enterobacter cloacae complex* | 523 | Pakistan |
| NN-BB1727a-I | *S. aureus* | 5496 | Nigeria |
| NK-BB1624-I | *S. aureus* | 291 | Nigeria |
| PP-BB4613-I | *S. aureus* | 30 | Pakistan |
| NK-BB7080-I | *S. aureus* | 152 | Nigeria |
| PP-BB8010-I | *S. aureus* | 1413 | Pakistan |
| BC-BB1149-I | *S. aureus* | 22 | Bangladesh |
| PP-BB3788-I | *S. aureus* | 22 | Pakistan |
| NK-BB1171b-I | *S. aureus* | 5 | Nigeria |
| NK-BB1914-I | *S. aureus* | 5 | Nigeria |
| ESS-BB0095-I1 | *S. aureus* | 25 | Ethiopia |
| PP-BB8033-I | *S. aureus* | 8 | Pakistan |
| PP-BB880-I | *S. aureus* | 8 | Pakistan |
| PC-BB486-I2 | *S. aureus* | 8 | Pakistan |
| ZAT-BB193-I1 | *S. aureus* | 1 | South Africa |
| PP-BB4803-I | *S. aureus* | 1 | Pakistan |
| PP-BB4661-I | *S. aureus* | 6 | Pakistan |
| PC-BB354b-I1 | *S. aureus* | 6 | Pakistan |
| NN-BB1730 | *S. aureus* | 152 | Nigeria |
| ESS-BB162 | *S. aureus* | 152 | Ethiopia |
| ZAT-BB1262-I1 | *S. aureus* | 5 | South Africa |
| IN-BB145-I | *P. aeruginosa* | 235 | India |
| NN-BB432-I | *P. aeruginosa* | 262 | Nigeria |
| NK-BB1015-I | *P. aeruginosa* | 244 | Nigeria |
| PA35 | *P. aeruginosa* | 277 | Brazil |
| PA27 | *P. aeruginosa* | 277 | Brazil |
| PA25 | *P. aeruginosa* | 277 | Brazil |
| PC-BB436-I | *P. aeruginosa* | 3311 | Pakistan |
| BK-BB809-I | *P. aeruginosa* | 235 | Bangladesh |
| RK-BB732-I | *P. aeruginosa* | 646 | Rwanda |
| BK-BB749-I | *P. aeruginosa* | 1906 | Bangladesh |
| PP-BB1874-I | *P. aeruginosa* | 654 | Pakistan |
| PP-BB6800-I | *Stenotrophomonas maltophilia* | 138 | Pakistan |
| PP-BB6823-I | *Stenotrophomonas maltophilia* | 138 | Pakistan |
| PC-BB308-I1 | *Stenotrophomonas maltophilia* | 138 | Pakistan |
| B99 | *Burkholderia cepacia* | 1578 | Bangladesh |
| dm93 | *Burkholderia cepacia* | 1578 | Bangladesh |
| PP-BB3124-I | *Burkholderia cenocepacia* | 1621 | Pakistan |
| BC-BB1434-I | *Burkholderia cenocepacia* | 332 | Bangladesh |
| BC-BB1037-I | *Burkholderia cepacia* | 807 | Bangladesh |
| 64421 | *Proteus mirabilis* | 493 | Brazil |
| NK-BB1523-I | *Proteus mirabilis* | New ST | Nigeria |
| PP-BB2157-I | *Proteus mirabilis* | ND | Pakistan |
| ZAT-BB2549-I1 | *Proteus mirabilis* | ND | South Africa |
| ESS-BB0043-I1 | *A. baumannii* | 1 | Ethiopia |
| IN-BB1195-I | *A. baumannii* | 1 | India |
| RK-BB754-I | *A. baumannii* | 1 | Rwanda |
| BC-BB1176-I | *A. baumannii* | 2 | Bangladesh |
| Acb37 | *A. baumannii* | 25 | Brazil |
| PP-BB7602-I | *A. baumannii* | 25 | Pakistan |
| Acb71 | *A. baumannii* | 79 | Brazil |
| Acb120 | *A. baumannii* | 79 | Brazil |
| Acb55 | *A. baumannii* | 79 | Brazil |
| NK-BB6456-I | *A. baumannii* | 575 | Nigeria |
| Acb117 | *A. baumannii* | 730 | Brazil |
| Acb73 | *A. baumannii* | 107 | Brazil |
| ZAT-BB2897-I1 | *A. baumannii* | 164 | South Africa |
| BC-BB971-I | *Acinetobacter nosocomialis* | 1110 | Bangladesh |
| NN-BB1796-I | *Acinetobacter nosocomialis* | 1326 | Nigeria |
| RU-BB36-I | *Acinetobacter nosocomialis* | 768 | Rwanda |
| PP-BB621-I | *Acinetobacter radioresistens* | NA | Pakistan |
| BK-BB239-I | *Citrobacter freundii* | 91 | Bangladesh |
| RU-BB1030-I | *Citrobacter sedlakii* | NA | Rwanda |
| NN-BB186-I | *Serratia marcescens* | 771 | Nigeria |
| BC-BB817-I | *Serratia marcescens* | 932 | Bangladesh |
| ZAT-BB108-I1 | *Serratia marcescens* | New ST | South Africa |
| BK-BB813-I | *Serratia marcescens* | New ST | Bangladesh |

**Supplemental Table 9.** Oxford Nanopore sequencing parameters and basecalling settings used for bacteriophage whole-genome sequencing. The table provides flow cell identifiers, library preparation kits, flow cell types, configured sequencing durations, software versions, basecalling models, barcode trimming settings and minimum read quality thresholds for individual sequencing runs.

| Flow cell ID | MinKNOW software version | Bream version | Configuration version | Dorado version | MinKNOW versions | Flow cell type | Library preparation kits | Configured run duration (h) | Basecalling model | Modified basecalling | Barcode trimming | Min Q score |
| --- | --- | --- | --- | --- | --- | --- | --- | --- | --- | --- | --- | --- |
| APN319 | 24.06.8 | 8.0.12 | 6.0.15 | 7.4.13 | 6.0.11 | FLO-FLG114 | SQK-RPB114-24 | 24 hrs | Super-accurate basecalling v4.3.0, 400 bps | Off | On | 10 |
| ASP460 | 24.06.14 | 8.0.12 | 6.0.15 | 7.4.13 | 6.0.11 | FLO-FLG114 | SQK-RPB114-24 | 24 hrs | Super-accurate basecalling v4.3.0, 400 bps | Off | Off | 10 |
| AWC031 | 24.06.8 | 8.0.12 | 6.0.15 | 7.4.13 | 6.0.11 | FLO-FLG114 | SQK-RPB114-24 | 24 hrs | Super-accurate basecalling v4.3.0, 400 bps | Off | On | 10 |
| AXL125 | 24.11.8 | 8.2.5 | 6.2.12 | 7.6.7 | 6.2.6 | FLO-FLG114 | SQK-RPB114-24 | 24 hrs | Super-accurate basecalling v4.3.0, 400 bps | Off | On | 10 |
| AXL825 | 24.11.8 | 8.2.5 | 6.2.12 | 7.6.7 | 6.2.6 | FLO-FLG114 | SQK-RPB114-24 | 24 hrs | Super-accurate basecalling v4.3.0, 400 bps | Off | On | 10 |
| AXO439 | 25.03.7 | 8.4.4 | 6.4.10 | 7.8.3 | 6.4.8 | FLO-FLG114 | SQK-RPB114-24 | 24 hrs | Super-accurate basecalling 400bps | Off | Off | 10 |
| AXO512 | 24.11.16 | 8.2.6 | 6.2.13 | 7.6.8 | 6.2.10 | FLO-FLG114 | SQK-RPB114-24 | 24 hrs | Super-accurate basecalling v4.3.0, 400 bps | Off | On | 10 |
| AZS998 | 24.11.16 | 8.2.6 | 6.2.13 | 7.6.8 | 6.2.10 | FLO-FLG114 | SQK-RPB114-24 | 24 hrs | Super-accurate basecalling v4.3.0, 400 bps | Off | On | 10 |
| BAH221 | 24.11.16 | 8.2.6 | 6.2.13 | 7.6.8 | 6.2.10 | FLO-FLG114 | SQK-RPB114-24 | 24 hrs | Super-accurate basecalling v4.3.0, 400 bps | Off | On | 10 |
| FAZ51641 | 24.02.16 | 7.9.8 | 5.9.18 | 7.3.11 | 5.9.12 | FLO-MIN114 | SQK-RBK114-96 | 72 hrs | Super-accurate basecalling, 400 bps | Off | Off | 10 |
| FAZ97476 | 24.02.16 | 7.9.8 | 5.9.18 | 7.3.11 | 5.9.12 | FLO-MIN114 | SQK-RBK114-96 | 72 hrs | High-accuracy model, 400 bps | Off | Off | 9 |
| FAW79628 | 22.12.5 | 7.4.8 | 5.4.7 | 7.2.13 | 5.4.3 | FLO-MIN114 | SQK-RBK114-96 | 72 hrs | High-accuracy model, 400 bps | Off | Off | 9 |
| FAY46699 | 23.11.7 | 7.8.2 | 5.8.6 | 7.2.13 | 5.8.6 | FLO-MIN114 | SQK-RBK114-96 | 72 hrs | High-accuracy model, 400 bps | Off | Off | 10 |

**Supplemental Table 10.** Taxonomic identification of bacteriophages represented in the transmission electron microscopy panels.

| **Panel** | **Viral family / taxonomic group** | **Genus / phage identifier** |
| --- | --- | --- |
| A1 | *Straboviridae* | *Bragavirus* |
| A2 | *Straboviridae* | *Dhakavirus* |
| A3 | *Straboviridae* | *Gaprivervirus* |
| A4 | *Straboviridae* | *Kanagawavirus* |
| A5 | *Straboviridae* | *Karamvirus* |
| A6 | *Straboviridae* | *Mosigvirus* |
| A7 | *Straboviridae* | *Slopekvirus* |
| B1 | *Autotranscriptaviridae* | *Berlinvirus* |
| B2 | *Autotranscriptaviridae* | *Kayfunavirus* |
| B3 | *Autotranscriptaviridae* | *Przondovirus* |
| B4 | *Autoscriptoviridae* | *Drulisvirus* |
| B5 | *Autoscriptoviridae* | *Phikmvvirus* |
| B6 | *Drexlerviridae* | *Eclunavirus* |
| B7 | *Drexlerviridae* | Putative novel taxonomic group |
| C1 | *Drexlerviridae* | *Webervirus* |
| C2 | *Demerecviridae* | *Kononvirus* |
| C3 | *Demerecviridae* | *Novosibvirus* |
| C4 | *Demerecviridae* | *Sugarlandvirus* |
| C5 | *Casjensviridae* | *Kokobelvirus* |
| C6 | *Casjensviridae* | *Yonseivirus* |
| C7 | *Mktvariviridae* | *Kuravirus* |
| D1 | *Mktvariviridae* | *Nieuwekanaalvirus* |
| D2 | *Vandenendeviridae* | *Nankokuvirus* |
| D3 | *Vandenendeviridae* | *Pakpunavirus* |
| D4 | *Ackermannviridae* | *Agtrevirus* |
| D5 | *Chaseviridae* | *Carltongylesvirus* |
| D6 | *Schitoviridae* | *Gamaleyavirus* |
| D7 | *Lindbergviridae* | *Wifcevirus* |
| E1 | Other classified | *Dhillonvirus* |
| E2 | Other classified | *Marfavirus* |
| E3 | Putative novel taxonomic group | AVIP132 |
| E4 | Putative novel taxonomic group | AVIP178 |
| E5 | Putative novel taxonomic group | AVIP224 |
| E6 | Putative novel taxonomic group | AVIP231 |
| E7 | Putative novel taxonomic group | AVIP81 |
